# Homology-aware benchmarking of protein language models for plant lectin classification reveals a receptor-kinase clade-absence effect

**DOI:** 10.64898/2026.12.05.771571

**Authors:** Dilwar Hossain Noor, Mohammad Taufiq Alam

**Author notes:** Corresponding author: Dilwar Hossain Noor.

## Abstract

Protein language models (PLMs) are widely used to annotate protein families, but it is unclear whether they outperform sequence-homology tools on plant lectins when training and test proteins are separated by cluster. We built a benchmark of 411 plant lectins and 611 non-lectin decoys, cluster-disjoint at 30% sequence identity and 80% bidirectional coverage, and compared eight PLMs with homology, structure and composition baselines (paired cluster bootstrap, ±0.02 Macro-F1 margin). On full-length sequences (749 held-out predictions, 348 proteins, 35 clusters), ESM-2 650M (Macro-F1 0.893) was equivalent to MMseqs2 1-NN (0.893) and train-only HMMER3 (0.894); iterative MMseqs2 had the highest train-only score (0.980), but its difference was statistically inconclusive. The near-equivalence reflected shared errors: all 46 unique proteins misclassified at least once by HMMER3 are L-type lectin receptor kinases from one cluster, which single-pass methods assigned to the GNA-like family because their kinase region resembles G-type receptor kinases in training. Classifying the lectin region alone raised ESM-2 650M accuracy on this cluster from 0.35 to 1.00. On 197 externally sourced L-type receptor-kinase clusters, removing L-type receptor kinases from training while keeping G-type ones lowered full-length accuracy to 0.20, 0.17 and 0.17 (ESM-2 650M, MMseqs2 1-NN, HMMER3). Lectin-region evaluation of the same clusters gave approximately 0.99 or higher, deleting the kinase region (no lectin label needed) gave 0.86 to 0.97, and adding one L-type receptor-kinase cluster to training raised ESM-2 650M accuracy to 0.75. Homology tools remain strong baselines for plant lectin annotation; the principal comparisons showed no PLM advantage.

## 1. Introduction

Plant lectins are carbohydrate-binding proteins with several unrelated folds: legume L-type lectins, monocot GNA-like lectins, jacalin-related lectins, hevein-type domains and ricin-B-like lectins [1–4]. They act in defence and signalling [5,6], and lectin domains also occur inside multidomain lectin receptor kinases (LecRKs) that sense extracellular ligands at the plasma membrane [7–12]; the L-type LecRK DORN1 is a receptor for extracellular ATP [13]. Annotation is therefore complicated by multidomain proteins and by lectin-related proteins that do not bind carbohydrate, such as arcelins and α-amylase inhibitors. Curated resources (UniLectin3D, LectomeXplore) and profile hidden Markov models (Pfam, HMMER) are the standard tools [14–18]. Machine learning has so far been applied to lectin-glycan binding rather than to family assignment [19,20].

Protein language models give alignment-free embeddings [21–25] that transfer to function and fold classification beyond sequence identity [26–31] and now power remote-homology search [32–35]. Such comparisons depend on how training and test sets are separated. Leakage between them is a recognised source of inflated results in machine-learning-based science [36,37], language-model likelihoods carry a species bias that follows the uneven species representation in sequence databases [38], the accuracy of alignment-based annotation transfer varies between protein families [39], and models can exploit spurious cues instead of the intended signal [40]. For plant lectins there are further risks: cluster leakage, comparison of abstaining and non-abstaining methods without matched coverage, circular use of pretrained family HMMs, and sample sizes too small to separate methods [41].

We ask a narrow question: under cluster-disjoint evaluation at 30% identity, when do PLM embeddings help for plant lectin classification, and when do homology methods suffice? We show that one multidomain architecture, the lectin receptor kinase, decides the answer for full-length sequences, and we test why with an ablation across hundreds of externally sourced clusters.

## 2. Materials and methods

### 2.1. Data

Plant lectin records came from UniLectin3D (origin “Plant lectins”) and reviewed UniProtKB Viridiplantae entries [14,42]. Sequences of 40 to 3000 residues with the 20 standard amino acids were deduplicated, giving 411 full-length sequences and 569 isolated lectin domains (Supplementary Data 1). The adequacy floor (at least 20 sequences and at least 5 clusters at 30% identity) was applied to greedy MMseqs2 clusters (Supplementary Table S1), and four families met it: legume L-type, GNA-like, jacalin-related and hevein/chitin-binding. Counted with the single-linkage clusters used for the splits (below), legume L-type has four clusters and falls under the floor, whereas the other three families still meet it (Supplementary Table S15). Legume L-type is retained and its family-level results are interpreted with this in mind. Smaller families serve as open-set targets. A set of 611 length- and taxon-matched Viridiplantae non-lectins, including arcelins, α-amylase inhibitors and lectin receptor kinase regions, serves as decoys. The evidence tier of each record (136 experimental, 275 curated) is stored with the record (Supplementary Data 1), and domain coordinates come from UniProt features or InterPro [43].

### 2.2. Data splits

Full-length splits are cluster-disjoint at a 30% sequence-identity threshold with 80% bidirectional alignment coverage: sequences are grouped by single-linkage connected components over all-against-all MMseqs2 hits [44] (identity at least 30%, coverage at least 0.8 on both sequences), and whole clusters are assigned to training, validation and test, stratified by family, with ten random seeds. Because coverage is required on both sequences, a shared domain inside otherwise different multidomain proteins can be more than 30% identical across the split without joining their clusters. Greedy clusterers [45,46] were not used because they can leave close homologues on both sides of a split. Sensitivity analyses use 40% and 50% identity. A recomputing test confirms that none of the 70 split files has a cross-split hit above the threshold at that coverage. At the domain level the same rule yields only 14 clusters for 489 domains, because domains within a family are broadly similar. We therefore use two domain designs: domainJ (jacalin domains clustered at 50%, other families at 30%; 27 clusters among eligible domains, 26 of which contribute test sequences to the pooled evaluation) and domainP (protein-group splits; 37 clusters, 35 with test sequences). For every test domain the identity to the nearest training domain is recorded (Supplementary Tables S2 and S3).

### 2.3. Methods compared

The methods were composition features (amino-acid and dipeptide frequencies) with logistic regression, MMseqs2 1-NN, iterative MMseqs2 (three iterations) and profile HMMs built with MAFFT [47] and HMMER3 [18] from training sequences only (E-value threshold chosen on validation data, grid 10 to 1e-10). We also ran jackhmmer [48] and Foldseek 3Di nearest neighbour [49] on AlphaFold models [50,51]. A pretrained Pfam profile set [17] is reported separately as a reference ceiling because Pfam was built on sequences that include the test set. The PLMs (ESM-2 with 8M, 35M, 150M, 650M and 3B parameters, ProtBert, ProtT5-XL and Ankh-base) were used as frozen mean-pooled embeddings with a standardised multinomial logistic-regression probe whose regularisation strength C was chosen on validation data (scikit-learn [52]) [22–24]. Sequences longer than 1022 residues (1000 for ProtT5 and Ankh) were embedded by sliding windows. ESM-2 35M was also fine-tuned with LoRA [53,54]. The frozen-embedding protocol follows common PLM benchmarks [55–57].

### 2.4. Statistics and reporting rule

Predictions from the ten seeds were pooled (Supplementary Data 2). The seeds are repeated cluster-disjoint holdouts, so a protein can be held out in more than one split; the full-length analysis has 749 held-out predictions for 348 unique proteins in 35 clusters. For each pair of methods we resampled 30%-identity clusters 2000 times [58,59] and report the Macro-F1 difference (ESM-2 650M minus the comparator unless stated) with a 95% percentile interval; a family absent from a resample scores zero. Each interval is read in two separate ways. Against zero, a comparison is called superior or inferior if the interval excludes zero and inconclusive otherwise. Against the margin, it is called equivalent if the whole interval lies within ±0.02, non-inferior if only its lower bound is above -0.02 [60], and otherwise not established. Both readings can apply to one interval; no interval in this study both excluded zero and lay inside the margin. Intervals and these readings are unadjusted for multiple comparisons. Holm correction [61] was applied within each comparison family, and adjusted p values are given where they change the reading. Proportions carry Wilson intervals [62], which describe the data and are not population intervals when the observations come from one cluster.

Abstentions are counted as errors and, separately, excluded (selective Macro-F1); ESM-2 is also thresholded to the coverage of each abstaining method. As a sensitivity analysis the full-length comparison was repeated with each unique protein, and then each cluster, given equal weight (Supplementary Table S16). Reporting follows the DOME recommendations [41] (checklist in Supplementary material).

### 2.5. Calibration, open-set behaviour, external atlas, residue attribution and legume screen

Calibration is summarised by expected calibration error and the Brier score [63]. Open-set rejection combines a temperature-free maximum-probability rule and a class-conditional Mahalanobis distance [64], with thresholds set on held-out data to retain 90% of in-distribution sequences. A reference atlas of 720 plant lectin sequences, assembled by the authors before this study and included in the data archive [65], is scored per group and per identity bin to the benchmark data, because part of it is a near-duplicate of benchmark sequences. Residue attribution uses 15-residue occlusion saliency of the family probability, mapped onto sugar-bound PDB chains [66] by local alignment, with contacts defined at 5.0 Å and with random and hydropathy controls. Legume candidates are checked with InterPro and with a Foldseek search against the PDB with all benchmark PDB entries removed, using fixed support criteria.

### 2.6. Receptor-kinase analyses

#### Architecture

Kinase domains were annotated with the Pfam kinase profiles PF00069 and PF07714 (gathering cutoffs) for the 411 benchmark sequences, the decoys, the atlas and the legume panel. Transmembrane helices, signal peptides and topology of the kinase-containing benchmark sequences come from UniProt feature annotation (106 of the 109 records are reviewed Swiss-Prot entries, 3 are unreviewed); no prediction tool was run. The architecture table is Supplementary Data 3.

#### Localisation and intervention

For each receptor kinase the best cross-family train-only MMseqs2 alignment and the best HMMER3 domain hit were mapped onto the lectin and kinase regions. Train-only models were left unchanged and only the test input was altered: lectin region only, kinase region deleted, lectin region deleted, equal-length random regions deleted, or residues of one region shuffled with length and composition kept. Deleting the kinase region needs only the kinase annotation and does not name the lectin family, whereas cropping to the lectin region uses the boundary of a family-specific lectin domain (PF00139 or PF01453); the two interventions are reported separately. The shuffle controls were added after the other interventions and are labelled exploratory.

#### Two-stage rule

A kinase flag followed by classification of the lectin region only for kinase-containing sequences.

#### Externally sourced clusters

Unreviewed Viridiplantae sequences with a legume-lectin (PF00139) or GNA-lectin (PF01453) domain followed by a kinase domain were clustered at 30% identity and 0.8 coverage; one representative per cluster, with those at least 90% identical to a benchmark sequence removed, gave 213 L-type and 177 G-type representatives whose lectin domain precedes the kinase domain (the lectin-region crops). The full-length sequence was scored only for the 197 L-type and 139 G-type representatives of at most 1022 residues, because longer sequences were not embedded and were skipped for all three arms. The units are independent of each other at 30% identity, but they were not clustered jointly with the benchmark, so we call them externally sourced clusters and some may be more than 30% identical to benchmark sequences (only those at least 90% identical were removed; accuracy by identity bin is in Supplementary Table S8); their labels are Pfam-defined and the evidence tier is predicted.

#### Kinase deletion on the external panel

Cropping to the lectin region uses a family-specific lectin-domain boundary, so the clade ablation was also scored with the kinase region (first to last kinase-domain hit) deleted from each of the 390 representatives, which needs only the kinase annotation.

#### Clade ablation and dosage

Training sets were the benchmark with receptor-kinase sequences removed by type: none, G-type only, L-type only, or both. Each set was used to train the ESM-2 650M probe, to build the MMseqs2 1-NN reference and to build train-only HMMER3 profiles, and the test units were scored from the full-length sequence and from the lectin-region crop. The per-cluster calls are in Supplementary Data 4. For the dosage curve, k L-type receptor-kinase cluster representatives (k = 0, 1, 2, 3, 5, 10, 20, 50, 100) were added to the G-type-only training set in 30 random draws, and the probe and 1-NN were scored on the remaining L-type representatives.

### 2.7. Software and computing

Analyses ran in version-pinned container images (Supplementary material, Section S5 and Table S14) on one NVIDIA RTX 3060 GPU (12 GB): firesimulations/md-analysis:2.11.0-r1 for Python analysis, statistics and figures [67]; firesimulations/phylo:1.0-hmmer-r1 for MMseqs2 15-6f452 and HMMER 3.4 [68]; firesimulations/esm:2-cuda12.8-r1 for protein language model embeddings [69]; firesimulations/foldseek:10-avx2-r1 for Foldseek release 10 [70]; and firesimulations/interaction-profiler:3.0.1-r1 for molecular renderings [71]. Ankh embeddings were computed in single precision because half precision overflowed. The release package contains the classifier command-line tool, frozen models and a model card.

AI assistant (Claude Code) was used under the authors’ direction to write, test and revise the analysis scripts, to automate running analyses, to generate tables and figures, and to check numerical consistency between tables and text. The authors designed the study, specified the analyses and decision rules, and reviewed the outputs, figures and text. The authors take full responsibility for the accuracy, integrity and reproducibility of the work. No AI tool is listed as an author.

## 3. Results

### 3.1. Full-length sequences, cluster-disjoint at 30% identity

ESM-2 650M reached Macro-F1 0.893 across 749 held-out predictions for 348 unique proteins in 35 clusters (Table 1, Fig. 1). It was equivalent within ±0.02 to MMseqs2 1-NN (difference -0.0002, 95% CI -0.009 to 0.007; coverage of 1-NN 0.997) and to train-only HMMER3 (difference -0.0013, CI -0.010 to 0.004). Iterative MMseqs2 had the highest score among the train-only methods (0.980); the difference from ESM-2 650M (-0.087, CI - 0.188 to 0.002) is inconclusive at this power, so a difference can be neither established nor excluded. ESM-2 650M was superior to composition features (difference 0.112, CI 0.016 to 0.247, Holm p 0.011). The 650M model was not inferior to 35M (difference 0.014, CI - 0.005 to 0.253), but the interval is not within ±0.02, so equivalence is not shown.

**Fig. 1.**
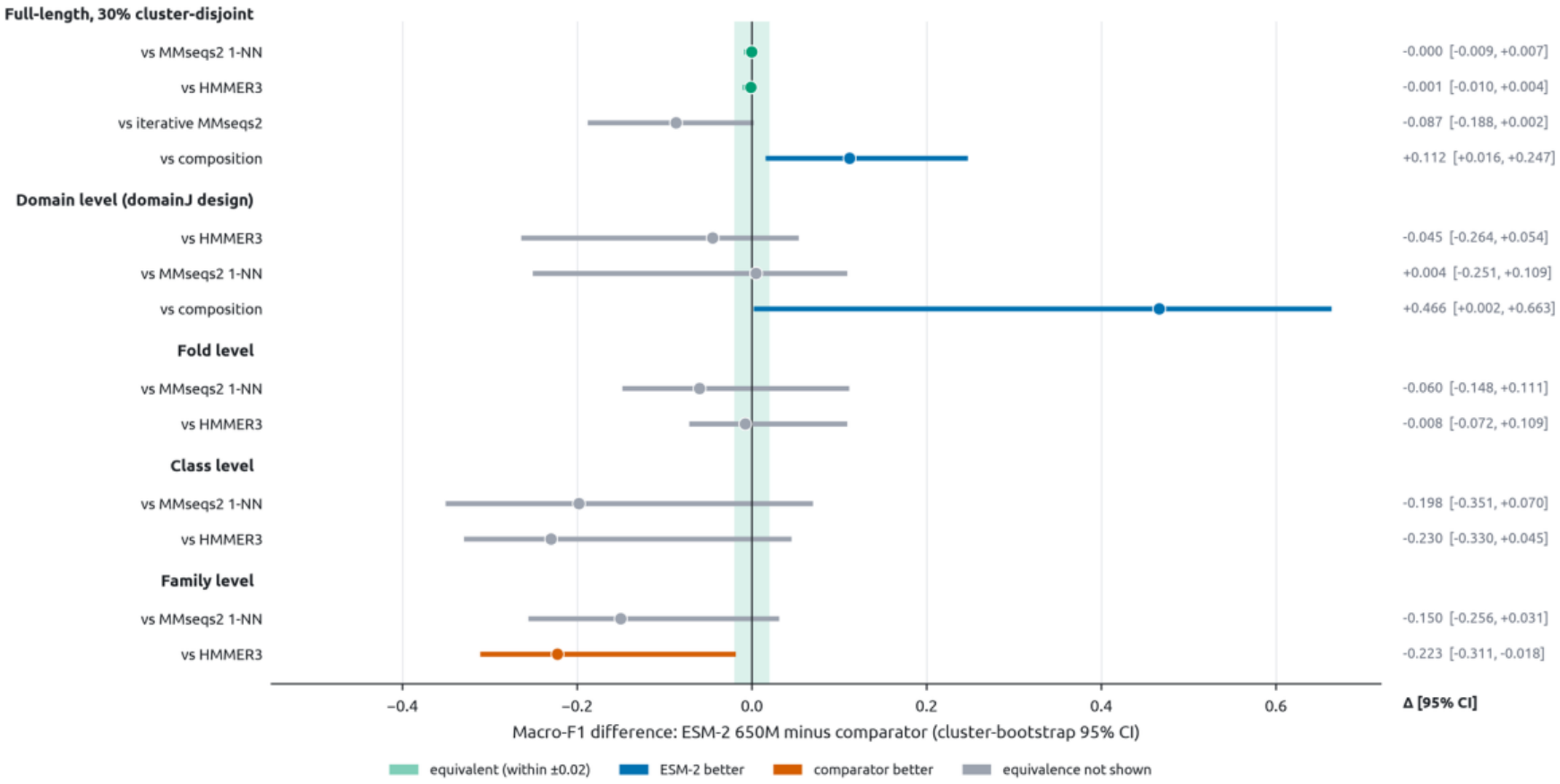
Paired Macro-F1 differences between ESM-2 650M and each comparator. ESM-2 650M minus each comparator, with cluster-bootstrap 95% intervals, grouped by evaluation level. Colour shows the verdict: green, equivalent (whole interval within the shaded ±0.02 margin); blue, ESM-2 better; orange, comparator better; grey, equivalence not shown at this power. The right column gives the difference and its interval. Intervals are unadjusted for multiple comparisons.

**Table 1.** Full-length sequences under 30%-identity cluster-disjoint evaluation: primary comparison methods. Coverage is the fraction of test sequences that received a call; Macro-F1 counts abstentions as errors; covered-only excludes them.

| **Arm** | **Coverage** | **Macro-F1 (abstain = error)** | **Macro-F1 (covered only)** |
|---|---|---|---|
| AAC+DPC | 1.00 | 0.781 | 0.781 |
| Foldseek 3Di | 0.98 | 0.904 | 0.909 |
| HMMER3 | 1.00 | 0.894 | 0.894 |
| MMseqs2 1-NN | 1.00 | 0.893 | 0.894 |
| iterative MMseqs2 | 1.00 | 0.980 | 0.981 |
| Pfam reference ceiling | 1.00 | 0.998 | 1.000 |
| ESM-2 35M | 1.00 | 0.879 | 0.879 |
| ESM-2 650M | 1.00 | 0.893 | 0.893 |
| Jackhmmer (train-only) | 1.00 | 0.894 | 0.894 |

A random split gave a higher score than the 30% split (difference 0.121, CI 0.077 to 0.173), which shows the cost of removing close homologues. Giving each unique protein or each cluster equal weight raised all scores (ESM-2 650M 0.935 and 0.964) because the 46 receptor kinases make up a larger share of the repeated predictions in the reported score, but it did not change which comparisons were equivalent, superior or inconclusive, apart from the 650M against 35M comparison, which became superior with cluster weighting (Supplementary Table S16).

Scoring only the three families that meet the adequacy floor under both cluster definitions (legume L-type left out of the scoring and the models not retrained; 31 clusters) gave ESM-2 650M 0.996 against 1.000 for HMMER3 and ProtT5-XL and 0.999 for MMseqs2 1-NN and iterative MMseqs2, all equivalent within ±0.02 (Supplementary Table S18), so the higher score of iterative MMseqs2 in the four-family analysis comes from the receptor-kinase cluster. At matched coverage ESM-2 650M gains in covered-only Macro-F1 as it abstains, as expected for any scorer with calibrated confidence.

### 3.2. Isolated domains

With strict 30% domain splits most families form a single cluster (the largest cluster holds 60% to 99% of a family’s domains), so a family is often entirely in training or entirely in testing. The domainJ design has 27 clusters (26 contribute test sequences to the pooled evaluation in Table 2) and 0.89 of its 951 test domain instances (pooled over seeds) are below 30% identity to any training domain. On domainJ, ESM-2 650M scored 0.904 (CI 0.634 to 1.000), HMMER3 0.949 (coverage 0.82; covered-only 1.000), MMseqs2 1-NN 0.900 (coverage 0.75) and composition features 0.438. ESM-2 650M versus HMMER3: difference -0.045, CI -0.264 to 0.054, inconclusive at this power. Two properties of the strict design explain why it is unsuitable: jacalin domains collapse into one cluster, leaving a single training sequence in 7 of 10 seeds, and a restrictive HMMER3 E-value threshold forces abstentions (the grid used here extends from 10 to 1e-10). On domainP all arms score close to 1.0 and the benchmark is saturated, as expected because 0.64 of its 1317 test domain instances have at least 30% identity to a training domain (Fig. 2; Supplementary Fig. S1).

**Fig. 2.**
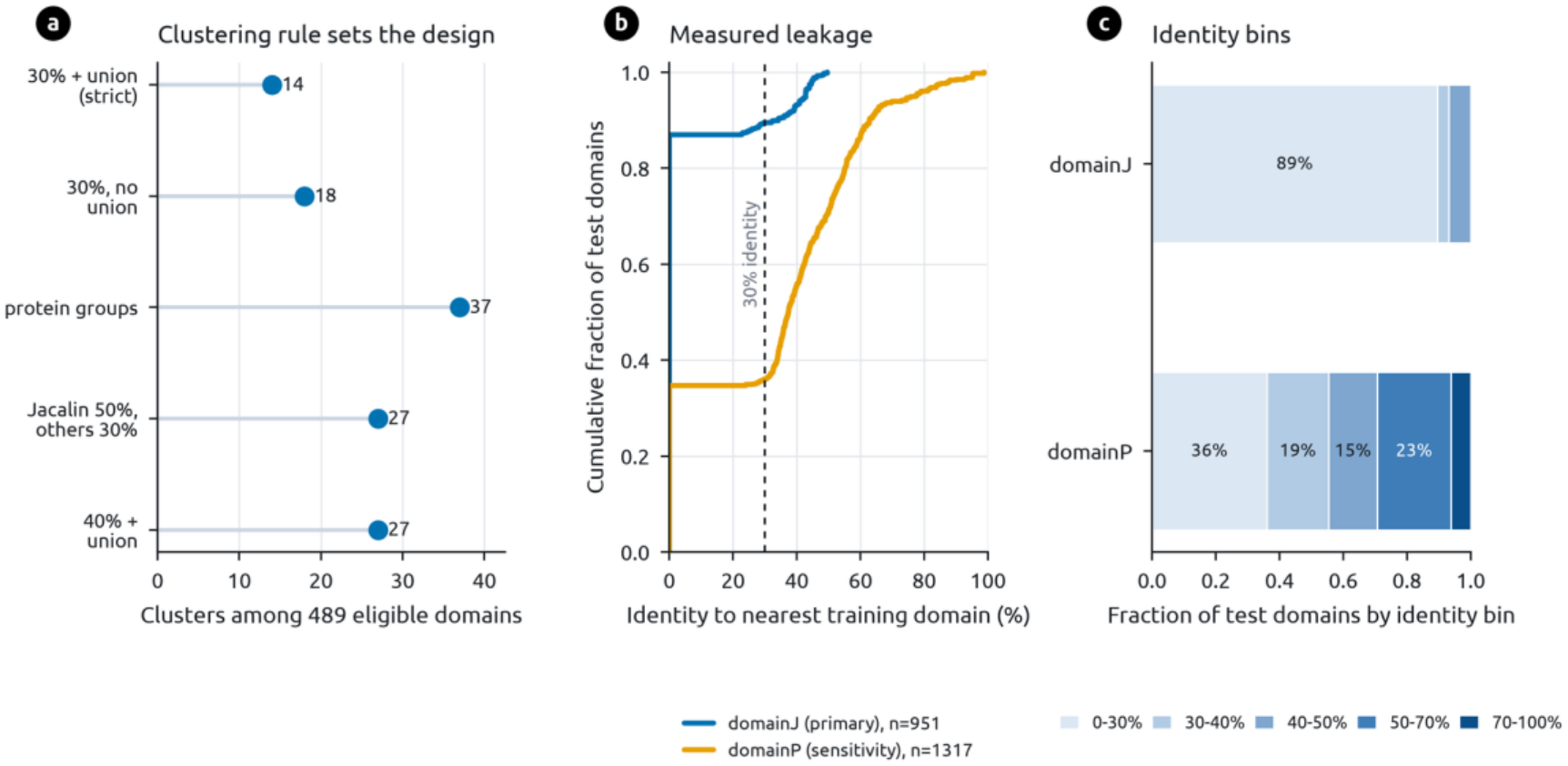
Split designs for isolated lectin domains. (a) Clusters available among eligible domains under each grouping rule. (b) Cumulative distribution of the identity of each test domain to its nearest training domain for the two designs used (domainJ and domainP); the dashed line marks 30% identity. (c) The same distributions in identity bins. Fractions in (b) and (c) are shares of test domain instances pooled over the ten seeds (951 for domainJ, 1317 for domainP).

**Table 2.**
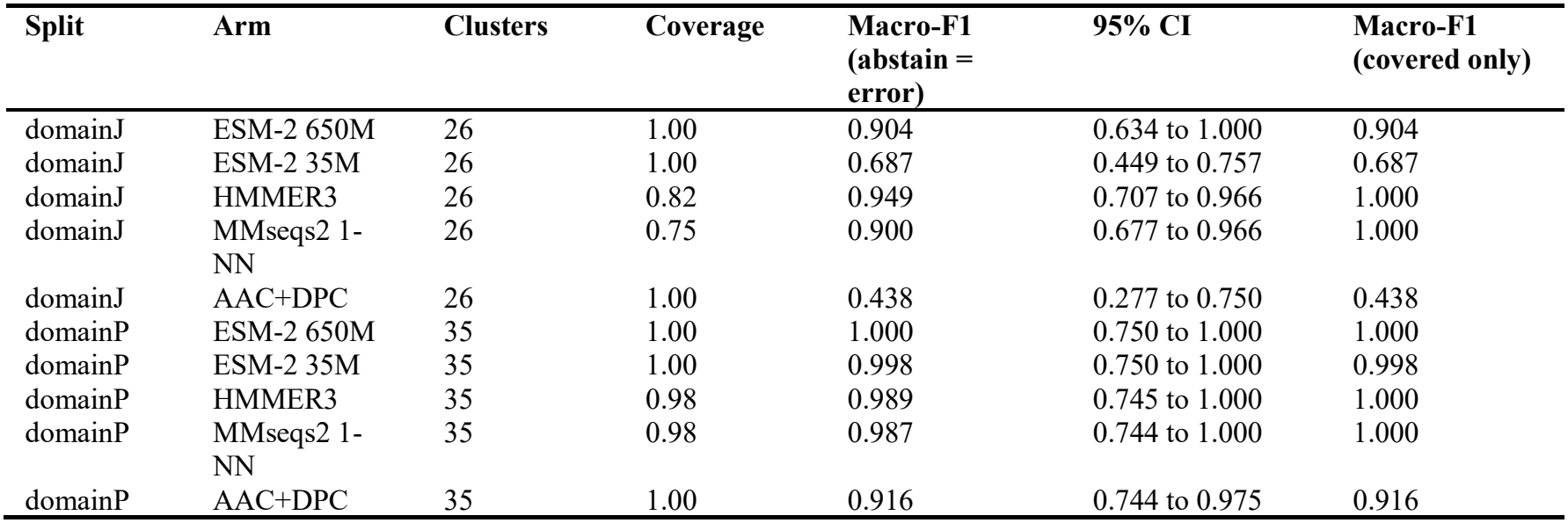
Isolated domains: domainJ and domainP designs. Clusters are those that contribute test sequences. CI, 95% cluster-bootstrap interval.

### 3.3. Label hierarchy

Table 3 lists the primary comparison methods at fold, class and family level. At fold level (6 classes, 48 clusters) no arm is clearly ahead: ESM-2 650M 0.706, MMseqs2 1-NN 0.766, HMMER3 0.714 (paired differences for ESM-2 650M: -0.060, CI -0.148 to 0.111, and -0.008, CI -0.072 to 0.109). At class level (6 classes, 50 clusters) ESM-2 650M scored 0.634 against 0.833 for MMseqs2 1-NN and 0.865 for HMMER3 (differences -0.198, CI - 0.351 to 0.070, and -0.230, CI -0.330 to 0.045, both inconclusive at this power). At family level (6 classes, 50 clusters) ESM-2 650M scored 0.687 against 0.837 for MMseqs2 1-NN and 0.910 for HMMER3 (differences -0.150, CI -0.256 to 0.031, inconclusive, and -0.223, CI -0.311 to -0.018, inferior by interval but not after Holm correction, p 0.22). ESM-2 650M was superior to composition features by interval at all three levels but not after Holm correction (p 0.08, 0.09 and 0.41).

**Table 3.** Label hierarchy: primary comparison methods at fold, class and family level. CI, 95% cluster-bootstrap interval.

| **Level** | **Classes** | **Arm** | **Coverage** | **Macro-F1** | **95% CI** |
|---|---|---|---|---|---|
| Lectin fold | 6 | ESM-2 650M | 1.00 | 0.706 | 0.563 to 0.879 |
| Lectin fold | 6 | ESM-2 35M | 1.00 | 0.764 | 0.594 to 0.934 |
| Lectin fold | 6 | MMseqs2 1-NN | 0.92 | 0.766 | 0.554 to 0.904 |
| Lectin fold | 6 | HMMER3 | 1.00 | 0.714 | 0.555 to 0.847 |
| Lectin fold | 6 | AAC+DPC | 1.00 | 0.537 | 0.419 to 0.734 |
| Lectin class | 6 | ESM-2 650M | 1.00 | 0.634 | 0.475 to 0.921 |
| Lectin class | 6 | ESM-2 35M | 1.00 | 0.664 | 0.498 to 0.916 |
| Lectin class | 6 | MMseqs2 1-NN | 0.97 | 0.833 | 0.582 to 0.949 |
| Lectin class | 6 | HMMER3 | 1.00 | 0.865 | 0.649 to 0.993 |
| Lectin class | 6 | AAC+DPC | 1.00 | 0.501 | 0.396 to 0.702 |
| Lectin family | 6 | ESM-2 650M | 1.00 | 0.687 | 0.529 to 0.898 |
| Lectin family | 6 | ESM-2 35M | 1.00 | 0.703 | 0.532 to 0.930 |
| Lectin family | 6 | MMseqs2 1-NN | 0.99 | 0.837 | 0.567 to 0.985 |
| Lectin family | 6 | HMMER3 | 1.00 | 0.910 | 0.685 to 1.000 |
| Lectin family | 6 | AAC+DPC | 1.00 | 0.534 | 0.413 to 0.784 |

The comparison is asymmetric because HMMER3 maps a missing hit to the residual class while the probe cannot. We repeated it with an equivalent rule for every arm (probe: residual class below a validation-chosen probability threshold; 1-NN: residual class when there is no hit). Under the equal rule the homology arms stay numerically ahead of the probe at class and family level (class: ESM-2 0.629, MMseqs2 1-NN 0.867, HMMER3 0.865; family: 0.679, 0.852, 0.910) with wide intervals, and at fold level no arm is clearly ahead (0.699, 0.750, 0.714). The data therefore do not show an embedding advantage in the broader label space (Fig. 3; Supplementary Table S4).

**Fig. 3.**
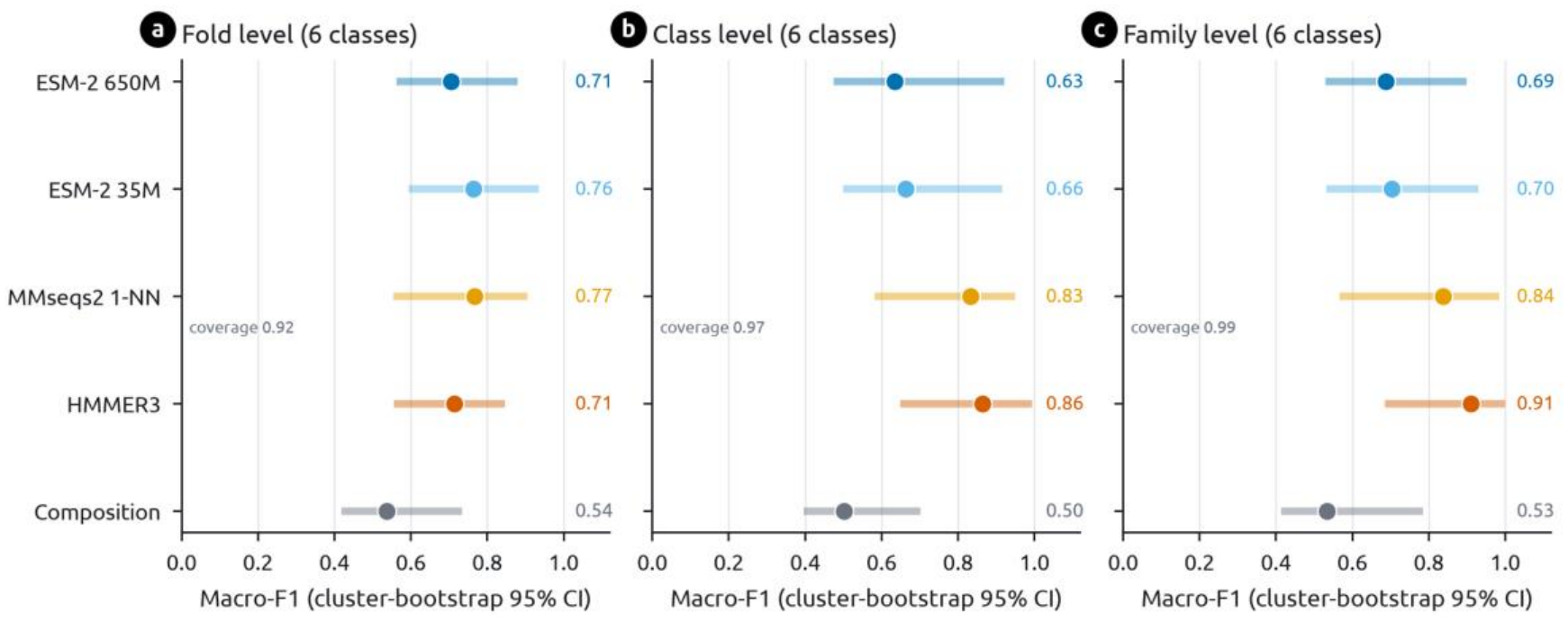
Macro-F1 of the primary comparison methods at fold, class and family level. Points show Macro-F1 with cluster-bootstrap 95% intervals. Coverage below 1 is noted for arms that abstain.

### 3.4. PLM panel and fine-tuning

On full-length sequences in the 30%-identity cluster-disjoint evaluation, Macro-F1 was 0.792 for ESM-2 8M, 0.879 for 35M, 0.881 for 150M, 0.893 for 650M and 0.891 for 3B (ESM-2 650M minus 3B +0.002, CI 0.000 to 0.005, equivalent within ±0.02). ProtBert scored 0.843, ProtT5-XL 0.894 (difference from ESM-2 650M -0.001, CI -0.010 to 0.004, equivalent; its interval equals that of train-only HMMER3 because the two make identical errors on the receptor-kinase cluster) and Ankh-base 0.801 (ESM-2 650M minus Ankh +0.092, CI 0.027 to 0.231, 650M superior by interval, raw p 0.001, not corrected for multiplicity) (Fig. 4, Supplementary Table S5). On domainJ, ESM-2 3B scored 0.958 and Ankh-base 0.499 against 0.904 for ESM-2 650M. The 3B model is numerically above both ESM-2 650M and HMMER3 (0.949) on domainJ, but its difference from 650M (ESM-2 650M minus 3B -0.054, CI -0.265 to 0.024) is inconclusive at this power. Performance rose from 8M to 35M parameters, with smaller gains at larger sizes. A model about five times larger than the 650M probe does not change the verdict.

**Fig. 4.**
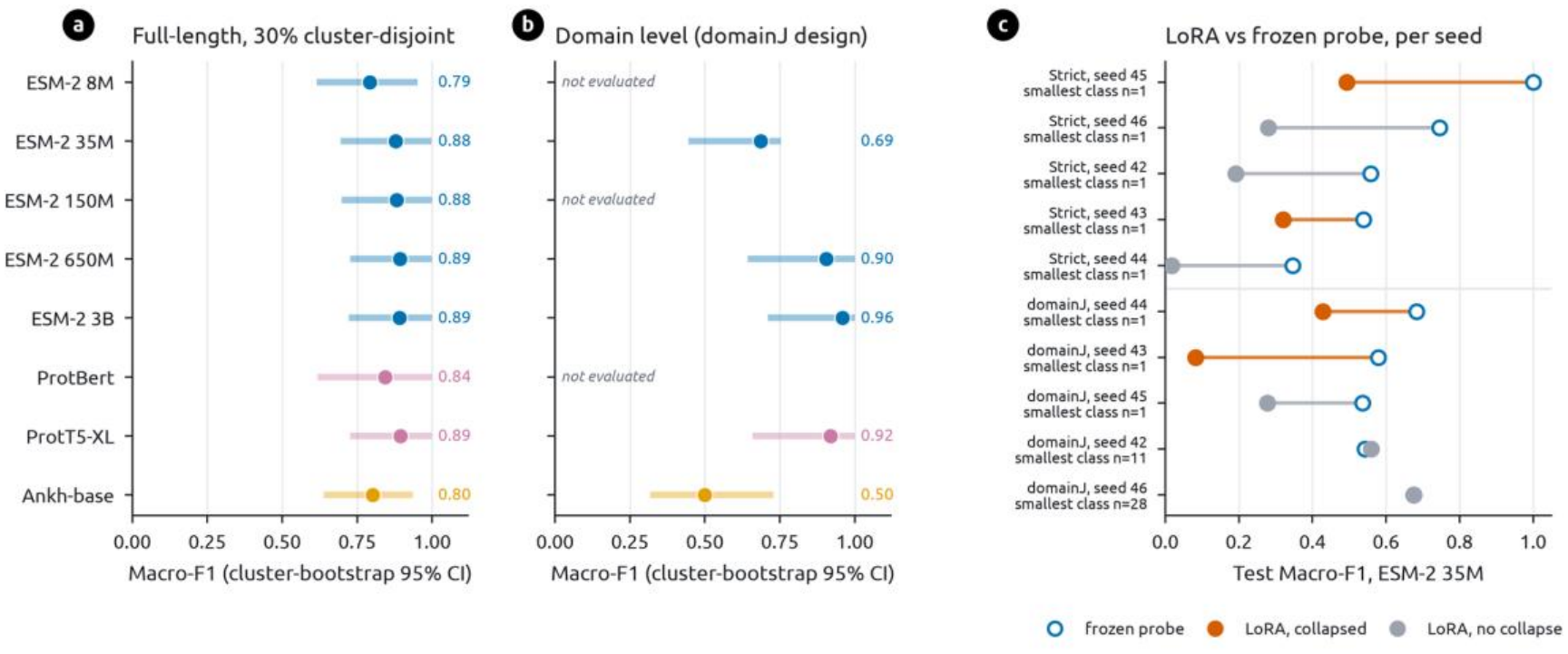
Language-model panel and LoRA fine-tuning. (a, b) Frozen-probe Macro-F1 of each language model at full length (a) and on the domainJ design (b), with cluster-bootstrap 95% intervals. ESM-2 8M, 150M and ProtBert were not evaluated on domainJ. (c) Frozen probe (open circle) and LoRA (filled circle) for each seed and design; orange marks a collapsed LoRA run, and the smallest training class size is given for each run.

LoRA fine-tuning of ESM-2 35M did not improve on the frozen probe. On the strict domain splits every one of five seeds had a class with a single training example (LoRA 0.260, frozen 0.638). On domainJ LoRA scored 0.405 against 0.603 for the frozen probe (per-seed means), and LoRA performance rose with the size of the smallest training class (Spearman rho 0.894, p 0.041, n = 5 seeds, exploratory). With all classes well represented LoRA matched the frozen probe (Supplementary Table S10).

### 3.5. Calibration, decoys and open-set behaviour

ESM-2 650M calibration on the full-length below-30% splits gave an expected calibration error of 0.077 and a Brier score of 0.156. Of 183 held-out decoys, 180 were rejected (rate 0.984, AUROC 0.999). Maximum-probability rejection separated held-out families (AUROC 0.99, 0.90, 0.94 and 0.99) but weakened under kingdom shift against animal and microbial array lectins (AUROC 0.68).

### 3.6. External check on the reference atlas, by identity

Of 720 atlas sequences, 280 are at least 90% identical to a benchmark sequence, 220 are 30% to 90% identical and 220 are below 30%, so the atlas is external only for the last group. The family-level analysis scores the 653 sequences that belong to an atlas group with a family label (267, 215 and 171 by identity bin); the remaining 67 belong to the group “other plant lectin” (13, 5 and 49) and are not scored at family level (Fig. 5, Supplementary Table S6). Below 30% identity, 33 of 171 sequences were assigned correctly, none to a wrong label, 11 to the residual class and 127 were abstained on (coverage 0.2573, accuracy among covered 0.75). At 30% to 90% identity, 213 of 215 were correct (coverage 0.9907), and at 90% or above all 267 were correct.

**Fig. 5.**
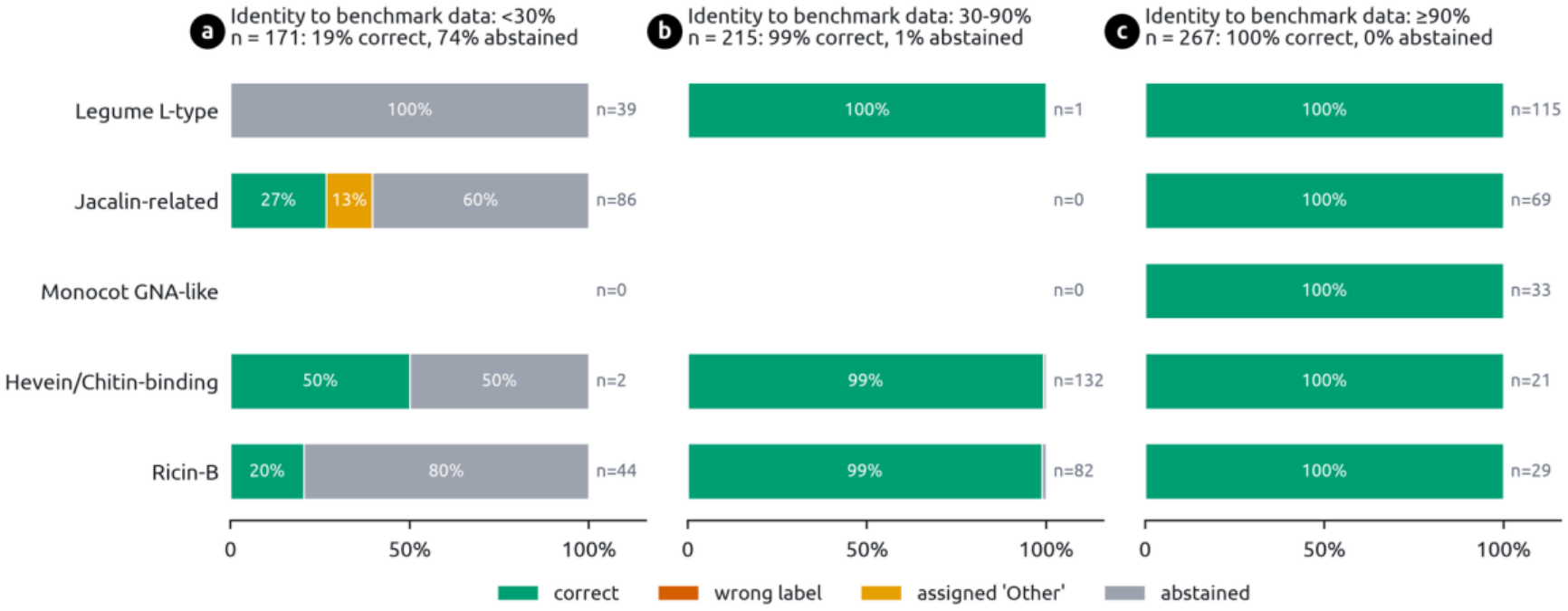
Outcome on the reference atlas, by identity to the benchmark data. Family-level outcome for each lectin group, by identity to the benchmark data. The number of scored sequences is printed beside each bar, and each panel title gives the share of all scored sequences that were correct or abstained.

### 3.7. Where the errors come from: receptor-kinase architecture

#### Observation

All 46 sequences that train-only HMMER3 misclassifies fall in one 30%-identity cluster of long L-type lectin receptor kinases (523 to 766 residues; Arabidopsis 43, rice 3; curated labels; no PDB structure). ESM-2 650M, ProtT5-XL, HMMER3 and MMseqs2 1-NN make nearly the same errors (Jaccard index 0.97 to 1.00 with HMMER3), which is why their paired intervals are narrow. Excluding the cluster, every one of them scores at least 0.997 (Table 4). Iterative MMseqs2 reduces the error (accuracy 0.90). The error sets coincide: 76 prediction instances (38 proteins) are wrong for ESM-2 650M, ProtT5-XL, HMMER3 and MMseqs2 1-NN together, and all 76 come from this cluster; another 14 instances (7 proteins, again all from the cluster) are also wrong for iterative MMseqs2 (Fig. 6).

**Fig. 6.**
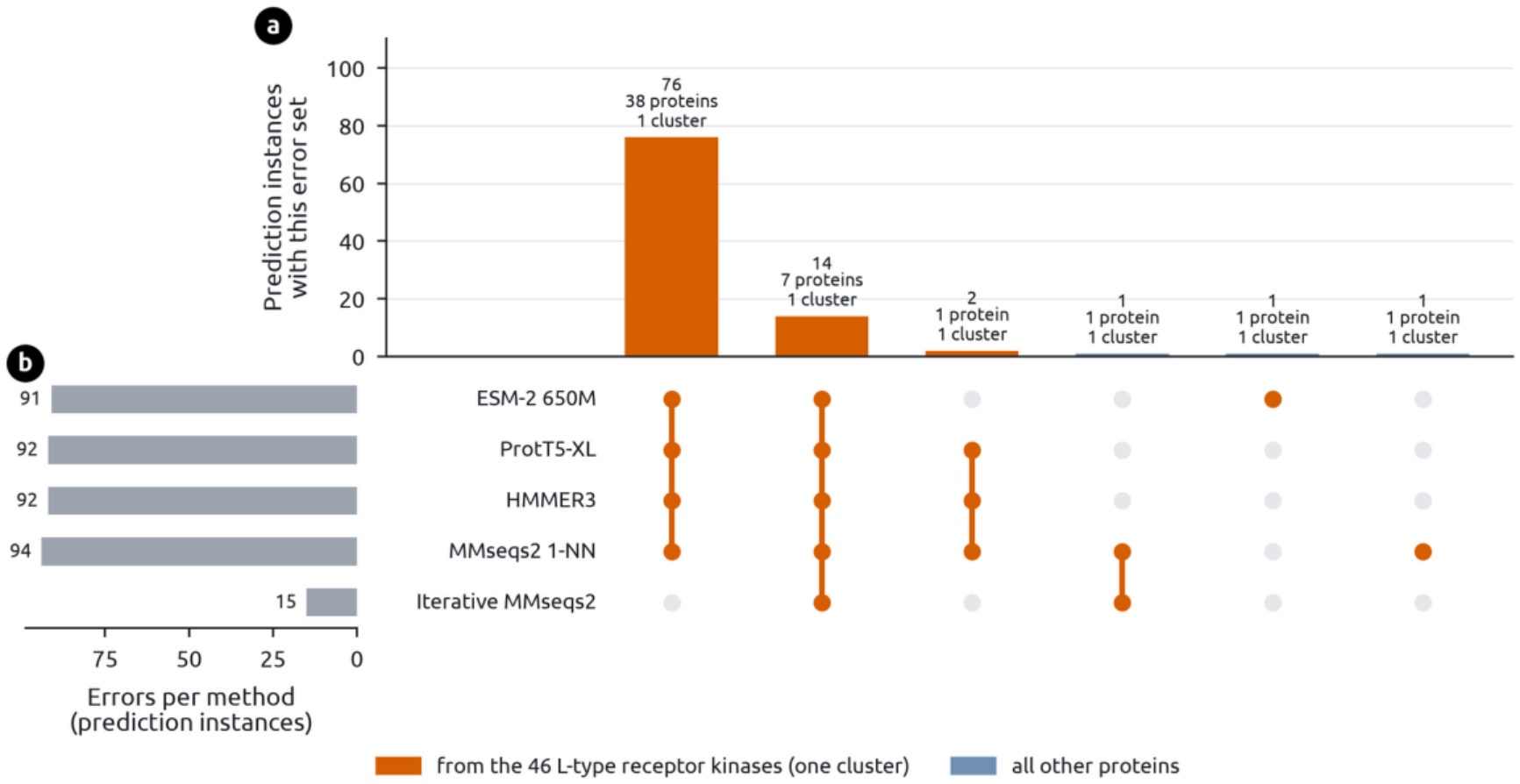
Shared errors of five methods on full-length sequences. (a) Prediction instances (held-out sequence–split pairs) grouped by the set of methods that misclassify them; the six largest sets are shown, and a filled dot marks each method in the set. Bars are split into instances from the 46 L-type receptor kinases (one cluster) and all other proteins; the labels give the number of unique proteins and clusters. (b) Errors per method. Counts are prediction instances (749 per method, 348 unique proteins), not unique proteins.

**Table 4.** Macro-F1 with and without the lectin receptor-kinase cluster. Full length, 30%-identity cluster-disjoint evaluation. Errors are counts over the ten pooled splits.

| **Arm** | **All** | **Without cluster** | **Accuracy on cluster** | **Errors** |
|---|---|---|---|---|
| ESM-2 650M | 0.893 | 0.997 | 0.35 | 91 |
| ESM-2 35M | 0.879 | 0.983 | 0.33 | 106 |
| ProtT5-XL | 0.894 | 1.000 | 0.33 | 92 |
| HMMER3 | 0.894 | 1.000 | 0.33 | 92 |
| MMseqs2 1-NN | 0.893 | 0.999 | 0.33 | 94 |
| iterative MMseqs2 | 0.980 | 0.999 | 0.90 | 15 |
| Foldseek 3Di | 0.904 | 0.984 | 0.49 | 92 |
| AAC+DPC | 0.781 | 0.879 | 0.14 | 201 |

#### Architecture

The Pfam kinase profiles show that 109 of 411 benchmark sequences contain a kinase domain: 46 of the 168 L-type sequences (all 46 are L-type receptor kinases), 49 of the 87 GNA-like sequences, and a few LysM, malectin and C-type sequences; no jacalin, hevein or ricin-B sequence has one. In every case the lectin domain precedes the kinase. UniProt annotates 108 of the 109 as having exactly one transmembrane helix between the two (46 of 46 L-type, 48 of 49 G-type, 14 of 14 others); the remaining G-type sequence (O81832) has none (Fig. 7; Supplementary Table S13). Each of the two receptor-kinase groups is one 30%-identity cluster in the benchmark (1 of 4 L-type clusters; 1 of 7 GNA-like clusters). The lectin regions themselves are classified consistently: the nearest non-self lectin domain outside their own cluster has the same family for 46 of 46 L-type and 49 of 49 GNA-like receptor kinases.

**Fig. 7.**
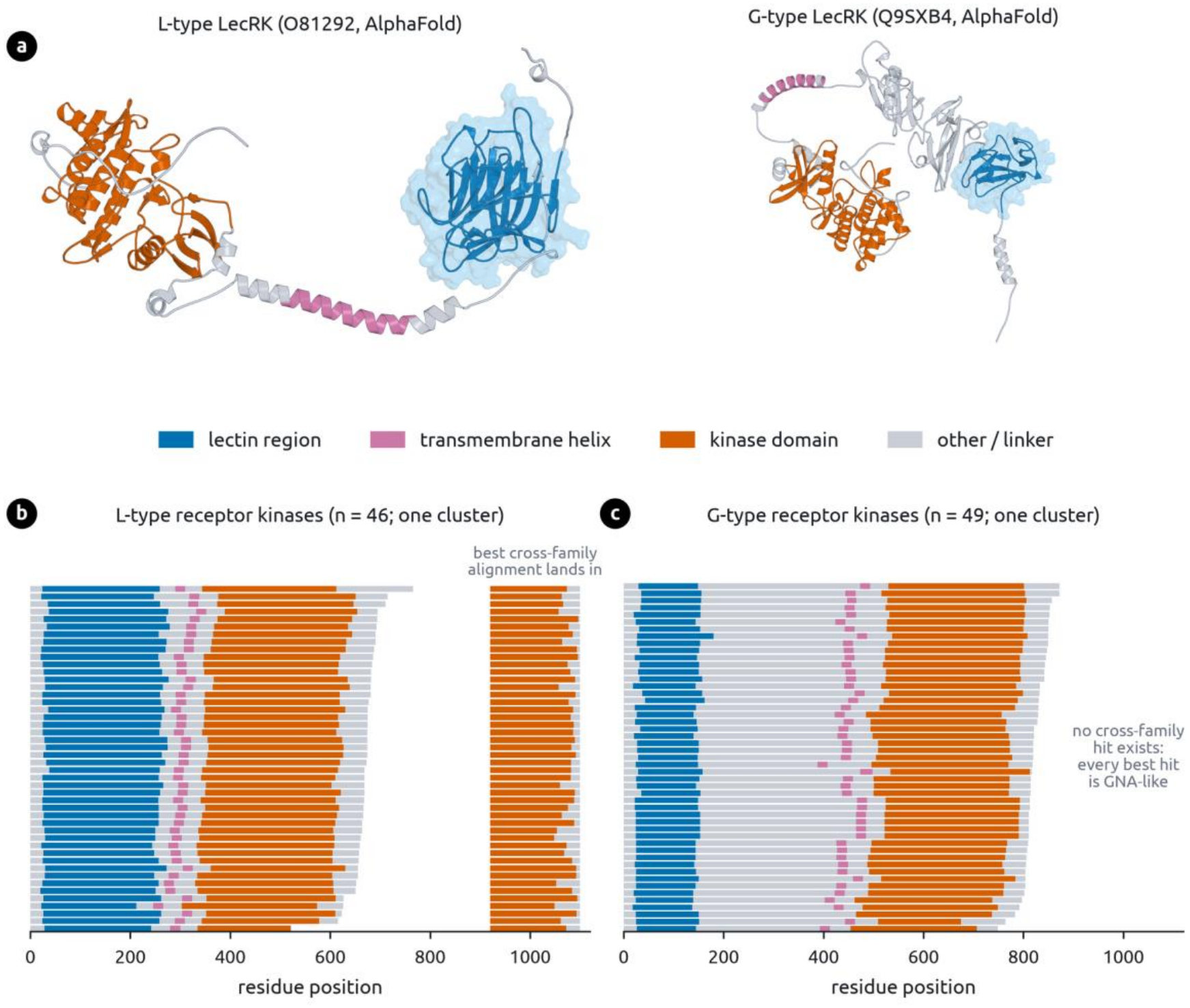
Anatomy of the receptor-kinase shortcut. (a) AlphaFold models of an L-type (O81292) and a G-type (Q9SXB4) lectin receptor kinase coloured by architecture: lectin region (blue, with a translucent surface), transmembrane helix (pink), kinase domain (orange), other (grey). (b, c) Architecture of all 46 L-type and 49 G-type receptor kinases in the benchmark, sorted by length; coordinates from Pfam and UniProt. The bars at the right edge of (b) give, for each L-type sequence, the share of its best cross-family train-only MMseqs2 alignment that falls in the kinase region (orange) and in the lectin region (blue); G-type sequences have no cross-family best hit.

#### Where the similarity is

For the L-type receptor kinases the best cross-family MMseqs2 alignment (median identity 40.3%) places 0.86 of the aligned query residues in the kinase region and 0.00 in the lectin region; over all best hits the shares are 0.63 and 0.26, and for the best HMMER3 domain hit 0.51 and 0.23. Among the five best hits of each L-type receptor kinase outside its own cluster, all 230 were GNA-like sequences when the whole sequence was searched and none of 229 when only the lectin region was searched (Supplementary Fig. S5).

#### Intervention

The 46 L-type receptor kinases form one cluster and give 138 sequence-seed pairs in the three splits where that cluster is in the test set. Accuracy with the unchanged sequence, the lectin region only, the kinase region deleted and the lectin region deleted was 0.35, 1.00, 1.00 and 0.01 for ESM-2 650M; 0.33, 1.00, 1.00 and 0.00 for MMseqs2 1-NN; 0.33, 1.00, 1.00 and 0.00 for HMMER3; and 0.90, 1.00, 1.00 and 0.00 for iterative MMseqs2 (Table 5, Fig. 8). Lectin-region-only and kinase-deleted accuracy was at least 0.80 for every method, and lectin-deleted accuracy was at most 0.50 with at least 60% GNA-like calls. Random equal-length deletions were not neutral controls: an equal-length random region outside the lectin region overlaps most of the kinase region and the reverse, so they reproduce the kinase and lectin deletions (Table 5). Two exploratory controls added after this result shuffled the residues of one region while keeping length and composition: shuffling the kinase region gave accuracy 0.93 (ESM-2 650M), 1.00 (MMseqs2 1-NN) and 1.00 (HMMER3), and shuffling the lectin region gave 0.08, 0.00 and 0.00. These intervals describe 46 sequences of one cluster and are not independent evidence.

**Fig. 8.**
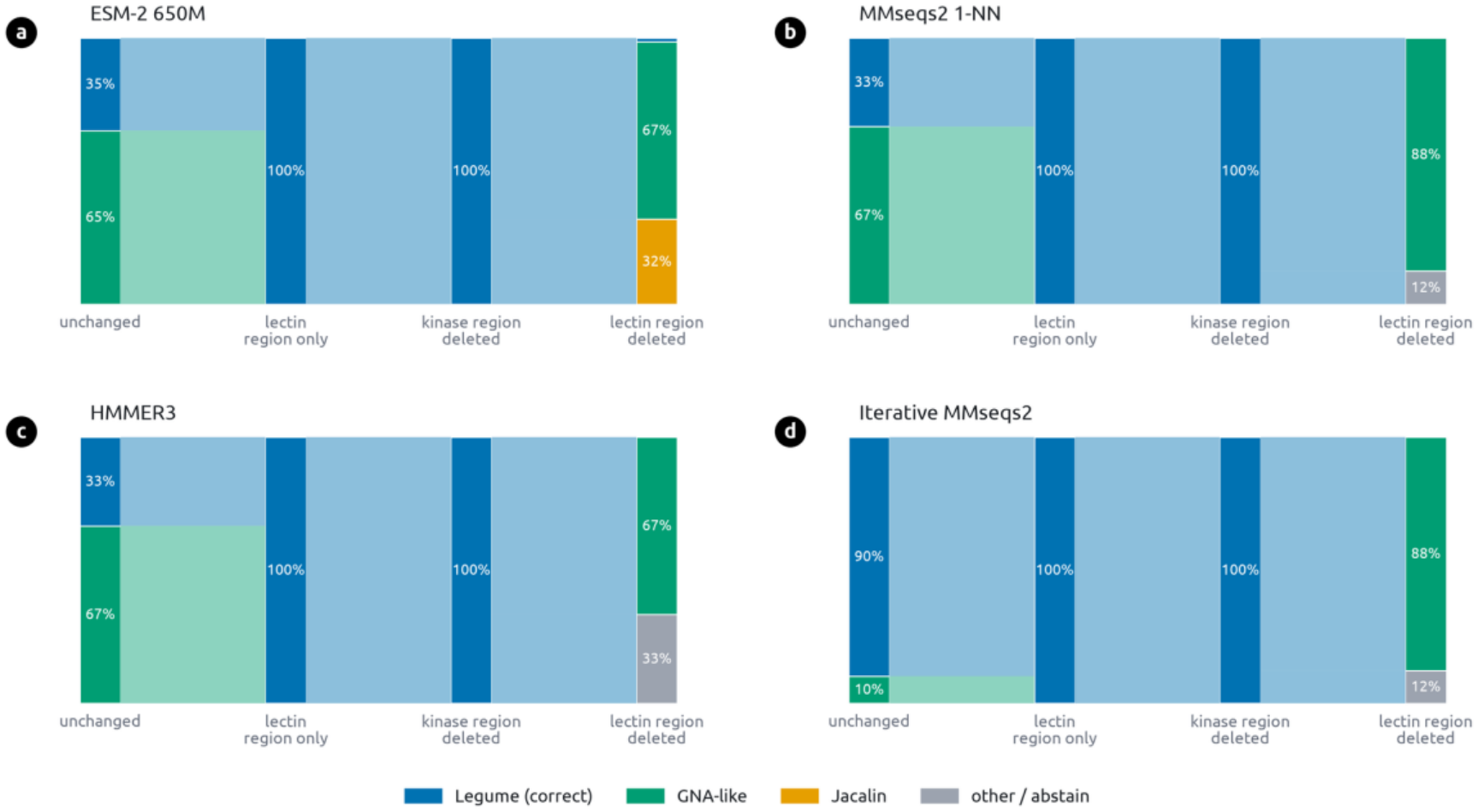
Calls for the 46 L-type receptor kinases after domain interventions. Each panel follows the same 138 sequence–split pairs (46 proteins in three splits). The four columns are independent edits of the unchanged sequence (the unchanged sequence, the lectin region only, the kinase region deleted and the lectin region deleted), not successive edits. Block heights are the share of pairs with each call, and ribbons connect the calls on the same pair in neighbouring columns. All pairs belong to one cluster.

**Table 5.** Intervention on the 46 L-type receptor kinases. One 30%-identity cluster; accuracy with Wilson 95% intervals describing sequences, not clusters.

| **Arm** | **Input** | **Pairs** | **Accuracy** | **95% interval** | **GNA-like calls** |
|---|---|---|---|---|---|
| ESM-2 650M | unchanged | 138 | 0.35 | 0.27 to 0.43 | 0.65 |
| ESM-2 650M | lectin region only | 138 | 1.00 | 0.97 to 1.00 | 0.00 |
| ESM-2 650M | kinase region deleted | 138 | 1.00 | 0.97 to 1.00 | 0.00 |
| ESM-2 650M | lectin region deleted | 138 | 0.01 | 0.00 to 0.05 | 0.67 |
| ESM-2 650M | random region deleted (control for kinase deletion) | 414 | 1.00 | 0.99 to 1.00 | 0.00 |
| ESM-2 650M | random region deleted (control for lectin deletion) | 414 | 0.03 | 0.02 to 0.05 | 0.68 |
| MMseqs2 1-NN | unchanged | 138 | 0.33 | 0.26 to 0.42 | 0.67 |
| MMseqs2 1-NN | lectin region only | 138 | 1.00 | 0.97 to 1.00 | 0.00 |
| MMseqs2 1-NN | kinase region deleted | 138 | 1.00 | 0.97 to 1.00 | 0.00 |
| MMseqs2 1-NN | lectin region deleted | 138 | 0.00 | 0.00 to 0.03 | 0.88 |
| MMseqs2 1-NN | random region deleted (control for kinase deletion) | 414 | 0.99 | 0.98 to 1.00 | 0.01 |
| MMseqs2 1-NN | random region deleted (control for lectin deletion) | 414 | 0.10 | 0.08 to 0.14 | 0.80 |
| HMMER3 | unchanged | 138 | 0.33 | 0.26 to 0.42 | 0.67 |
| HMMER3 | lectin region only | 138 | 1.00 | 0.97 to 1.00 | 0.00 |
| HMMER3 | kinase region deleted | 138 | 1.00 | 0.97 to 1.00 | 0.00 |
| HMMER3 | lectin region deleted | 138 | 0.00 | 0.00 to 0.03 | 0.67 |
| HMMER3 | random region deleted (control for kinase deletion) | 414 | 0.99 | 0.97 to 1.00 | 0.01 |
| HMMER3 | random region deleted (control for lectin deletion) | 414 | 0.13 | 0.10 to 0.17 | 0.67 |
| iterative MMseqs2 | unchanged | 138 | 0.90 | 0.84 to 0.94 | 0.10 |
| iterative MMseqs2 | lectin region only | 138 | 1.00 | 0.97 to 1.00 | 0.00 |
| iterative MMseqs2 | kinase region deleted | 138 | 1.00 | 0.97 to 1.00 | 0.00 |
| iterative MMseqs2 | lectin region deleted | 138 | 0.00 | 0.00 to 0.03 | 0.88 |
| iterative MMseqs2 | random region deleted (control for kinase deletion) | 414 | 1.00 | 0.99 to 1.00 | 0.00 |
| iterative MMseqs2 | random region deleted (control for lectin deletion) | 414 | 0.11 | 0.08 to 0.14 | 0.80 |

#### Natural experiment

The L-type receptor-kinase cluster is in the test set in three of ten splits. In the split where the G-type receptor-kinase cluster is also in the test set, no receptor kinase is in training and the sequences are classified correctly; in the two splits where G-type receptor kinases are in training they are called GNA-like (unchanged-input accuracy over the three splits 0.35, one third). The observed cross-family error was therefore associated with a receptor-kinase clade of the other family being present in training.

#### Stratified results and two-stage rule

Kinase-free sequences (33 clusters) scored Macro-F1 0.996 (ESM-2 650M), 1.000 (HMMER3), 0.999 (MMseqs2 1-NN) and 1.000 (ProtT5-XL). Kinase-containing sequences form 2 clusters, so the small number of independent clusters limits meaningful interval estimation; accuracy on L-type receptor kinases was 0.35 (ESM-2 650M) and 0.90 (iterative MMseqs2), and on G-type receptor kinases 1.00 for all arms. The two-stage rule gave Macro-F1 0.997 (ESM-2 650M), 0.999 (MMseqs2 1-NN), 1.000 (HMMER3) and 0.999 (iterative MMseqs2), against 0.893, 0.893, 0.894 and 0.980 for single-stage full-length input.

### 3.8. Clade ablation on externally sourced clusters

The receptor-kinase result above rests on one cluster per type, so we tested its mechanism on 197 L-type and 139 G-type externally sourced receptor-kinase clusters (Fig. 9, Table 6, Supplementary Table S7 and Fig. S3). Reviewed Swiss-Prot contributed only 8 further candidates, all malectin-like, but unreviewed Viridiplantae receptor kinases with a lectin and a kinase Pfam domain are plentiful (11 850 L-type sequences in 241 clusters from 373 species; 12 534 G-type sequences in 208 clusters from 375 species at 30% identity and coverage 0.8). The test units are one representative per cluster.

**Fig. 9.**
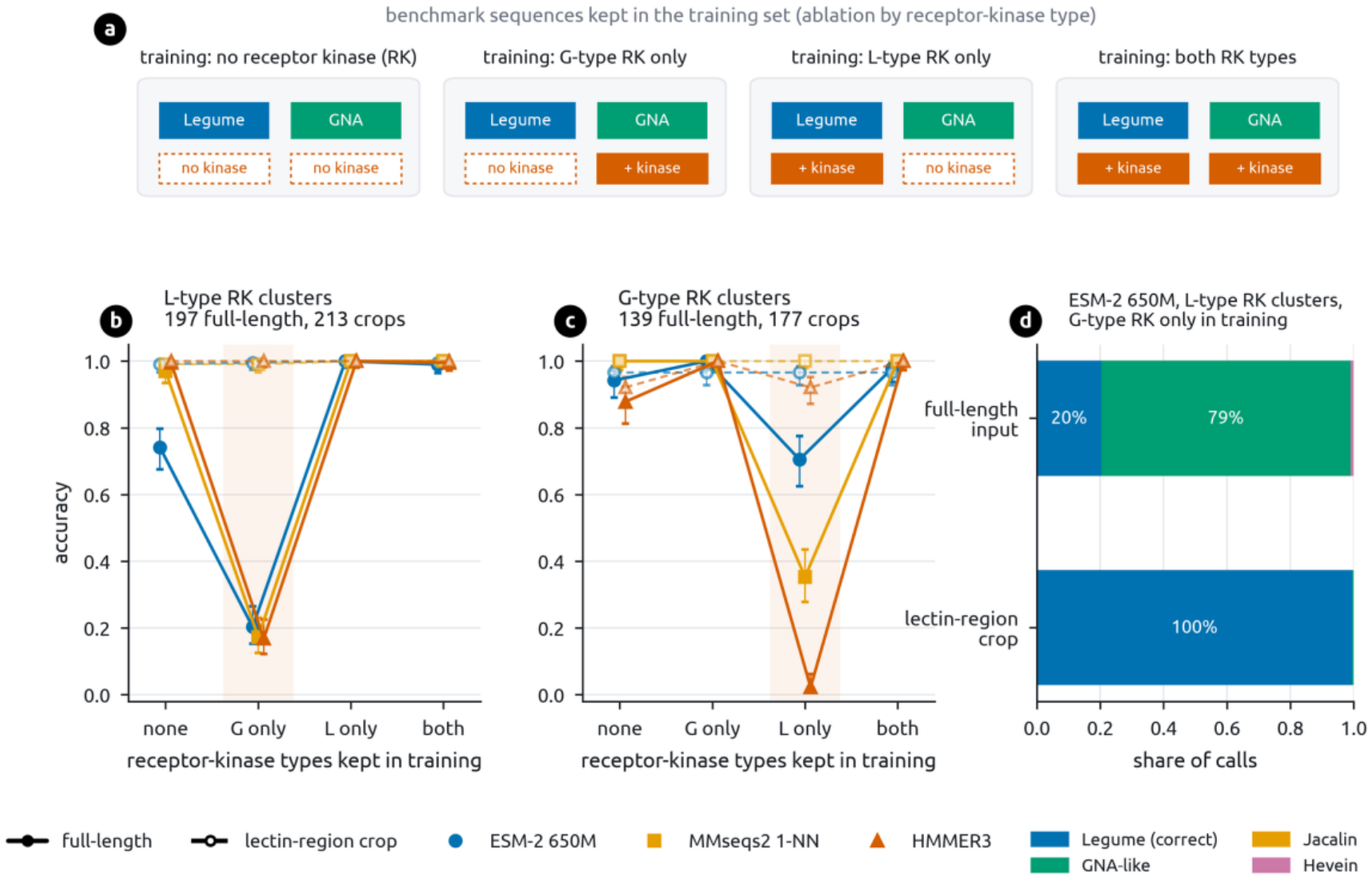
Clade ablation on externally sourced receptor-kinase clusters. (a) Training sets: benchmark sequences with receptor-kinase (RK) members removed by type. (b, c) Accuracy of ESM-2 650M, MMseqs2 1-NN and HMMER3 on externally sourced L-type and G-type RK clusters from the full-length sequence (solid; 197 and 139 clusters, sequences of at most 1022 residues) and the lectin-region crop (dashed, open symbols; 213 and 177 clusters), with Wilson 95% intervals; the shaded band marks the training set in which the other RK type is present and the test type is absent. The full-length and crop sets differ in size; the paired comparison on the 336 shared accessions is in Supplementary Table S17. (d) Calls of the ESM-2 650M probe on L-type RK clusters when only G-type RKs are in training.

**Table 6.** Clade ablation on externally sourced receptor-kinase clusters, paired. Accuracy of each method on the same clusters scored from the full-length sequence, with the kinase region deleted and from the lectin-region crop: the clusters with sequences of at most 1022 residues (197 L-type and 139 G-type; each is one 30%-identity cluster). Differences are against the full-length input, with 95% intervals from a bootstrap over clusters. Deleting the kinase region needs only the kinase annotation; the crop uses the lectin-domain boundary. Accuracy on all 390 crop clusters (213 and 177) and Wilson intervals are in Supplementary Table S7.

| **Training set** | **Test type** | **Method** | **Clusters** | **Full length** | **Kinase deleted** | **Lectin region** | **Lectin region minus full length (95% CI)** | **Kinase deleted minus full length (95% CI)** |
|---|---|---|---|---|---|---|---|---|
| No receptor kinase | L-type | ESM-2 650M | 197 | 0.74 | 0.93 | 0.99 | +0.25 (+0.19 to +0.31) | +0.19 (+0.14 to +0.25) |
| No receptor kinase | L-type | MMseqs2 1-NN | 197 | 0.97 | 0.97 | 0.99 | +0.02 (+0.01 to +0.04) | +0.01 (+0.00 to +0.02) |
| No receptor kinase | L-type | HMMER3 | 197 | 0.99 | 1.00 | 1.00 | +0.01 (+0.00 to +0.02) | +0.01 (+0.00 to +0.02) |
| No receptor kinase | G-type | ESM-2 650M | 139 | 0.94 | 0.97 | 0.96 | +0.01 (-0.03 to +0.06) | +0.03 (+0.01 to +0.06) |
| No receptor kinase | G-type | MMseqs2 1-NN | 139 | 1.00 | 1.00 | 1.00 | +0.00 (+0.00 to +0.00) | +0.00 (+0.00 to +0.00) |
| No receptor kinase | G-type | HMMER3 | 139 | 0.88 | 0.88 | 0.90 | +0.02 (-0.01 to +0.06) | +0.00 (+0.00 to +0.00) |
| G-type only | L-type | ESM-2 650M | 197 | 0.20 | 0.86 | 0.99 | +0.79 (+0.74 to +0.85) | +0.66 (+0.59 to +0.73) |
| G-type only | L-type | MMseqs2 1-NN | 197 | 0.17 | 0.95 | 0.99 | +0.82 (+0.76 to +0.87) | +0.78 (+0.72 to +0.83) |
| G-type only | L-type | HMMER3 | 197 | 0.17 | 0.97 | 1.00 | +0.83 (+0.78 to +0.88) | +0.80 (+0.75 to +0.86) |
| G-type only | G-type | ESM-2 650M | 139 | 1.00 | 1.00 | 0.96 | -0.04 (-0.08 to -0.01) | +0.00 (+0.00 to +0.00) |
| G-type only | G-type | MMseqs2 1-NN | 139 | 1.00 | 1.00 | 1.00 | +0.00 (+0.00 to +0.00) | +0.00 (+0.00 to +0.00) |
| G-type only | G-type | HMMER3 | 139 | 1.00 | 1.00 | 1.00 | +0.00 (+0.00 to +0.00) | +0.00 (+0.00 to +0.00) |
| L-type only | L-type | ESM-2 650M | 197 | 1.00 | 0.98 | 1.00 | +0.00 (+0.00 to +0.00) | -0.02 (-0.04 to +0.00) |
| L-type only | L-type | MMseqs2 1-NN | 197 | 1.00 | 1.00 | 1.00 | +0.00 (+0.00 to +0.00) | +0.00 (+0.00 to +0.00) |
| L-type only | L-type | HMMER3 | 197 | 1.00 | 1.00 | 1.00 | +0.00 (+0.00 to +0.00) | +0.00 (+0.00 to +0.00) |
| L-type only | G-type | ESM-2 650M | 139 | 0.70 | 0.98 | 0.96 | +0.25 (+0.18 to +0.33) | +0.27 (+0.20 to +0.35) |
| L-type only | G-type | MMseqs2 1-NN | 139 | 0.35 | 0.98 | 1.00 | +0.65 (+0.56 to +0.72) | +0.63 (+0.54 to +0.70) |
| L-type only | G-type | HMMER3 | 139 | 0.02 | 0.86 | 0.90 | +0.88 (+0.82 to +0.93) | +0.83 (+0.77 to +0.89) |
| Both types | L-type | ESM-2 650M | 197 | 0.99 | 0.96 | 0.99 | +0.01 (-0.01 to +0.03) | -0.03 (-0.05 to -0.01) |
| Both types | L-type | MMseqs2 1-NN | 197 | 1.00 | 1.00 | 1.00 | +0.00 (+0.00 to +0.00) | +0.00 (+0.00 to +0.00) |
| Both types | L-type | HMMER3 | 197 | 0.99 | 0.98 | 1.00 | +0.01 (+0.00 to +0.02) | -0.01 (-0.03 to +0.01) |
| Both types | G-type | ESM-2 650M | 139 | 0.98 | 0.99 | 0.96 | -0.02 (-0.06 to +0.01) | +0.01 (+0.00 to +0.04) |
| Both types | G-type | MMseqs2 1-NN | 139 | 1.00 | 1.00 | 1.00 | +0.00 (+0.00 to +0.00) | +0.00 (+0.00 to +0.00) |
| Both types | G-type | HMMER3 | 139 | 1.00 | 1.00 | 1.00 | +0.00 (+0.00 to +0.00) | +0.00 (+0.00 to +0.00) |

#### L-type receptor kinases with G-type kinases in training

With L-type receptor kinases removed from training and G-type ones kept, full-length accuracy fell to 0.20 for ESM-2 650M (Wilson CI 0.15 to 0.27), 0.17 for MMseqs2 1-NN (0.13 to 0.23) and 0.17 for HMMER3 (0.12 to 0.23), with 79%, 83% and 83% of calls GNA-like. The lectin-region crop gave 0.99, 0.99 and 1.00 (n = 213 crops). The crop set holds 390 accessions (213 L-type, 177 G-type); the full-length input was scored for the 336 of them with at most 1022 residues (197 and 139). On these 336 shared accessions, L-type accuracy rose from 0.20, 0.17 and 0.17 to 0.99, 0.99 and 1.00 with the crop (paired differences 0.79, 0.82 and 0.83; Supplementary Table S17), so the gain does not come from the different numbers of accessions.

#### Training with both types

With receptor kinases of both types in training, full-length accuracy was 0.99, 1.00 and 0.99 on L-type and 0.98, 1.00 and 1.00 on G-type clusters (ESM-2, MMseqs2, HMMER3), and the lectin-region crop reached at least 0.97 for ESM-2 650M and MMseqs2 1-NN under every training set when all crops are scored (Supplementary Table S7); on the clusters shared with the full-length input the lowest value for these two methods is 0.96 (Table 6).

#### The reverse ablation

With G-type receptor kinases removed and L-type ones kept, full-length accuracy on G-type clusters was 0.35 for MMseqs2 1-NN and 0.02 for HMMER3, but 0.70 for ESM-2 650M. The embedding probe was less sensitive to removal of the G-type clade than the alignment methods.

#### Kinase region deleted

Deleting the kinase region instead of cropping to the lectin domain, which needs no lectin label, restored most of the accuracy. With only G-type receptor kinases in training, L-type accuracy rose from 0.20, 0.17 and 0.17 to 0.86, 0.95 and 0.97 (ESM-2 650M, MMseqs2 1-NN, HMMER3; paired differences 0.66, 0.78 and 0.80), and with only L-type receptor kinases in training, G-type accuracy rose from 0.70, 0.35 and 0.02 to 0.98, 0.98 and 0.86 (Table 6). Kinase-deleted accuracy was at least 0.80 on all 213 L-type clusters with G-type kinases in training (0.85, 0.95 and 0.97) and on all 177 G-type clusters with L-type kinases in training for MMseqs2 1-NN and HMMER3 (0.98 and 0.88), and with both types in training it was within 0.05 of the full-length accuracy for every method (largest difference 0.025). Deletion recovered less than the lectin crop for the ESM-2 probe (0.86 against 0.99 on L-type clusters).

#### No receptor kinase in training

Accuracy was not uniformly high: ESM-2 650M scored 0.74 on L-type clusters (only 0.5% of calls were GNA-like, so these errors are not the GNA artefact), and HMMER3 scored 0.88 on G-type clusters because 17 of 139 had no profile hit. Removing a clade can therefore also cost accuracy without a GNA-like cross-call.

#### Dosage

Starting from the G-type-only training set, adding L-type receptor-kinase clusters raised ESM-2 650M accuracy on held-out L-type clusters from 0.20 (k = 0) to 0.75 (k = 1), 0.90 (k = 2), 0.98 (k = 3 and 5) and 0.995 (k = 10), after which it stayed at 0.995; MMseqs2 1-NN followed the same curve (0.66 at k = 1, 1.00 at k = 10; Fig. 10a). Accuracy reached a plateau from k = 10, with changes of 0.0001 between later settings (0.9950 at k = 20 against 0.9951 at k = 10). A single added cluster recovers most of the loss. In embedding space the full-length L-type receptor kinases lie beside the benchmark receptor kinases, away from the legume lectins, and the lectin-region crop moves them into the legume cluster (Supplementary Fig. S4). In the full 1280-dimensional embedding space the cosine distance of the 46 benchmark L-type receptor kinases to the centroid of kinase-free legume lectins fell from 0.026 to 0.017 when the kinase region was deleted and to 0.016 for the lectin region alone, while their distance to the centroid of G-type receptor kinases rose from 0.013 to 0.026 and 0.043 (Fig. 10b, c).

**Fig. 10.**
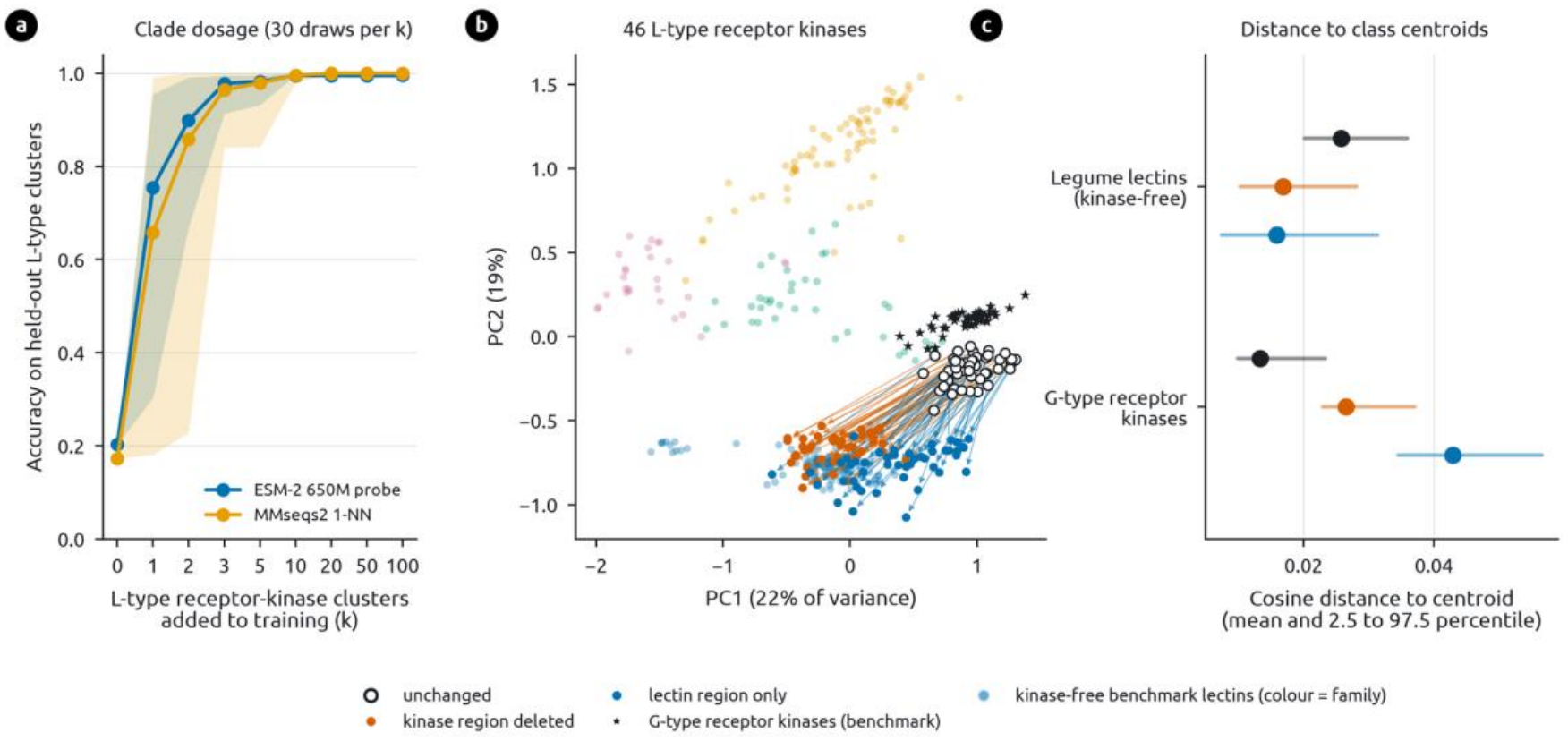
Clade dosage and embedding displacement. (a) Accuracy on held-out L-type receptor-kinase (RK) clusters as L-type RK cluster representatives are added to a training set that contains G-type RKs only (mean and 2.5 to 97.5 percentile over 30 draws). (b) Principal-component projection (fitted on the benchmark sequences) of ESM-2 650M embeddings: kinase-free benchmark lectins coloured by family, benchmark G-type RKs (stars), and each of the 46 benchmark L-type RKs as the unchanged sequence (open circle) with arrows to its kinase-deleted (vermillion) and lectin-only (blue) embedding. (c) Cosine distance of the same 46 embeddings to the centroid of kinase-free legume lectins and of the G-type RKs, in the full 1280-dimensional space (mean and 2.5 to 97.5 percentile). A t-SNE view of the external clusters is in Supplementary Fig. S4.

#### Summary

The mechanism (a kinase-region cue pointing to the receptor-kinase clade present in training) is supported on 197 externally sourced clusters, but its generality to every training composition is not: with no receptor kinase in training some methods lose accuracy without GNA-like cross-calls, and the embedding probe is less sensitive than the alignment methods when the G-type clade is absent (Supplementary Table S7).

#### Replication with both types in training

Models were also trained on all benchmark sequences, which include both receptor-kinase types, and applied to the representatives. All three methods were highly accurate on both receptor-kinase types. From the full-length sequence, accuracy was 0.99 (ESM-2 650M), 1.00 (MMseqs2 1-NN) and 0.99 (HMMER3) on 197 L-type representatives, and 0.98, 1.00 and 1.00 on 139 G-type representatives. From the lectin-region crop, accuracy on the clusters shared with the full-length input ranged from 0.96 (ESM-2 650M, G-type) to 1.00 (Table 6). Cropping did not consistently improve performance under this training composition: the paired differences lie between -0.02 (ESM-2 650M, G-type; interval -0.06 to 0.01) and 0.01 (Table 6), and the unpaired differences in Supplementary Table S8 are at most 0.012 over all representatives and over those below 30% identity to the benchmark (for G-type representatives of 30% to 90% identity the crop was lower by 0.03 for ESM-2 650M). The HMMER3 arm shares its label source with the Pfam definition, so ESM-2 650M and MMseqs2 1-NN are the primary arms here.

### 3.9. Residue attribution

On 79 sugar-bound structures (12 clusters), with attribution computed by a model that had not seen the structure’s cluster, occlusion saliency had a mean AUROC of 0.5055 for carbohydrate-contact residues (cluster-bootstrap CI 0.4788 to 0.5731), against 0.5041 for random scores and 0.5771 for the hydropathy control (difference from hydropathy -0.0716, CI -0.0853 to -0.0149). In 53% of structures the AUROC was above 0.5. Family-level classification does not require localisation of carbohydrate-binding residues, and these results do not support using the attributions for that purpose (Fig. 11; per-structure values in Supplementary Table S12; the contact residues are illustrated in Supplementary Fig. S2).

**Fig. 11.**
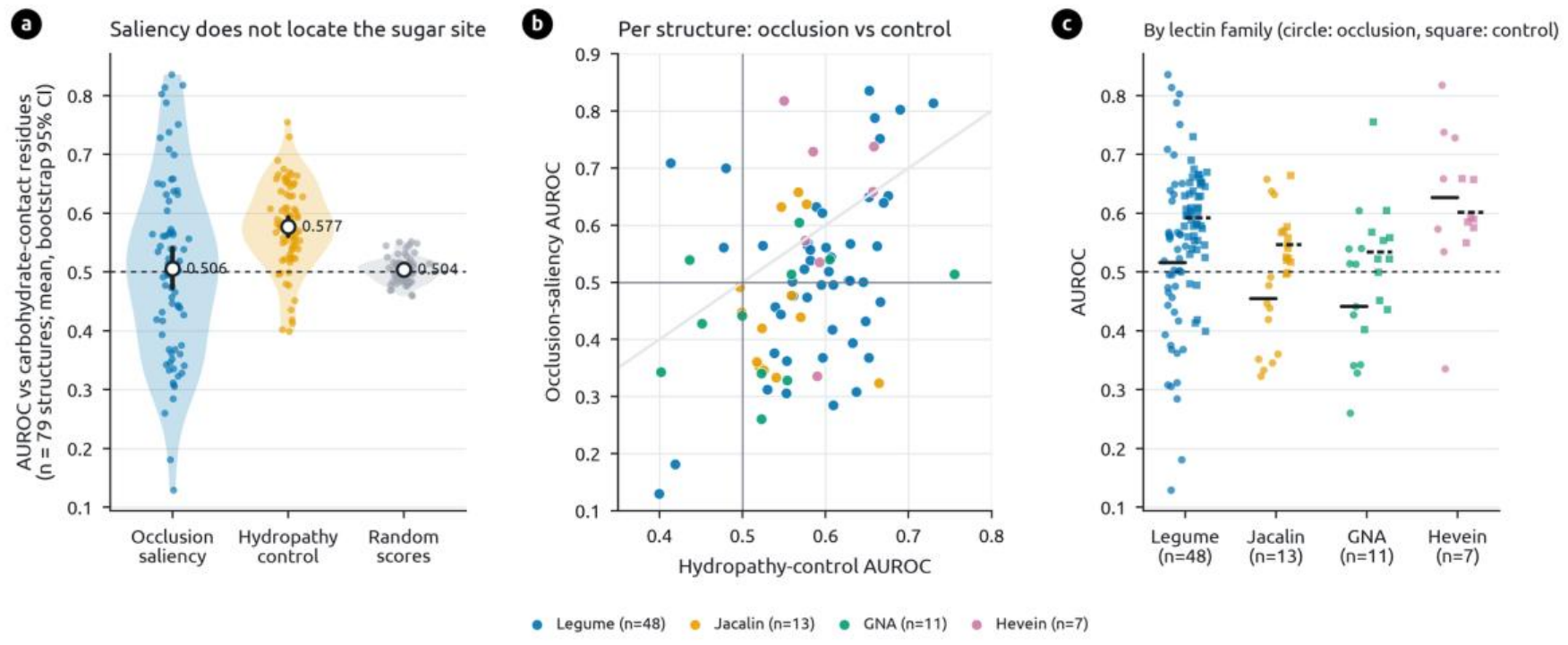
Occlusion saliency against carbohydrate-contact residues. (a) Per-structure AUROC of occlusion saliency, the hydropathy control (residue hydropathy as score) and random scores (mean of 20 uniformly random score vectors per structure); the large circle is the mean with a 95% interval from a bootstrap over 30%-identity clusters. (b) Occlusion against hydropathy AUROC for each structure, coloured by lectin family. (c) The same values by family.

### 3.10. Legume screen

Among 40 screened legume proteins, 38 were InterPro-consistent with the prediction. The Lablab arcelin Q000X0 is predicted as a legume lectin with probability 1.0 although arcelins are the non-binding decoy class; it is reported as a failure case together with the polygalacturonase inhibitor P58822. Structural support was checked against the PDB with all 1084 hits to benchmark entries removed: 24 of 40 predictions were supported, none contradicted and 16 unresolved. Twelve of the unresolved cases are annotated as protein kinases (lectin receptor kinases, whose best structural hit is a kinase, so a family lexicon cannot resolve them), 3 have a best hit whose title names a lectin that the lexicon did not contain (a *Butea monosperma* lectin), and 1 has no qualifying hit. Arcelin Q000X0 has a legume-lectin fold hit with TM-score 0.96, which shows that structural similarity cannot separate arcelins from true lectins. One control protein (a defensin predicted as hevein-type) was called a lectin.

A re-audit by architecture used criteria written after the first audit had been seen (they add the *Butea* lexicon term and a lectin-region crop for kinase-containing proteins) and was therefore not blind. It gave 26 of 27 supported for lectin-only proteins and 13 of 13 for kinase-containing proteins judged on the cropped lectin region, a final tally of 39 supported, none contradicted and 1 unresolved of 40 (Supplementary Table S11). Most legume lectin calls in this panel are receptor kinases (12 of 17), so family-level calls for them should be judged on the lectin region.

### 3.11. Sensitivity to the clustering threshold

At 40% and 50% identity the lectin receptor-kinase cluster no longer sits wholly in the test set, and ESM-2 650M and MMseqs2 1-NN make identical calls. ESM-2 650M against HMMER3 was inconclusive at 40% (difference 0.033, CI 0.000 to 0.159) and superior by interval but not after Holm correction at 50% (difference 0.088, CI 0.002 to 0.226, Holm p 0.19). Against MMseqs2 1-NN it was equivalent at both thresholds (difference 0.000, CI 0.000 to 0.000). It was superior to composition features at both thresholds (0.074, CI 0.015 to 0.248; 0.023, CI 0.004 to 0.053; Supplementary Table S9).

## 4. Discussion

On four plant lectin families, a frozen ESM-2 650M probe was equivalent within ±0.02 Macro-F1 to MMseqs2 1-NN and train-only HMMER3 in cluster-disjoint evaluation, and in the broader label space the homology arms were numerically ahead of the probe. The near-equivalence was largely attributable to shared errors on a single cluster of L-type lectin receptor kinases and near-perfect scores elsewhere. The architecture analysis explains why: those sequences are classified by their kinase region, which resembles the kinase region of the G-type receptor kinases that remain in training. Removing the kinase region, shuffling it, or classifying the lectin region alone restores accuracy. The clade ablation on 197 and 139 externally sourced clusters supports the mechanism: the error appeared when one receptor-kinase type was absent and the other present, it followed the training composition, one added L-type cluster recovered most of the lost accuracy, and it occurred in all three model classes tested (probe, nearest neighbour and profile HMM), although the embedding probe was less sensitive than the alignment methods in the reverse direction. The error therefore arises when cluster-disjoint evaluation removes the only clade of one receptor-kinase type from training. At the isolated-domain level, the comparison depends on the split design: when a family sits entirely in one fold, or when the HMMER3 threshold grid forces abstentions, apparent differences arise that disappear with a design that spreads each family across clusters.

For users, the practical advice is to use homology tools first, to annotate kinase domains, and to classify the lectin region when the protein is a receptor kinase from a clade that is poorly represented in the reference set. For benchmark builders, the lesson is to check multidomain architecture before treating a split as homology-controlled: sequence-identity clustering at full length treats the lectin and the kinase region as one unit, so a family label assigned by one domain can be predicted from another. This is a concrete case of shortcut learning [40] that identity clustering alone does not prevent, and it adds to the evidence that benchmark design decides the conclusion [36,37].

Why do an embedding probe, a nearest-neighbour search and a profile HMM make the same biologically misleading call? We interpret it as follows. The three methods represent and score sequences differently, but each can be influenced by similarity that lies in the kinase region rather than in the lectin domain that determines the family label. Local alignments and profile HMM hits can favour the conserved kinase region (for the L-type receptor kinases, 0.86 of the aligned residues of the best cross-family alignment fall in the kinase region and 0.00 in the lectin region), whereas mean-pooled language-model embeddings may carry signal from both domains. Whichever label the nearest or best-fitting training sequences carry is then assigned. In embedding space the full-length L-type receptor kinases lie beside the benchmark receptor kinases and away from the legume lectins, and the lectin-region crop moves them into the legume cluster (Fig. 10b, c; Supplementary Fig. S4). Earlier work showed that language-model likelihoods carry a species bias that follows uneven species representation in training databases [38] and that the accuracy of alignment-based annotation transfer depends on the protein family [39]; our results add an architectural cause of errors shared by methods and show that it can be tested by removing a clade from training.

### 4.1. Limitations

1. Only four families are testable, and legume lectins contribute four single-linkage clusters, below the adequacy floor, so intervals are wide and the study cannot detect differences smaller than the minimum detectable difference reported with each comparison.
2. Family labels are partly InterPro-derived; the label check is a database-consistency screen (it compares labels with the databases they came from), not independent human adjudication, and a structure-derived-label subset is reported instead.
3. Of the PLMs considered, ESM-2 (8M to 3B), ProtBert, ProtT5 and Ankh-base were run; SaProt [72] needs structure tokens for every sequence, ESM3 [25] was not run, and probes were linear on mean-pooled embeddings.
4. The benchmark has one cluster of each receptor-kinase type, so the intervention intervals describe sequences and not independent clusters; the clade ablation uses unreviewed records with Pfam-defined labels, so agreement with them is database agreement and not independent biological validation.
5. Cluster-disjoint evaluation separates supervised training from testing only; the language models were pretrained on large sequence databases that may contain benchmark proteins, and this exposure was not controlled.
6. Computational predictions do not establish carbohydrate binding or biological activity.

## 5. Conclusions

Under cluster-disjoint evaluation at 30% identity, the principal comparisons did not show an advantage of protein language model probes over homology tools for plant lectin family classification. A frozen ESM-2 probe was equivalent within ±0.02 Macro-F1 to MMseqs2 1-NN and train-only HMMER3 on full-length sequences and was not superior at the domain level or in the broader label hierarchy. This near-equivalence was largely due to shared errors on one cluster of lectin receptor kinases, which the single-pass methods tested assigned to the family whose kinase region was present in training; deleting the annotated kinase region or classifying the lectin region substantially reduced the error under the conditions evaluated. Benchmarks of multidomain protein families should check architecture before treating a split as homology-controlled.

## Supporting information

Supplementary_Data_1_curated_dataset

Supplementary_Data_2_held_out_predictions

Supplementary_Data_3_receptor_kinase_architecture

Supplementary_Data_4_clade_ablation_predictions

## CRediT authorship contribution statement

**Dilwar Hossain Noor:** Conceptualization, Methodology, Software, Validation, Formal analysis, Investigation, Data curation, Visualization, Writing – original draft, Writing – review and editing.

**Mohammad Taufiq Alam:** Supervision, Writing – review and editing.

## Data availability

The datasets supporting the conclusions of this article, including curated sequences and labels, split files, held-out predictions, result tables, figure source data and frozen models, are available in the Zenodo repository at https://doi.org/10.5281/zenodo.24699903 (CC BY 4.0) [65]. Supplementary Data 1 to 4 contain the curated dataset, held-out predictions, receptor-kinase architecture table and clade-ablation predictions, respectively. Sequences and structures obtained from UniProt, the Protein Data Bank, UniLectin3D and the AlphaFold Protein Structure Database are identified by their accession numbers and remain subject to their respective terms of use.

## Code availability

The research code, including analysis scripts, the classifier command-line tool, tests and configuration files, is available at https://github.com/bio-grids/lectin-plm-benchmark under the MIT licence. The archived version (v1.0.3) is available at https://doi.org/10.5281/zenodo.24699904 [73]. Analyses were run in version-pinned container images, which are archived on Zenodo [67–71] and listed in Supplementary Table S14. Operating system: Linux (Docker); programming language: Python 3; other requirements: NVIDIA GPU with 12 GB memory for the protein language model embedding workflow.

## Declaration of generative AI and AI-assisted technologies in the manuscript preparation process

During the preparation of this work the authors used Claude Code (Anthropic) to automate running analyses, to generate tables and figures, and to check that the numbers in the text match the tables. After using this tool, the authors reviewed and edited the content as needed and take full responsibility for the content of the published article.

## Acknowledgements

We thank the maintainers of UniProt, the Protein Data Bank, UniLectin3D, Pfam/InterPro and the AlphaFold Protein Structure Database for open resources.

## Supplementary material

**Supplementary material (DOCX)**

Supplementary methods, dataset summaries, model configurations, supplementary results, Tables S1 to S18 and Figures S1 to S5.

**Supplementary Data 1. Curated plant lectin dataset (CSV).** Deduplicated full-length protein sequences with accessions, taxonomy, fold, class and family labels, evidence tier and 30% cluster assignment.

**Supplementary Data 2. Held-out predictions (CSV).** Predictions of each compared method for every evaluation design and seed, with record and cluster identifiers, true labels and predicted labels.

**Supplementary Data 3. Receptor-kinase architecture (CSV).** Protein length, kinase-domain coordinates, transmembrane helices and signal peptides of the benchmark sequences.

**Supplementary Data 4. Clade-ablation predictions (CSV).** Predictions for the externally sourced L-type and G-type receptor-kinase clusters under each training composition, for full-length, kinase-deleted and lectin-region input.

## References

1. Van Damme EJM. 35 years in plant lectin research: a journey from basic science to applications in agriculture and medicine. Glycoconj J. 2021;39(1):83–97. 10.1007/s10719-021-10015-x

2. De Coninck T, Van Damme EJM. Review: the multiple roles of plant lectins. Plant Sci. 2021;313:111096. 10.1016/j.plantsci.2021.111096

3. Van Damme EJM, Peumans WJ, Barre A, Rougé P. Plant lectins: a composite of several distinct families of structurally and evolutionary related proteins with diverse biological roles. Crit Rev Plant Sci. 1998;17(6):575–692. 10.1080/07352689891304276

4. Sharon N. History of lectins: from hemagglutinins to biological recognition molecules. Glycobiology. 2004;14(11):53R–62R. 10.1093/glycob/cwh122

5. Peumans WJ, Van Damme E. Lectins as plant defense proteins. Plant Physiol. 1995;109(2):347–352. 10.1104/pp.109.2.347

6. Lannoo N, Van Damme EJM. Lectin domains at the frontiers of plant defense. Front Plant Sci. 2014;5. 10.3389/fpls.2014.00397

7. Shiu SH, Bleecker AB. Receptor-like kinases from Arabidopsis form a monophyletic gene family related to animal receptor kinases. Proc Natl Acad Sci U S A. 2001;98(19):10763–10768. 10.1073/pnas.181141598

8. Bouwmeester K, Govers F. Arabidopsis L-type lectin receptor kinases: phylogeny, classification, and expression profiles. J Exp Bot. 2009;60(15):4383–4396. 10.1093/jxb/erp277

9. Singh P, Zimmerli L. Lectin receptor kinases in plant innate immunity. Front Plant Sci. 2013;4. 10.3389/fpls.2013.00124

10. Wang Y, Bouwmeester K. L-type lectin receptor kinases: new forces in plant immunity. PLoS Pathog. 2017;13(8):e1006433. 10.1371/journal.ppat.1006433

11. Sun Y, Qiao Z, Muchero W, Chen JG. Lectin receptor-like kinases: the sensor and mediator at the plant cell surface. Front Plant Sci. 2020;11:596301. 10.3389/fpls.2020.596301

12. Liu L, Liu J, Xu N. Ligand recognition and signal transduction by lectin receptor-like kinases in plant immunity. Front Plant Sci. 2023;14:1201805. 10.3389/fpls.2023.1201805

13. Choi J, Tanaka K, Cao Y, Qi Y, Qiu J, Liang Y, et al. Identification of a plant receptor for extracellular ATP. Science. 2014;343(6168):290–294. 10.1126/science.343.6168.290

14. Bonnardel F, Mariethoz J, Salentin S, Robin X, Schroeder M, Perez S, et al. UniLectin3D, a database of carbohydrate binding proteins with curated information on 3D structures and interacting ligands. Nucleic Acids Res. 2018;47(D1):D1236–D1244. 10.1093/nar/gky832

15. Bonnardel F, Mariethoz J, Pérez S, Imberty A, Lisacek F. LectomeXplore, an update of UniLectin for the discovery of carbohydrate-binding proteins based on a new lectin classification. Nucleic Acids Res. 2020;49(D1):D1548–D1554. 10.1093/nar/gkaa1019

16. Bonnardel F, Perez S, Lisacek F, Imberty A. Structural database for lectins and the UniLectin web platform. In: Methods in Molecular Biology. Springer US; 2020. p. 1–14. 10.1007/978-1-0716-0430-4_1

17. Mistry J, Chuguransky S, Williams L, Qureshi M, Salazar GA, Sonnhammer ELL, et al. Pfam: the protein families database in 2021. Nucleic Acids Res. 2020;49(D1):D412–D419. 10.1093/nar/gkaa913

18. Eddy SR. Accelerated profile HMM searches. PLoS Comput Biol. 2011;7(10):e1002195. 10.1371/journal.pcbi.1002195

19. Lundstrøm J, Korhonen E, Lisacek F, Bojar D. LectinOracle: a generalizable deep learning model for lectin–glycan binding prediction. Adv Sci. 2021;9(1):2103807. 10.1002/advs.202103807

20. Bojar D, Lisacek F. Glycoinformatics in the artificial intelligence era. Chem Rev. 2022;122(20):15971–15988. 10.1021/acs.chemrev.2c00110

21. Rives A, Meier J, Sercu T, Goyal S, Lin Z, Liu J, et al. Biological structure and function emerge from scaling unsupervised learning to 250 million protein sequences. Proc Natl Acad Sci U S A. 2021;118(15):e2016239118. 10.1073/pnas.2016239118

22. Lin Z, Akin H, Rao R, Hie B, Zhu Z, Lu W, et al. Evolutionary-scale prediction of atomic-level protein structure with a language model. Science. 2023;379(6637):1123–1130. 10.1126/science.ade2574

23. Elnaggar A, Heinzinger M, Dallago C, Rehawi G, Wang Y, Jones L, et al. ProtTrans: toward understanding the language of life through self-supervised learning. IEEE Trans Pattern Anal Mach Intell. 2022;44(10):7112–7127. 10.1109/TPAMI.2021.3095381

24. Elnaggar A, Essam H, Salah-Eldin W, Moustafa W, Elkerdawy M, Rochereau C, et al. Ankh: optimized protein language model unlocks general-purpose modelling. arXiv [Preprint]. 2023. 10.48550/arXiv.2301.06568

25. Hayes T, Rao R, Akin H, Sofroniew NJ, Oktay D, Lin Z, et al. Simulating 500 million years of evolution with a language model. Science. 2025;387(6736):850–858. 10.1126/science.ads0018

26. Littmann M, Heinzinger M, Dallago C, Olenyi T, Rost B. Embeddings from deep learning transfer GO annotations beyond homology. Sci Rep. 2021;11(1):1160. 10.1038/s41598-020-80786-0

27. Heinzinger M, Littmann M, Sillitoe I, Bordin N, Orengo C, Rost B. Contrastive learning on protein embeddings enlightens midnight zone. NAR Genom Bioinform. 2022;4(2):lqac043. 10.1093/nargab/lqac043

28. Villegas-Morcillo A, Gomez AM, Sanchez V. An analysis of protein language model embeddings for fold prediction. Brief Bioinform. 2022;23(3):bbac142. 10.1093/bib/bbac142

29. Unsal S, Atas H, Albayrak M, Turhan K, Acar AC, Doğan T. Learning functional properties of proteins with language models. Nat Mach Intell. 2022;4(3):227–245. 10.1038/s42256-022-00457-9

30. Bileschi ML, Belanger D, Bryant DH, Sanderson T, Carter B, Sculley D, et al. Using deep learning to annotate the protein universe. Nat Biotechnol. 2022;40(6):932–937. 10.1038/s41587-021-01179-w

31. Yu T, Cui H, Li JC, Luo Y, Jiang G, Zhao H. Enzyme function prediction using contrastive learning. Science. 2023;379(6639):1358–1363. 10.1126/science.adf2465

32. Liu W, Wang Z, You R, Xie C, Wei H, Xiong Y, et al. PLMSearch: protein language model powers accurate and fast sequence search for remote homology. Nat Commun. 2024;15(1):2775. 10.1038/s41467-024-46808-5

33. Kaminski K, Ludwiczak J, Pawlicki K, Alva V, Dunin-Horkawicz S. pLM-BLAST: distant homology detection based on direct comparison of sequence representations from protein language models. Bioinformatics. 2023;39(10):btad579. 10.1093/bioinformatics/btad579

34. Hamamsy T, Morton JT, Blackwell R, Berenberg D, Carriero N, Gligorijevic V, et al. Protein remote homology detection and structural alignment using deep learning. Nat Biotechnol. 2023;42(6):975–985. 10.1038/s41587-023-01917-2

35. Johnson SR, Peshwa M, Sun Z. Sensitive remote homology search by local alignment of small positional embeddings from protein language models. eLife. 2024;12:RP91415. 10.7554/eLife.91415

36. Kapoor S, Narayanan A. Leakage and the reproducibility crisis in machine-learning-based science. Patterns (N Y). 2023;4(9):100804. 10.1016/j.patter.2023.100804

37. Bernett J, Blumenthal DB, List M. Cracking the black box of deep sequence-based protein–protein interaction prediction. Brief Bioinform. 2024;25(2):bbae076. 10.1093/bib/bbae076

38. Ding F, Steinhardt J. Protein language models are biased by unequal sequence sampling across the tree of life. bioRxiv [Preprint]. 2024. 10.1101/2024.03.07.584001

39. Busi R, Machingal P, Hemachandra N, Balaji PV. Systematic assessment of homology-based methods for fine-grained functional annotation using diverse protein families. bioRxiv [Preprint]. 2025. 10.1101/2025.09.17.676781

40. Geirhos R, Jacobsen JH, Michaelis C, Zemel R, Brendel W, Bethge M, et al. Shortcut learning in deep neural networks. Nat Mach Intell. 2020;2(11):665–673. 10.1038/s42256-020-00257-z

41. Walsh I, Fishman D, Garcia-Gasulla D, Titma T, Pollastri G, Capriotti E, et al. DOME: recommendations for supervised machine learning validation in biology. Nat Methods. 2021;18(10):1122–1127. 10.1038/s41592-021-01205-4

42. The UniProt Consortium. UniProt: the universal protein knowledgebase in 2025. Nucleic Acids Res. 2024;53(D1):D609–D617. 10.1093/nar/gkae1010

43. Blum M, Andreeva A, Florentino LC, Chuguransky SR, Grego T, Hobbs E, et al. InterPro: the protein sequence classification resource in 2025. Nucleic Acids Res. 2024;53(D1):D444–D456. 10.1093/nar/gkae1082

44. Steinegger M, Söding J. MMseqs2 enables sensitive protein sequence searching for the analysis of massive data sets. Nat Biotechnol. 2017;35(11):1026–1028. 10.1038/nbt.3988

45. Li W, Godzik A. Cd-hit: a fast program for clustering and comparing large sets of protein or nucleotide sequences. Bioinformatics. 2006;22(13):1658–1659. 10.1093/bioinformatics/btl158

46. Steinegger M, Söding J. Clustering huge protein sequence sets in linear time. Nat Commun. 2018;9(1):2542. 10.1038/s41467-018-04964-5

47. Katoh K, Standley DM. MAFFT multiple sequence alignment software version 7: improvements in performance and usability. Mol Biol Evol. 2013;30(4):772–780. 10.1093/molbev/mst010

48. Johnson LS, Eddy SR, Portugaly E. Hidden Markov model speed heuristic and iterative HMM search procedure. BMC Bioinformatics. 2010;11(1):431. 10.1186/1471-2105-11-431

49. van Kempen M, Kim SS, Tumescheit C, Mirdita M, Lee J, Gilchrist CLM, et al. Fast and accurate protein structure search with Foldseek. Nat Biotechnol. 2023;42(2):243–246. 10.1038/s41587-023-01773-0

50. Jumper J, Evans R, Pritzel A, Green T, Figurnov M, Ronneberger O, et al. Highly accurate protein structure prediction with AlphaFold. Nature. 2021;596(7873):583–589. 10.1038/s41586-021-03819-2

51. Varadi M, Anyango S, Deshpande M, Nair S, Natassia C, Yordanova G, et al. AlphaFold Protein Structure Database: massively expanding the structural coverage of protein-sequence space with high-accuracy models. Nucleic Acids Res. 2021;50(D1):D439–D444. 10.1093/nar/gkab1061

52. Pedregosa F, Varoquaux G, Gramfort A, Michel V, Thirion B, Grisel O, et al. Scikit-learn: machine learning in Python. J Mach Learn Res. 2011;12:2825–2830. https://jmlr.org/papers/v12/pedregosa11a.html

53. Hu EJ, Shen Y, Wallis P, Allen-Zhu Z, Li Y, Wang S, et al. LoRA: low-rank adaptation of large language models. In: International Conference on Learning Representations (ICLR 2022). 2022. 10.48550/arXiv.2106.09685

54. Schmirler R, Heinzinger M, Rost B. Fine-tuning protein language models boosts predictions across diverse tasks. Nat Commun. 2024;15(1):7407. 10.1038/s41467-024-51844-2

55. Rao R, Bhattacharya N, Thomas N, Duan Y, Chen X, Canny J, et al. Evaluating protein transfer learning with TAPE. In: Wallach H, Larochelle H, Beygelzimer A, d’Alché-Buc F, Fox E, Garnett R, editors. Advances in Neural Information Processing Systems 32. Red Hook (NY): Curran Associates; 2019. 10.48550/arXiv.1906.08230

56. Dallago C, Mou J, Johnston KE, Wittmann BJ, Bhattacharya N, Goldman S, et al. FLIP: benchmark tasks in fitness landscape inference for proteins. NeurIPS 2021 Datasets and Benchmarks Track; bioRxiv [Preprint]. 2021. 10.1101/2021.11.09.467890

57. Notin P, Kollasch AW, Ritter D, van Niekerk L, Paul S, Spinner H, et al. ProteinGym: large-scale benchmarks for protein fitness prediction and design. In: Advances in Neural Information Processing Systems 36. 2023. p. 64331–64379. 10.52202/075280-2810

58. Efron B. Bootstrap methods: another look at the jackknife. Ann Stat. 1979;7(1):1–26. 10.1214/aos/1176344552

59. Field CA, Welsh AH. Bootstrapping clustered data. J R Stat Soc Series B Stat Methodol. 2007;69(3):369–390. 10.1111/j.1467-9868.2007.00593.x

60. Walker E, Nowacki AS. Understanding equivalence and noninferiority testing. J Gen Intern Med. 2010;26(2):192–196. 10.1007/s11606-010-1513-8

61. Holm S. A simple sequentially rejective multiple test procedure. Scand J Stat. 1979;6:65–70. https://www.jstor.org/stable/4615733

62. Wilson EB. Probable inference, the law of succession, and statistical inference. J Am Stat Assoc. 1927;22(158):209–212. 10.1080/01621459.1927.10502953

63. Guo C, Pleiss G, Sun Y, Weinberger KQ. On calibration of modern neural networks. In: Precup D, Teh YW, editors. Proceedings of the 34th International Conference on Machine Learning. Proc Mach Learn Res. 2017;70:1321–1330. https://proceedings.mlr.press/v70/guo17a.html

64. Lee K, Lee K, Lee H, Shin J. A simple unified framework for detecting out-of-distribution samples and adversarial attacks. In: Bengio S, Wallach H, Larochelle H, Grauman K, Cesa-Bianchi N, Garnett R, editors. Advances in Neural Information Processing Systems 31. Red Hook (NY): Curran Associates; 2018. 10.48550/arXiv.1807.03888

65. [dataset] Noor DH, Alam MT. Supporting data for homology-aware benchmarking of protein language models for plant lectin classification. Version 1.0.3. Zenodo; 2026. 10.5281/zenodo.24699903

66. Berman HM, Westbrook J, Feng Z, Gilliland G, Bhat TN, Weissig H, et al. The Protein Data Bank. Nucleic Acids Res. 2000;28(1):235–242. 10.1093/nar/28.1.235

67. Noor DH. MDAnalysis 2.11.0 trajectory analysis container image (version 2.11.0-r1) [software]. Zenodo. 2026. 10.5281/zenodo.24628522

68. Noor DH. MMseqs2, MAFFT, IQ-TREE 2 and HMMER 3 container image (version 1.0-hmmer-r1) [software]. Zenodo. 2026. 10.5281/zenodo.24628087

69. Noor DH. ESM-2 protein language model, CUDA 12.8 container image (version 2-cuda12.8-r1) [software]. Zenodo. 2026. 10.5281/zenodo.24628467

70. Noor DH. Foldseek release 10 (AVX2) container image (version 10-avx2-r1) [software]. Zenodo. 2026. 10.5281/zenodo.24627992

71. Noor DH. PLIP 3.0.1 interaction profiler container image (version 3.0.1-r1) [software]. Zenodo. 2026. 10.5281/zenodo.24628531

72. Su J, Han C, Zhou Y, Shan J, Zhou X, Yuan F. SaProt: protein language modeling with structure-aware vocabulary. In: International Conference on Learning Representations (ICLR 2024); bioRxiv [Preprint]. 2023. 10.1101/2023.10.01.560349

73. Noor DH, Alam MT. Research code for homology-aware benchmarking of protein language models for plant lectin classification. Version 1.0.3 [software]. Zenodo; 2026. 10.5281/zenodo.24699904

