## Supplementary_material for "Homology-aware benchmarking of protein language models for plant lectin classification reveals a receptor-kinase clade-absence effect"

Supplementary material. Supplementary information for: Homology-aware benchmarking of protein language models for plant lectin classification

Dilwar Hossain Noor, Mohammad Taufiq Alam

Department of Applied Chemistry and Chemical Engineering, University of Rajshahi, Rajshahi-6205, Bangladesh

### Supplementary methods

#### S1. Data curation

Plant lectin records were taken from UniLectin3D (origin "Plant lectins") and from reviewed UniProtKB Viridiplantae entries (release of November 2026). Records were kept if the sequence had 40 to 3000 residues and contained only the 20 standard amino acids. Identical sequences were merged, giving 411 full-length sequences and 569 isolated lectin domains. Each record carries a fold, class and family label from the UniLectin classification and an evidence tier (136 experimental, 275 curated). The adequacy floor was at least 20 sequences and at least 5 clusters at 30% identity; four families meet it when clusters are counted with greedy MMseqs2 clustering (Table S1), and legume L-type, with four clusters, falls under it when clusters are counted with the single-linkage definition used for the splits (Table S15). The 611 decoys are length- and taxon-matched Viridiplantae proteins without a lectin annotation, including arcelins, alpha-amylase inhibitors and lectin receptor kinase regions; 183 of them were held out for the decoy-rejection test.

#### S2. Split construction and leakage audit

Single-linkage connected components were built over all-against-all MMseqs2 hits (identity at least 30%, coverage at least 0.8 on both sequences) and whole components were assigned to training, validation and test, stratified by family. Ten seeds (42 to 51) were used. Sensitivity splits used 40% and 50% identity, and a random split was the comparator. For every one of the 70 split files, a recomputing test finds no cross-split hit at or above the threshold and no cluster shared across splits. Domain-level designs and their leakage measures are in Tables S2 and S3.

#### S3. Model and baseline details

Frozen embeddings are the mean over residues of the last hidden layer (ESM-2 650M: layer 33), standardised, with a multinomial logistic regression (balanced class weights, C in {0.01, 0.1, 1, 10} chosen on validation Macro-F1). Sequences longer than 1022 residues (1000 for ProtT5-XL and Ankh-base) were embedded in overlapping windows with a stride of half the window and the window embeddings averaged. LoRA fine-tuning used rank 8, alpha 16, early stopping on validation Macro-F1, three seeds on the full-length split and five seeds on the domain splits. HMMER3 profiles were built per family from MAFFT alignments of training sequences only; a hit was accepted below an E-value threshold chosen on validation data. MMseqs2 1-NN assigns the label of the best hit, and iterative MMseqs2 uses three profile iterations. Foldseek 3Di nearest neighbour uses AlphaFold models of the sequences. Table S5 gives the extended language-model panel.

#### S4. Receptor-kinase analyses

Kinase domains were found with hmmsearch (gathering cutoffs) against Pfam PF00069 and PF07714 and lectin domains against PF00139 (legume lectin) and PF01453 (GNA lectin). The lectin region of a receptor kinase is the best-scoring lectin domain; the kinase region spans the first to the last kinase domain hit. Intervention inputs were built by editing the test sequence only: lectin region only; kinase region deleted; lectin region deleted; an equal-length random region outside the lectin region deleted (kinase-deletion control); an equal-length random region outside the kinase region deleted (lectin-deletion control), three draws each; and residues of one region shuffled with length and composition kept, three shuffles each. Externally sourced clusters came from UniProt unreviewed Viridiplantae records with a lectin domain before a kinase domain, clustered at 30% identity and 0.8 coverage; representatives at least 90% identical to a benchmark sequence were removed. Table S13 lists UniProt topology for the 109 kinase-containing benchmark sequences, and Additional files 4 and 5 hold the architecture table and the clade-ablation predictions.

#### S5. Computing environment

Analyses ran in the version-pinned container images of Table S14 (image digests and version DOIs), on a workstation with one NVIDIA GeForce RTX 3060 GPU (12 GB) and 32 GB of RAM.

#### S6. Reproduction

Clone the code repository, extract the Zenodo archive into its root and run the stage scripts in the order given in docs/reproduction_guide.md inside the container images named there. Checksums of the archive files are in SHA256SUMS.txt.

#### S7. DOME reporting summary

| **Item** | **Summary** |
| --- | --- |
| Data | 411 deduplicated plant lectin sequences, 569 domains and 611 decoys; splits by single-linkage clusters at 30% identity with ten seeds; no cross-split hit above threshold in 70 split files; sources and accessions in Supplementary Data 1. |
| Optimisation | Probe regularisation, HMMER3 E-value threshold and LoRA early stopping were chosen on validation data only; the test clusters were never used for tuning. |
| Model | Frozen language-model embeddings with a logistic-regression probe, nine alternative methods and LoRA fine-tuning; trained models and code are in the archives. |
| Evaluation | Macro-F1 with pooled held-out predictions, 2000-resample cluster bootstrap, Holm correction, ±0.02 margin, coverage-matched abstention analysis, calibration, open-set rejection, external atlas and structural checks. |

### Supplementary figures

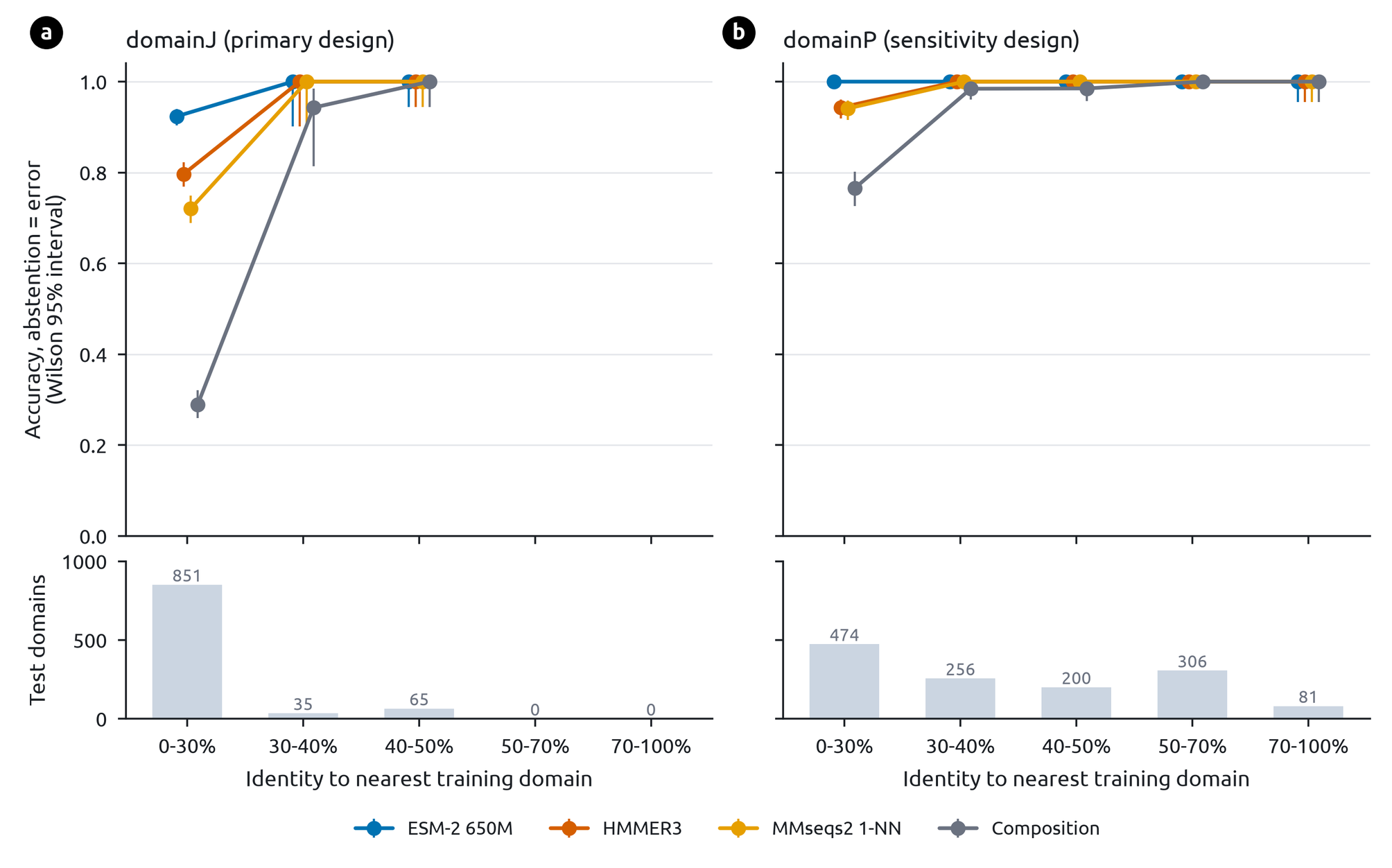

**Fig. S1.** Accuracy by identity to the nearest training domain. Abstentions count as errors; bars are Wilson 95% intervals. The lower panels give the number of test domains in each bin, which is why the domainJ curves are informative only in the first bin.

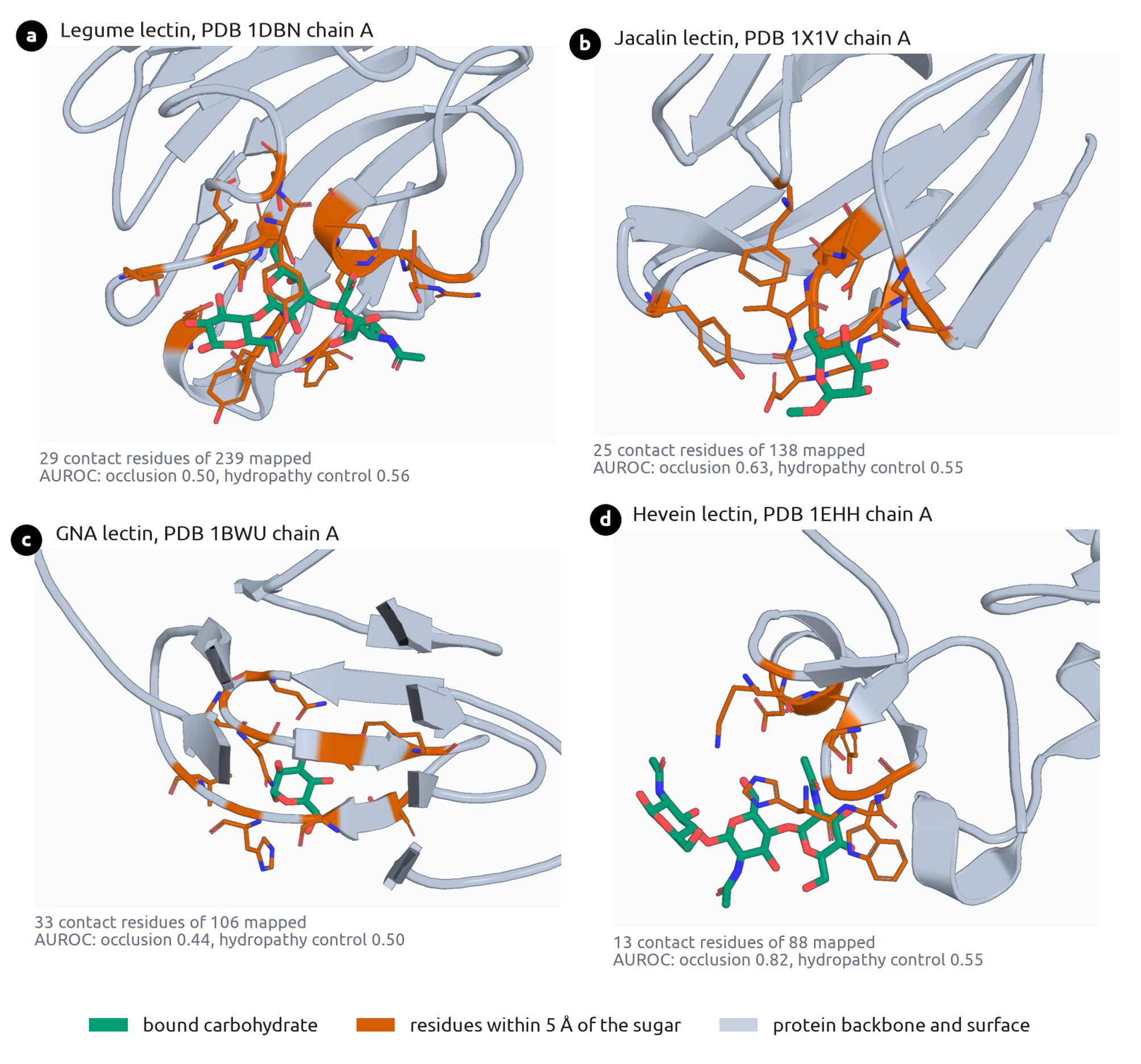

**Fig. S2.** Carbohydrate-binding sites of four lectin families. Ray-traced renders of one sugar-bound structure per family (legume 1DBN chain A, jacalin-related 1X1V chain A, GNA-like 1BWU chain A, hevein 1EHH chain A), each the structure with the most contact residues among those used in Fig. 11. Green, bound carbohydrate; orange, residues with a heavy atom within 5 Å of the sugar, the definition used for the AUROC; grey, protein backbone. The structures illustrate the contact definition and are not a result.

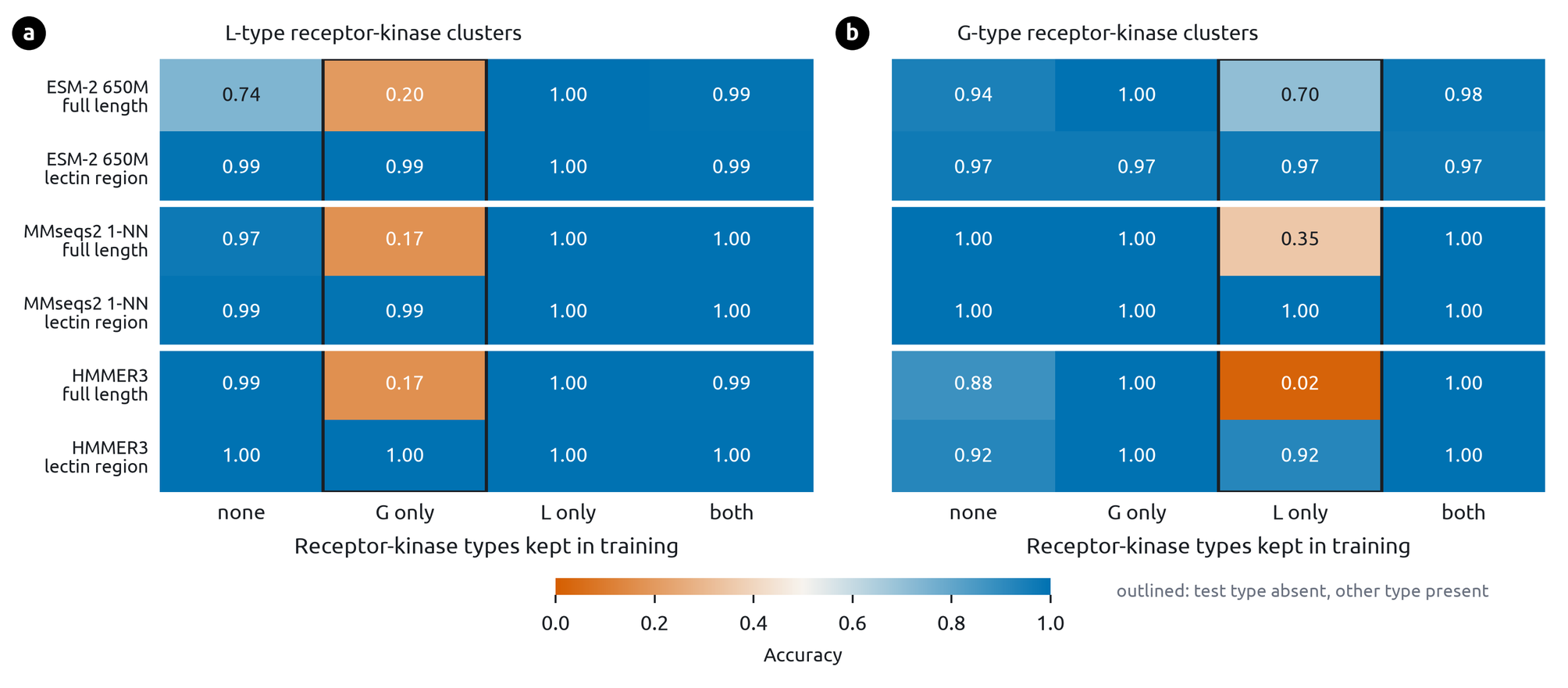

**Fig. S3.** Accuracy for every training composition, method and input. Accuracy on externally sourced L-type (a) and G-type (b) receptor-kinase clusters for the four training compositions (columns), the three methods and the two inputs (rows); the same values as in Fig. 9. Outlined cells: the test type is absent from training and the other type is present.

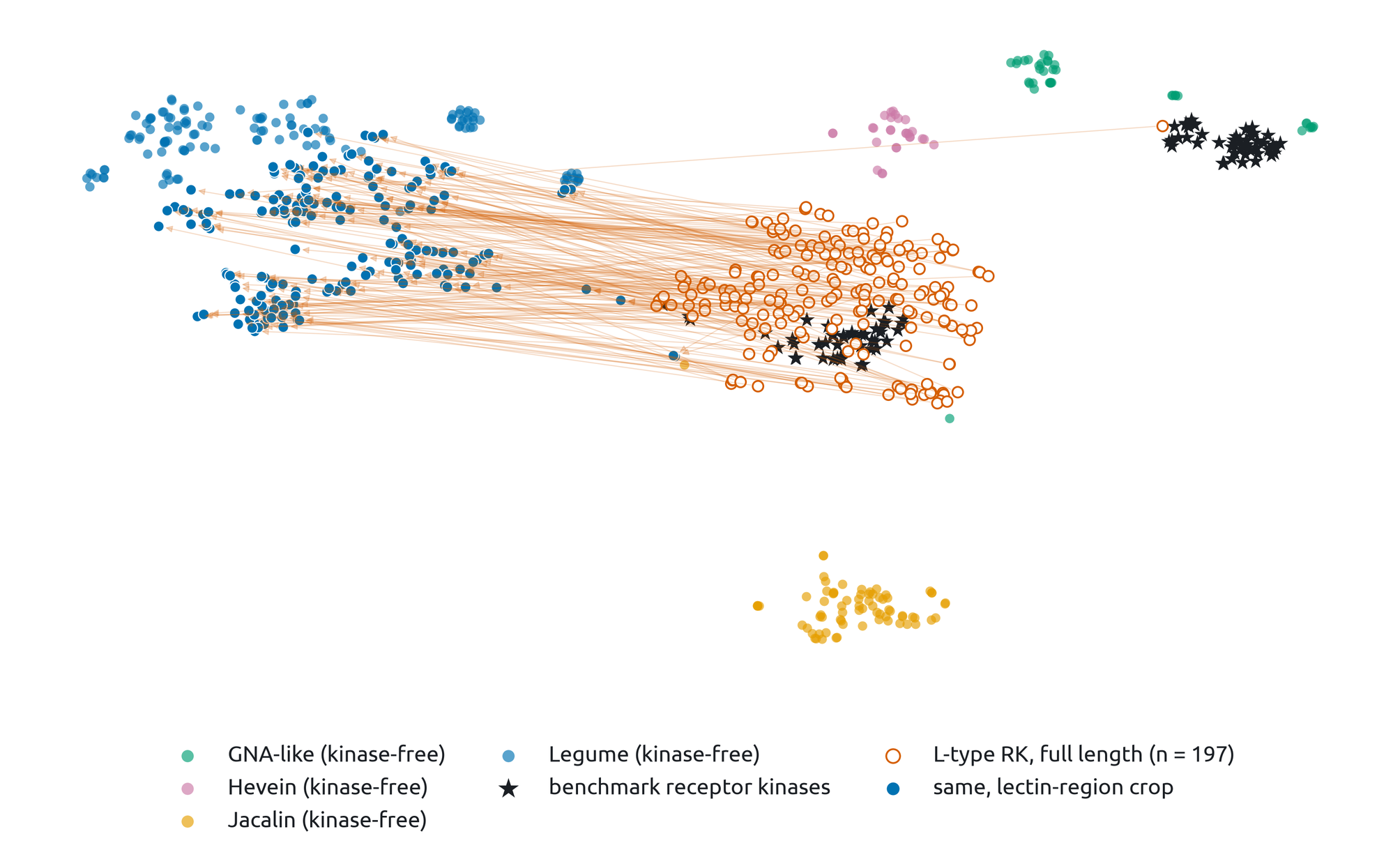

**Fig. S4.** Embedding map of the external L-type receptor-kinase clusters. Descriptive t-SNE (perplexity 30, random seed 0) of 50 principal components of standardised ESM-2 650M embeddings: kinase-free benchmark sequences by family, benchmark receptor kinases (stars), and each L-type receptor-kinase cluster with both inputs as the full-length sequence (open circle) with an arrow to its lectin-region crop (filled). Distances between points are not interpreted.

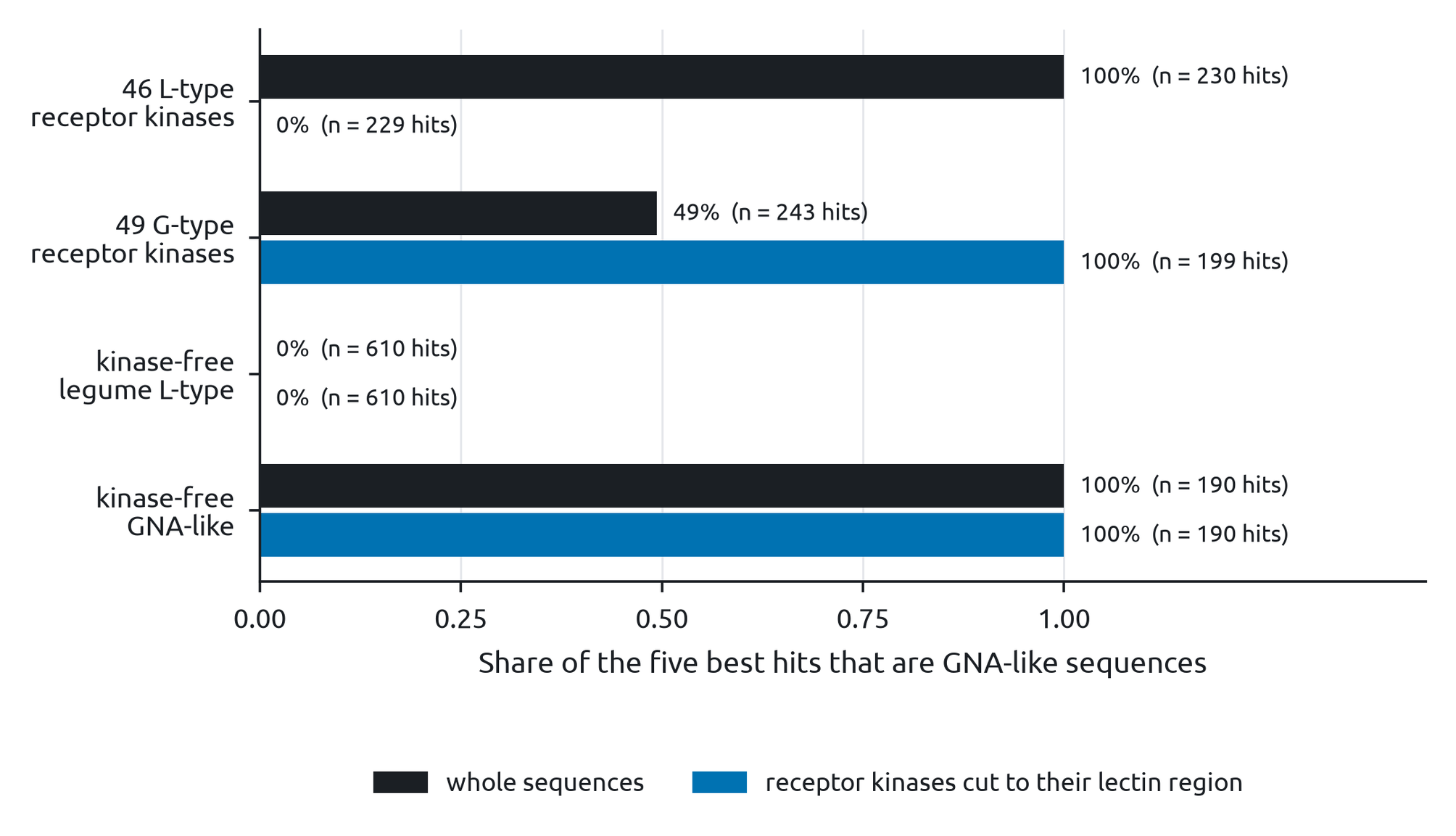

**Fig. S5.** Targets of the best sequence-similarity hits. Share of the five best MMseqs2 hits (E-value at most 1e-5, identity at least 30%, any coverage) that are GNA-like sequences, for whole sequences and for receptor kinases cut to their lectin region. Hits of a receptor kinase to members of its own receptor-kinase cluster are not counted.

### Supplementary tables

**Table S1.** Dataset summary by label level, family and number of greedy MMseqs2 clusters at 30% identity. The family labels PP2 and Phloem protein 2 (PP2) name the same Pfam family (PF14299) in two labelling schemes; they are shown as analysed and are merged in Supplementary Data 1.

| **Hierarchy level** | **Label** | **Sequences after deduplication** | **Clusters at 30%** | **Meets adequacy floor** |
| --- | --- | --- | --- | --- |
| Lectin family | Amaranthin | 1 | 1 | No |
| Lectin family | C-type lectin | 1 | 1 | No |
| Lectin family | CrCVNH | 1 | 1 | No |
| Lectin family | GNA-like (monocot) | 87 | 10 | Yes |
| Lectin family | Ginkbilobin-2 | 1 | 1 | No |
| Lectin family | Hevein / chitin-binding | 28 | 13 | Yes |
| Lectin family | Jacalin-related | 73 | 18 | Yes |
| Lectin family | Legume lectin (L-type) | 168 | 7 | Yes |
| Lectin family | LysM | 5 | 2 | No |
| Lectin family | Malectin | 12 | 3 | No |
| Lectin family | Nictaba | 1 | 1 | No |
| Lectin family | PP2 | 1 | 1 | No |
| Lectin family | Phloem protein 2 (PP2) | 8 | 4 | No |
| Lectin family | Ricin-B | 22 | 2 | No |
| Lectin family | RobpsCRA | 1 | 1 | No |
| Lectin family | TCLL | 1 | 1 | No |

**Table S2.** Cluster structure of the domain-level grouping rules.

| **Split design** | **Family** | **Domains** | **Clusters** | **Largest cluster (domains)** | **Largest-cluster fraction** |
| --- | --- | --- | --- | --- | --- |
| 30% with union (strict) | GNA-like (monocot) | 98 | 5 | 59 | 0.602 |
| 30% with union (strict) | Hevein / chitin-binding | 57 | 3 | 55 | 0.9649 |
| 30% with union (strict) | Jacalin-related | 155 | 3 | 153 | 0.9871 |
| 30% with union (strict) | Legume lectin (L-type) | 179 | 3 | 138 | 0.7709 |
| 30% without union | GNA-like (monocot) | 98 | 6 | 57 | 0.5816 |
| 30% without union | Hevein / chitin-binding | 57 | 3 | 55 | 0.9649 |
| 30% without union | Jacalin-related | 155 | 5 | 151 | 0.9742 |
| 30% without union | Legume lectin (L-type) | 179 | 4 | 138 | 0.7709 |
| domainP (protein groups) | GNA-like (monocot) | 98 | 6 | 51 | 0.5204 |
| domainP (protein groups) | Hevein / chitin-binding | 57 | 13 | 19 | 0.3333 |
| domainP (protein groups) | Jacalin-related | 155 | 14 | 99 | 0.6387 |
| domainP (protein groups) | Legume lectin (L-type) | 179 | 4 | 92 | 0.514 |
| domainJ (jacalin 50%, others 30%) | GNA-like (monocot) | 98 | 5 | 59 | 0.602 |
| domainJ (jacalin 50%, others 30%) | Hevein / chitin-binding | 57 | 3 | 55 | 0.9649 |
| domainJ (jacalin 50%, others 30%) | Jacalin-related | 155 | 16 | 112 | 0.7226 |
| domainJ (jacalin 50%, others 30%) | Legume lectin (L-type) | 179 | 3 | 138 | 0.7709 |
| 40% with union | GNA-like (monocot) | 98 | 12 | 42 | 0.4286 |
| 40% with union | Hevein / chitin-binding | 57 | 3 | 55 | 0.9649 |
| 40% with union | Jacalin-related | 155 | 5 | 148 | 0.9548 |
| 40% with union | Legume lectin (L-type) | 179 | 7 | 86 | 0.4804 |

**Table S3.** Leakage of the domain-level designs per seed.

| **Split design** | **Seed** | **Training records** | **Test records** | **Test clusters** | **Test domains at least 30% identical to training** | **Fraction of test domains at least 30% identical** | **Maximum identity to training (%)** |
| --- | --- | --- | --- | --- | --- | --- | --- |
| domainP | 42 | 205 | 226 | 8 | 214 | 0.9469 | 93.1 |
| domainP | 43 | 259 | 90 | 8 | 42 | 0.4667 | 95.3 |
| domainP | 44 | 257 | 151 | 8 | 115 | 0.7616 | 98.8 |
| domainP | 45 | 198 | 166 | 8 | 131 | 0.7892 | 95.3 |
| domainP | 46 | 346 | 80 | 8 | 47 | 0.5875 | 87.5 |
| domainP | 47 | 350 | 53 | 8 | 22 | 0.4151 | 95.3 |
| domainP | 48 | 250 | 158 | 8 | 12 | 0.0759 | 88.0 |
| domainP | 49 | 185 | 225 | 8 | 127 | 0.5644 | 93.1 |
| domainP | 50 | 242 | 82 | 8 | 51 | 0.622 | 98.8 |
| domainP | 51 | 324 | 86 | 8 | 82 | 0.9535 | 98.8 |
| domainJ | 42 | 233 | 155 | 6 | 13 | 0.0839 | 43.8 |
| domainJ | 43 | 208 | 94 | 6 | 6 | 0.0638 | 42.8 |
| domainJ | 44 | 368 | 29 | 6 | 15 | 0.5172 | 49.6 |
| domainJ | 45 | 203 | 186 | 6 | 12 | 0.0645 | 48.5 |
| domainJ | 46 | 207 | 27 | 6 | 13 | 0.4815 | 48.5 |
| domainJ | 47 | 219 | 68 | 6 | 3 | 0.0441 | 42.1 |
| domainJ | 48 | 201 | 104 | 6 | 14 | 0.1346 | 49.6 |
| domainJ | 49 | 209 | 100 | 6 | 11 | 0.11 | 45.3 |
| domainJ | 50 | 229 | 44 | 6 | 10 | 0.2273 | 45.3 |
| domainJ | 51 | 207 | 144 | 6 | 3 | 0.0208 | 45.0 |

**Table S4.** Label hierarchy under the equal open-set rule.

| **Level** | **Method** | **Held-out predictions** | **Macro-F1** | **95% CI lower** | **95% CI upper** |
| --- | --- | --- | --- | --- | --- |
| Lectin fold | ESM-2 650M (plain) | 950 | 0.706 | 0.5644 | 0.8865 |
| Lectin fold | ESM-2 650M (open rule) | 950 | 0.699 | 0.5549 | 0.8727 |
| Lectin fold | MMseqs2 1-NN (open rule) | 950 | 0.7503 | 0.5581 | 0.8825 |
| Lectin fold | HMMER3 (open rule) | 950 | 0.7138 | 0.5503 | 0.8455 |
| Lectin class | ESM-2 650M (plain) | 819 | 0.6344 | 0.4802 | 0.9377 |
| Lectin class | ESM-2 650M (open rule) | 819 | 0.6289 | 0.481 | 0.8723 |
| Lectin class | MMseqs2 1-NN (open rule) | 819 | 0.8665 | 0.6218 | 0.9936 |
| Lectin class | HMMER3 (open rule) | 819 | 0.8645 | 0.6254 | 0.9927 |
| Lectin family | ESM-2 650M (plain) | 967 | 0.6869 | 0.5217 | 0.9203 |
| Lectin family | ESM-2 650M (open rule) | 967 | 0.6795 | 0.5194 | 0.9185 |
| Lectin family | MMseqs2 1-NN (open rule) | 967 | 0.8518 | 0.6138 | 0.9972 |
| Lectin family | HMMER3 (open rule) | 967 | 0.9097 | 0.6992 | 1.0 |

**Table S5.** Extended language-model panel against ESM-2 650M.

| **Model** | **Regime** | **Macro-F1** | **Difference** | **95% CI** | **Verdict** |
| --- | --- | --- | --- | --- | --- |
| ESM-2 3B | Full-length, 30% | 0.891 | +0.002 | 0.000 to 0.005 | Equivalent within ±0.02 |
| ESM-2 3B | domainJ | 0.958 | -0.054 | -0.265 to 0.024 | Inconclusive |
| Ankh-base | Full-length, 30% | 0.801 | +0.092 | 0.027 to 0.231 | ESM-2 650M higher |
| Ankh-base | domainJ | 0.499 | +0.405 | 0.009 to 0.580 | ESM-2 650M higher |

**Table S6.** Reference atlas outcomes by identity to the benchmark data, all levels.

| **Level** | **Atlas group** | **Identity to benchmark** | **Outcome** | **Count** |
| --- | --- | --- | --- | --- |
| Lectin class | Hevein/Chitin-binding | 30-90% | Abstained | 1 |
| Lectin class | Hevein/Chitin-binding | 30-90% | Correct | 131 |
| Lectin class | Hevein/Chitin-binding | <30% | Abstained | 1 |
| Lectin class | Hevein/Chitin-binding | <30% | Correct | 1 |
| Lectin class | Hevein/Chitin-binding | >=90% | Correct | 21 |
| Lectin class | Jacalin-related | <30% | Abstained | 52 |
| Lectin class | Jacalin-related | <30% | Assigned to residual class | 11 |
| Lectin class | Jacalin-related | <30% | Correct | 23 |
| Lectin class | Jacalin-related | >=90% | Correct | 69 |
| Lectin class | Legume L-type | 30-90% | Correct | 1 |
| Lectin class | Legume L-type | <30% | Abstained | 39 |
| Lectin class | Legume L-type | >=90% | Correct | 115 |
| Lectin class | Monocot GNA-like | >=90% | Correct | 33 |
| Lectin class | Other plant lectin | 30-90% | Abstained | 2 |
| Lectin class | Other plant lectin | 30-90% | Assigned to residual class | 2 |
| Lectin class | Other plant lectin | 30-90% | Wrong label | 1 |
| Lectin class | Other plant lectin | <30% | Abstained | 47 |
| Lectin class | Other plant lectin | <30% | Assigned to residual class | 1 |
| Lectin class | Other plant lectin | <30% | Wrong label | 1 |
| Lectin class | Other plant lectin | >=90% | Assigned to residual class | 13 |
| Lectin class | Ricin-B | 30-90% | Abstained | 1 |
| Lectin class | Ricin-B | 30-90% | Correct | 81 |
| Lectin class | Ricin-B | <30% | Abstained | 35 |
| Lectin class | Ricin-B | <30% | Correct | 9 |
| Lectin class | Ricin-B | >=90% | Correct | 29 |
| Lectin family | Hevein/Chitin-binding | 30-90% | Abstained | 1 |
| Lectin family | Hevein/Chitin-binding | 30-90% | Correct | 131 |
| Lectin family | Hevein/Chitin-binding | <30% | Abstained | 1 |
| Lectin family | Hevein/Chitin-binding | <30% | Correct | 1 |
| Lectin family | Hevein/Chitin-binding | >=90% | Correct | 21 |
| Lectin family | Jacalin-related | <30% | Abstained | 52 |
| Lectin family | Jacalin-related | <30% | Assigned to residual class | 11 |
| Lectin family | Jacalin-related | <30% | Correct | 23 |
| Lectin family | Jacalin-related | >=90% | Correct | 69 |
| Lectin family | Legume L-type | 30-90% | Correct | 1 |
| Lectin family | Legume L-type | <30% | Abstained | 39 |
| Lectin family | Legume L-type | >=90% | Correct | 115 |
| Lectin family | Monocot GNA-like | >=90% | Correct | 33 |
| Lectin family | Other plant lectin | 30-90% | Abstained | 2 |
| Lectin family | Other plant lectin | 30-90% | Assigned to residual class | 2 |
| Lectin family | Other plant lectin | 30-90% | Wrong label | 1 |
| Lectin family | Other plant lectin | <30% | Abstained | 47 |
| Lectin family | Other plant lectin | <30% | Assigned to residual class | 1 |
| Lectin family | Other plant lectin | <30% | Wrong label | 1 |
| Lectin family | Other plant lectin | >=90% | Assigned to residual class | 13 |
| Lectin family | Ricin-B | 30-90% | Abstained | 1 |
| Lectin family | Ricin-B | 30-90% | Correct | 81 |
| Lectin family | Ricin-B | <30% | Abstained | 35 |
| Lectin family | Ricin-B | <30% | Correct | 9 |
| Lectin family | Ricin-B | >=90% | Correct | 29 |
| Lectin fold | Hevein/Chitin-binding | 30-90% | Abstained | 1 |
| Lectin fold | Hevein/Chitin-binding | 30-90% | Correct | 131 |
| Lectin fold | Hevein/Chitin-binding | <30% | Abstained | 1 |
| Lectin fold | Hevein/Chitin-binding | <30% | Correct | 1 |
| Lectin fold | Hevein/Chitin-binding | >=90% | Correct | 21 |
| Lectin fold | Jacalin-related | <30% | Abstained | 50 |
| Lectin fold | Jacalin-related | <30% | Assigned to residual class | 11 |
| Lectin fold | Jacalin-related | <30% | Correct | 25 |
| Lectin fold | Jacalin-related | >=90% | Correct | 69 |
| Lectin fold | Legume L-type | 30-90% | Correct | 1 |
| Lectin fold | Legume L-type | <30% | Abstained | 39 |
| Lectin fold | Legume L-type | >=90% | Correct | 115 |
| Lectin fold | Monocot GNA-like | >=90% | Correct | 33 |
| Lectin fold | Other plant lectin | 30-90% | Abstained | 1 |
| Lectin fold | Other plant lectin | 30-90% | Assigned to residual class | 3 |
| Lectin fold | Other plant lectin | 30-90% | Wrong label | 1 |
| Lectin fold | Other plant lectin | <30% | Abstained | 47 |
| Lectin fold | Other plant lectin | <30% | Assigned to residual class | 1 |
| Lectin fold | Other plant lectin | <30% | Wrong label | 1 |
| Lectin fold | Other plant lectin | >=90% | Assigned to residual class | 12 |
| Lectin fold | Other plant lectin | >=90% | Wrong label | 1 |
| Lectin fold | Ricin-B | 30-90% | Abstained | 1 |
| Lectin fold | Ricin-B | 30-90% | Correct | 81 |
| Lectin fold | Ricin-B | <30% | Abstained | 35 |
| Lectin fold | Ricin-B | <30% | Correct | 9 |
| Lectin fold | Ricin-B | >=90% | Correct | 29 |

**Table S7.** Clade-ablation accuracy with Wilson intervals, all arms and inputs.

| **Training set** | **Receptor-kinase type** | **Method** | **Input** | **Clusters** | **Accuracy** | **95% CI lower** | **95% CI upper** | **Share of calls to the other RK family** | **Abstentions** |
| --- | --- | --- | --- | --- | --- | --- | --- | --- | --- |
| No receptor kinases | L-type | ESM-2 650M | Full length | 197 | 0.741 | 0.676 | 0.797 | 0.005 | 0 |
| No receptor kinases | L-type | ESM-2 650M | Lectin region | 213 | 0.991 | 0.966 | 0.997 | 0.0 | 0 |
| No receptor kinases | L-type | MMseqs2 1-NN | Full length | 197 | 0.97 | 0.935 | 0.986 | 0.005 | 5 |
| No receptor kinases | L-type | MMseqs2 1-NN | Lectin region | 213 | 0.991 | 0.966 | 0.997 | 0.0 | 2 |
| No receptor kinases | L-type | HMMER3 | Full length | 197 | 0.995 | 0.972 | 0.999 | 0.0 | 1 |
| No receptor kinases | L-type | HMMER3 | Lectin region | 213 | 1.0 | 0.982 | 1 | 0.0 | 0 |
| No receptor kinases | G-type | ESM-2 650M | Full length | 139 | 0.942 | 0.891 | 0.971 | 0.0 | 0 |
| No receptor kinases | G-type | ESM-2 650M | Lectin region | 177 | 0.966 | 0.928 | 0.984 | 0.006 | 0 |
| No receptor kinases | G-type | MMseqs2 1-NN | Full length | 139 | 1.0 | 0.973 | 1 | 0.0 | 0 |
| No receptor kinases | G-type | MMseqs2 1-NN | Lectin region | 177 | 1.0 | 0.979 | 1 | 0.0 | 0 |
| No receptor kinases | G-type | HMMER3 | Full length | 139 | 0.878 | 0.813 | 0.922 | 0.0 | 17 |
| No receptor kinases | G-type | HMMER3 | Lectin region | 177 | 0.921 | 0.872 | 0.952 | 0.0 | 14 |
| G-type only | L-type | ESM-2 650M | Full length | 197 | 0.203 | 0.153 | 0.265 | 0.787 | 0 |
| G-type only | L-type | ESM-2 650M | Lectin region | 213 | 0.995 | 0.974 | 0.999 | 0.005 | 0 |
| G-type only | L-type | MMseqs2 1-NN | Full length | 197 | 0.173 | 0.126 | 0.231 | 0.827 | 0 |
| G-type only | L-type | MMseqs2 1-NN | Lectin region | 213 | 0.991 | 0.966 | 0.997 | 0.0 | 2 |
| G-type only | L-type | HMMER3 | Full length | 197 | 0.168 | 0.122 | 0.226 | 0.832 | 0 |
| G-type only | L-type | HMMER3 | Lectin region | 213 | 1.0 | 0.982 | 1 | 0.0 | 0 |
| G-type only | G-type | ESM-2 650M | Full length | 139 | 1.0 | 0.973 | 1 | 0.0 | 0 |
| G-type only | G-type | ESM-2 650M | Lectin region | 177 | 0.966 | 0.928 | 0.984 | 0.006 | 0 |
| G-type only | G-type | MMseqs2 1-NN | Full length | 139 | 1.0 | 0.973 | 1 | 0.0 | 0 |
| G-type only | G-type | MMseqs2 1-NN | Lectin region | 177 | 1.0 | 0.979 | 1 | 0.0 | 0 |
| G-type only | G-type | HMMER3 | Full length | 139 | 1.0 | 0.973 | 1 | 0.0 | 0 |
| G-type only | G-type | HMMER3 | Lectin region | 177 | 1.0 | 0.979 | 1 | 0.0 | 0 |
| L-type only | L-type | ESM-2 650M | Full length | 197 | 1.0 | 0.981 | 1 | 0.0 | 0 |
| L-type only | L-type | ESM-2 650M | Lectin region | 213 | 1.0 | 0.982 | 1 | 0.0 | 0 |
| L-type only | L-type | MMseqs2 1-NN | Full length | 197 | 1.0 | 0.981 | 1 | 0.0 | 0 |
| L-type only | L-type | MMseqs2 1-NN | Lectin region | 213 | 1.0 | 0.982 | 1 | 0.0 | 0 |
| L-type only | L-type | HMMER3 | Full length | 197 | 1.0 | 0.981 | 1 | 0.0 | 0 |
| L-type only | L-type | HMMER3 | Lectin region | 213 | 1.0 | 0.982 | 1 | 0.0 | 0 |
| L-type only | G-type | ESM-2 650M | Full length | 139 | 0.705 | 0.625 | 0.775 | 0.288 | 0 |
| L-type only | G-type | ESM-2 650M | Lectin region | 177 | 0.966 | 0.928 | 0.984 | 0.006 | 0 |
| L-type only | G-type | MMseqs2 1-NN | Full length | 139 | 0.353 | 0.278 | 0.435 | 0.647 | 0 |
| L-type only | G-type | MMseqs2 1-NN | Lectin region | 177 | 1.0 | 0.979 | 1 | 0.0 | 0 |
| L-type only | G-type | HMMER3 | Full length | 139 | 0.022 | 0.007 | 0.062 | 0.978 | 0 |
| L-type only | G-type | HMMER3 | Lectin region | 177 | 0.921 | 0.872 | 0.952 | 0.0 | 14 |
| Both types | L-type | ESM-2 650M | Full length | 197 | 0.99 | 0.964 | 0.997 | 0.005 | 0 |
| Both types | L-type | ESM-2 650M | Lectin region | 213 | 0.995 | 0.974 | 0.999 | 0.005 | 0 |
| Both types | L-type | MMseqs2 1-NN | Full length | 197 | 1.0 | 0.981 | 1 | 0.0 | 0 |
| Both types | L-type | MMseqs2 1-NN | Lectin region | 213 | 1.0 | 0.982 | 1 | 0.0 | 0 |
| Both types | L-type | HMMER3 | Full length | 197 | 0.995 | 0.972 | 0.999 | 0.005 | 0 |
| Both types | L-type | HMMER3 | Lectin region | 213 | 1.0 | 0.982 | 1 | 0.0 | 0 |
| Both types | G-type | ESM-2 650M | Full length | 139 | 0.978 | 0.938 | 0.993 | 0.022 | 0 |
| Both types | G-type | ESM-2 650M | Lectin region | 177 | 0.966 | 0.928 | 0.984 | 0.006 | 0 |
| Both types | G-type | MMseqs2 1-NN | Full length | 139 | 1.0 | 0.973 | 1 | 0.0 | 0 |
| Both types | G-type | MMseqs2 1-NN | Lectin region | 177 | 1.0 | 0.979 | 1 | 0.0 | 0 |
| Both types | G-type | HMMER3 | Full length | 139 | 1.0 | 0.973 | 1 | 0.0 | 0 |
| Both types | G-type | HMMER3 | Lectin region | 177 | 1.0 | 0.979 | 1 | 0.0 | 0 |

**Table S8.** Replication with both receptor-kinase types in training.

| **Type** | **Identity to benchmark** | **Arm** | **Full-length n** | **Full-length accuracy** | **Lectin-region n** | **Lectin-region accuracy** |
| --- | --- | --- | --- | --- | --- | --- |
| L-type | all | ESM-2 650M | 197 | 0.99 | 213 | 0.99 |
| L-type | all | MMseqs2 1-NN | 197 | 1.00 | 213 | 1.00 |
| L-type | all | HMMER3 | 197 | 0.99 | 213 | 1.00 |
| L-type | <30% | ESM-2 650M | 105 | 0.98 | 121 | 1.00 |
| L-type | <30% | MMseqs2 1-NN | 105 | 1.00 | 121 | 1.00 |
| L-type | <30% | HMMER3 | 105 | 0.99 | 121 | 1.00 |
| L-type | 30-90% | ESM-2 650M | 92 | 1.00 | 92 | 0.99 |
| L-type | 30-90% | MMseqs2 1-NN | 92 | 1.00 | 92 | 1.00 |
| L-type | 30-90% | HMMER3 | 92 | 1.00 | 92 | 1.00 |
| G-type | all | ESM-2 650M | 139 | 0.98 | 177 | 0.97 |
| G-type | all | MMseqs2 1-NN | 139 | 1.00 | 177 | 1.00 |
| G-type | all | HMMER3 | 139 | 1.00 | 177 | 1.00 |
| G-type | <30% | ESM-2 650M | 77 | 0.99 | 114 | 0.98 |
| G-type | <30% | MMseqs2 1-NN | 77 | 1.00 | 114 | 1.00 |
| G-type | <30% | HMMER3 | 77 | 1.00 | 114 | 1.00 |
| G-type | 30-90% | ESM-2 650M | 62 | 0.97 | 63 | 0.94 |
| G-type | 30-90% | MMseqs2 1-NN | 62 | 1.00 | 63 | 1.00 |
| G-type | 30-90% | HMMER3 | 62 | 1.00 | 63 | 1.00 |

**Table S9.** Sensitivity to the clustering threshold.

| **Clustering threshold** | **Comparison** | **Other coverage** | **Paired predictions** | **Clusters** | **Macro-F1 first method** | **Macro-F1 second method** | **Mean difference** | **95% CI lower** | **95% CI upper** | **Bootstrap SE** | **Minimum detectable difference (80% power)** | **Raw P** | **Verdict** | **Holm P** |
| --- | --- | --- | --- | --- | --- | --- | --- | --- | --- | --- | --- | --- | --- | --- |
| 40% identity | ESM-2 650M vs HMMER3 (train-only) | 1.0 | 689 | 52 | 1.0 | 0.9671 | 0.0329 | 0.0 | 0.1585 | 0.0468 | 0.1311 | 0.272 | Inconclusive | 1.0 |
| 40% identity | ESM-2 650M vs MMseqs2 1-NN | 1.0 | 689 | 52 | 1.0 | 1.0 | 0.0 | 0.0 | 0.0 | 0.0 | 0.0 | 1.0 | Equivalent within ±0.02 | 1.0 |
| 40% identity | ESM-2 650M vs AAC+DPC | 1.0 | 689 | 52 | 1.0 | 0.9258 | 0.0742 | 0.0147 | 0.2479 | 0.0627 | 0.1757 | 0.004 | ESM-2 650M higher | 0.032 |
| 40% identity | ESM-2 650M vs ESM-2 35M | 1.0 | 689 | 52 | 1.0 | 0.9988 | 0.0012 | 0.0 | 0.0125 | 0.0077 | 0.0216 | 0.713 | Equivalent within ±0.02 | 1.0 |
| 50% identity | ESM-2 650M vs HMMER3 (train-only) | 1.0 | 545 | 87 | 1.0 | 0.9116 | 0.0884 | 0.0016 | 0.2259 | 0.0685 | 0.1919 | 0.031 | ESM-2 650M higher | 0.186 |
| 50% identity | ESM-2 650M vs MMseqs2 1-NN | 1.0 | 545 | 87 | 1.0 | 1.0 | 0.0 | 0.0 | 0.0 | 0.0 | 0.0 | 1.0 | Equivalent within ±0.02 | 1.0 |
| 50% identity | ESM-2 650M vs AAC+DPC | 1.0 | 545 | 87 | 1.0 | 0.9771 | 0.0229 | 0.0044 | 0.0528 | 0.0127 | 0.0356 | 0.005 | ESM-2 650M higher | 0.035 |
| 50% identity | ESM-2 650M vs ESM-2 35M | 1.0 | 545 | 87 | 1.0 | 0.9085 | 0.0915 | 0.0 | 0.2359 | 0.0686 | 0.192 | 0.092 | Inconclusive | 0.46 |

**Table S10.** LoRA fine-tuning against the frozen probe, per seed.

| **Split design** | **Seed** | **Training records** | **Smallest training class** | **Training counts per class** | **Test records** | **LoRA test Macro-F1** | **Classes predicted by LoRA** | **LoRA collapsed** | **Frozen-probe test Macro-F1** | **Learning rate** |
| --- | --- | --- | --- | --- | --- | --- | --- | --- | --- | --- |
| Domain, strict 30% | 42 | 104 | 1 | [37, 55, 1, 11] | 294 | 0.1909 | 3 | No | 0.5585 | 5e-05 |
| Domain, strict 30% | 43 | 94 | 1 | [62, 1, 1, 30] | 69 | 0.3205 | 2 | Yes | 0.5385 | 5e-05 |
| Domain, strict 30% | 44 | 107 | 1 | [94, 1, 1, 11] | 186 | 0.0166 | 3 | No | 0.3462 | 5e-05 |
| Domain, strict 30% | 45 | 202 | 1 | [62, 1, 1, 138] | 66 | 0.4929 | 2 | Yes | 1.0 | 5e-05 |
| Domain, strict 30% | 46 | 161 | 1 | [94, 55, 1, 11] | 34 | 0.2794 | 3 | No | 0.7459 | 5e-05 |
| domainJ | 42 | 233 | 11 | [37, 55, 130, 11] | 155 | 0.5602 | 4 | No | 0.5422 | 5e-05 |
| domainJ | 43 | 208 | 1 | [62, 1, 134, 11] | 94 | 0.0818 | 2 | Yes | 0.5795 | 5e-05 |
| domainJ | 44 | 368 | 1 | [94, 1, 135, 138] | 29 | 0.4286 | 2 | Yes | 0.6829 | 5e-05 |
| domainJ | 45 | 203 | 1 | [62, 1, 129, 11] | 186 | 0.2767 | 3 | No | 0.5363 | 5e-05 |
| domainJ | 46 | 207 | 28 | [94, 55, 28, 30] | 27 | 0.6757 | 3 | No | 0.6757 | 5e-05 |

**Table S11.** Legume panel audited by architecture.

| **UniProt accession** | **Protein name** | **Group** | **Predicted family** | **Architecture** | **Lectin region** | **Judged on** | **Outcome (architecture audit)** | **Best structural hit (architecture audit)** | **Lexicon family (architecture audit)** | **Outcome (full sequence, extended lexicon)** | **Kinase hit (full sequence)** | **Outcome (first audit)** |
| --- | --- | --- | --- | --- | --- | --- | --- | --- | --- | --- | --- | --- |
| C0HJW7 | Alpha-mannosidase | Candidate | Non-lectin | Lectin only |  | Full sequence | Supported |  |  | Supported |  | Supported |
| A0A0H4LDN8 | chalcone synthase | Control | Non-lectin | Lectin only |  | Full sequence | Supported |  |  | Supported |  | Supported |
| A0A411DXP8 | Ribulose bisphosphate carboxylase large chain | Control | Non-lectin | Lectin only |  | Full sequence | Supported | 1wdd-assembly1_A |  | Supported |  | Supported |
| A0A0H4LHI0 | Flavanone 4-reductase | Control | Non-lectin | Lectin only |  | Full sequence | Supported | 3c1t-assembly2_B |  | Supported |  | Supported |
| A0A0H4LV92 | Translational elongation factor 1 subunit beta | Control | Non-lectin | Lectin only |  | Full sequence | Supported | 1f60-assembly1_B |  | Supported |  | Supported |
| A0A0H4LFH1 | Caprice and triptychon-like enhancer transcript variant X1 | Control | Non-lectin | Lectin only |  | Full sequence | Supported | 7fdo-assembly1_B |  | Supported |  | Supported |
| A0A0H4LDM6 | phenylalanine ammonia-lyase | Control | Non-lectin | Lectin only |  | Full sequence | Supported | 6h2o-assembly1_B |  | Supported |  | Supported |
| A0A0H4LJH1 | Caprice and triptychon-like enhancer transcript variant X2 | Control | Non-lectin | Lectin only |  | Full sequence | Supported | 7fdo-assembly1_B |  | Supported |  | Supported |
| A0A0H4LDN3 | UDP glucose: flavonoid 3-O-glucosyltransferase | Control | Non-lectin | Lectin only |  | Full sequence | Supported | 4whm-assembly1_A |  | Supported |  | Supported |
| A0A0H4LJG7 | Anthocyanidin synthase | Control | Non-lectin | Lectin only |  | Full sequence | Supported | 1gp4-assembly1_A |  | Supported |  | Supported |
| A0A0H4LV87 | Production of anthocyanin pigment 1 | Control | Non-lectin | Lectin only |  | Full sequence | Supported |  |  | Supported |  | Supported |
| A0A0P0LY91 | Glycine-rich protein | Control | Non-lectin | Lectin only |  | Full sequence | Supported |  |  | Supported |  | Supported |
| A0A455P1C2 | Defensin | Control | Hevein / chitin-binding | Lectin only |  | Full sequence | Unresolved | 3psm-assembly1_B |  | Unresolved |  | Unresolved |
| A0AA49QAS8 | TFL | Control | Non-lectin | Lectin only |  | Full sequence | Supported | 1wko-assembly2_B |  | Supported |  | Supported |
| Q75NH4 | Metallothionein-like protein | Control | Non-lectin | Lectin only |  | Full sequence | Supported |  |  | Supported |  | Supported |
| Q75NH5 | Metallothionein-like protein | Control | Non-lectin | Lectin only |  | Full sequence | Supported |  |  | Supported |  | Supported |
| A0A0H4LDP4 | MYB-like 2 protein | Control | Non-lectin | Lectin only |  | Full sequence | Supported | 6kks-assembly1_A |  | Supported |  | Supported |
| A0A0H4LFF8 | Transparent testa glabra 1 | Control | Non-lectin | Lectin only |  | Full sequence | Supported | 6s1r-assembly1_A |  | Supported |  | Supported |
| A0A0H4LHI9 | Caprice | Control | Non-lectin | Lectin only |  | Full sequence | Supported | 7fdo-assembly1_B |  | Supported |  | Supported |
| A0A0M5I674 | Flavonol synthase | Control | Non-lectin | Lectin only |  | Full sequence | Supported | 1gp4-assembly1_A |  | Supported |  | Supported |
| I1NBD7 | Carbohydrate-binding-like fold protein | Candidate | Non-lectin | Lectin only |  | Full sequence | Supported | 9c7v-assembly1_B |  | Supported |  | Supported |
| I1JQT5 | Carbohydrate-binding-like fold protein | Candidate | Non-lectin | Lectin only |  | Full sequence | Supported | 9c7v-assembly1_B |  | Supported |  | Supported |
| I1KK88 | Legume lectin domain-containing protein | Candidate | Legume lectin (L-type) | Lectin only | 33-275 | Full sequence | Supported | 3usu-assembly1_C | Legume lectin (L-type) | Supported |  | Unresolved |
| I1N2R9 | Legume lectin domain-containing protein | Candidate | Legume lectin (L-type) | Lectin only | 33-274 | Full sequence | Supported | 3usu-assembly1_C | Legume lectin (L-type) | Supported |  | Unresolved |
| A0A0R0G341 | Mannose/glucose-specific lectin | Candidate | Jacalin-related | Lectin only | 549-685 | Full sequence | Supported | 4wog-assembly1_D | Jacalin-related | Supported |  | Supported |
| C6ZRW2 | Lectin protein kinase family protein | Candidate | Non-lectin | Kinase-containing |  | Full sequence | Supported | 6cth-assembly1_A |  | Supported | kinase_hit | Supported |
| K7KJQ2 | Legume lectin domain-containing protein | Candidate | Non-lectin | Lectin only |  | Full sequence | Supported |  |  | Supported |  | Supported |
| I1KL69 | Protein kinase domain-containing protein | Candidate | Legume lectin (L-type) | Kinase-containing | 32-282 | Lectin-region crop | Supported | 3usu-assembly1_C | Legume lectin (L-type) | Unresolved | kinase_hit | Unresolved |
| I1KQW6 | non-specific serine/threonine protein kinase | Candidate | Legume lectin (L-type) | Kinase-containing | 53-300 | Lectin-region crop | Supported | 3usu-assembly1_C | Legume lectin (L-type) | Unresolved | kinase_hit | Unresolved |
| K7K423 | non-specific serine/threonine protein kinase | Candidate | Legume lectin (L-type) | Kinase-containing | 37-297 | Lectin-region crop | Supported | 3usu-assembly1_C | Legume lectin (L-type) | Unresolved | kinase_hit | Unresolved |
| I1J6Y3 | non-specific serine/threonine protein kinase | Candidate | Legume lectin (L-type) | Kinase-containing | 27-280 | Lectin-region crop | Supported | 3usu-assembly1_C | Legume lectin (L-type) | Unresolved | kinase_hit | Unresolved |
| I1KQW5 | Protein kinase domain-containing protein | Candidate | Legume lectin (L-type) | Kinase-containing | 40-281 | Lectin-region crop | Supported | 3usu-assembly1_C | Legume lectin (L-type) | Unresolved | kinase_hit | Unresolved |
| I1LIE6 | non-specific serine/threonine protein kinase | Candidate | Legume lectin (L-type) | Kinase-containing | 36-296 | Lectin-region crop | Supported | 3usu-assembly1_C | Legume lectin (L-type) | Unresolved | kinase_hit | Unresolved |
| I1KQW2 | non-specific serine/threonine protein kinase | Candidate | Legume lectin (L-type) | Kinase-containing | 33-279 | Lectin-region crop | Supported | 3usu-assembly1_C | Legume lectin (L-type) | Unresolved | kinase_hit | Unresolved |
| I1KL68 | non-specific serine/threonine protein kinase | Candidate | Legume lectin (L-type) | Kinase-containing | 57-300 | Lectin-region crop | Supported | 3usu-assembly1_C | Legume lectin (L-type) | Unresolved | kinase_hit | Unresolved |
| K7L999 | non-specific serine/threonine protein kinase | Candidate | Legume lectin (L-type) | Kinase-containing | 59-307 | Lectin-region crop | Supported | 3usu-assembly1_C | Legume lectin (L-type) | Unresolved | kinase_hit | Unresolved |
| A0A0R0IPF3 | Protein kinase domain-containing protein | Candidate | Legume lectin (L-type) | Kinase-containing | 32-273 | Lectin-region crop | Supported | 3usu-assembly1_C | Legume lectin (L-type) | Unresolved | kinase_hit | Unresolved |
| A0A0R0II11 | Protein kinase domain-containing protein | Candidate | Legume lectin (L-type) | Kinase-containing | 32-280 | Lectin-region crop | Supported | 3usu-assembly1_C | Legume lectin (L-type) | Unresolved | kinase_hit | Unresolved |
| I1KQW7 | non-specific serine/threonine protein kinase | Candidate | Legume lectin (L-type) | Kinase-containing | 34-276 | Lectin-region crop | Supported | 3usu-assembly1_C | Legume lectin (L-type) | Unresolved | kinase_hit | Unresolved |
| Q000X0 | Arcelin | Candidate | Legume lectin (L-type) | Lectin only | 3-216 | Full sequence | Supported | 3usu-assembly1_C | Legume lectin (L-type) | Supported |  | Unresolved |

**Table S12.** Residue attribution per structure.

| **Record** | **Family** | **PDB entry** | **Chain** | **Cluster** | **Mapped residues** | **Contact residues** | **AUROC (occlusion)** | **AUROC (random)** | **AUROC (hydropathy)** | **Family probability (unmodified)** |
| --- | --- | --- | --- | --- | --- | --- | --- | --- | --- | --- |
| PL_A0A023GPI8 | Legume lectin (L-type) | 4K1Y | B | CL_PL_A0A023GPI8 | 237 | 12 | 0.5681 | 0.5135 | 0.5787 | 0.9998 |
| PL_A0A1D5B395 | Legume lectin (L-type) | 5KXB | C | CL_PL_Q9LK72 | 238 | 19 | 0.3682 | 0.4838 | 0.5963 | 0.9989 |
| PL_A0A1D5B396 | Legume lectin (L-type) | 5KXD | C | CL_PL_Q9LK72 | 238 | 8 | 0.181 | 0.4983 | 0.419 | 0.9989 |
| PL_A0A2D0TC52 | Jacalin-related | 5M6O | A | CL_PL_D9UBI3 | 150 | 12 | 0.4774 | 0.5084 | 0.5586 | 1.0 |
| PL_A2WPN7 | Jacalin-related | 5GVY | A | CL_PL_D9UBI3 | 145 | 10 | 0.3333 | 0.5256 | 0.5404 | 1.0 |
| PL_A5HMM7 | GNA-like (monocot) | 5T20 | B | CL_PL_A5HMM7 | 109 | 18 | 0.2604 | 0.5145 | 0.5226 | 0.9999 |
| PL_B3EWQ9 | Legume lectin (L-type) | 3UJO | A | CL_PL_Q9LK72 | 253 | 11 | 0.5635 | 0.5047 | 0.6621 | 0.9866 |
| PL_C0HJX1 | Legume lectin (L-type) | 5EYX | A | CL_PL_Q9LK72 | 240 | 20 | 0.5386 | 0.5017 | 0.5817 | 0.9974 |
| PL_C0HJY1 | Legume lectin (L-type) | 5F5Q | A | CL_PL_A0A023GPI8 | 237 | 12 | 0.5644 | 0.5135 | 0.5781 | 0.9999 |
| PL_C0HK20 | Legume lectin (L-type) | 9C4I | A | CL_PL_Q9LK72 | 241 | 19 | 0.4955 | 0.5048 | 0.6095 | 0.9969 |
| PL_C0HM45 | GNA-like (monocot) | 1NPL | A | CL_PL_C0HM45 | 109 | 26 | 0.5139 | 0.5313 | 0.5586 | 0.9997 |
| PL_G1EUI6 | Legume lectin (L-type) | 3ZVX | A | CL_PL_Q9LK72 | 242 | 14 | 0.5003 | 0.501 | 0.6454 | 0.9946 |
| PL_O22321 | Jacalin-related | 2BMZ | B | CL_PL_D9UBI3 | 138 | 21 | 0.6372 | 0.4594 | 0.5773 | 0.9999 |
| PL_O24313 | Legume lectin (L-type) | 1WBF | A | CL_PL_Q9LK72 | 237 | 11 | 0.5611 | 0.4695 | 0.4773 | 0.9972 |
| PL_P02866 | Legume lectin (L-type) | 1BXH | B | CL_PL_Q9LK72 | 121 | 5 | 0.4759 | 0.4866 | 0.5612 | 0.9965 |
| PL_P02867 | Legume lectin (L-type) | 1BQP | C | CL_PL_Q9LK72 | 181 | 9 | 0.7513 | 0.5143 | 0.6654 | 0.9965 |
| PL_P02870 | Legume lectin (L-type) | 1LEM | A | CL_PL_Q9LK72 | 181 | 8 | 0.8027 | 0.5075 | 0.6897 | 0.9964 |
| PL_P02871 | Legume lectin (L-type) | 2B7Y | C | CL_PL_Q9LK72 | 181 | 12 | 0.3683 | 0.5143 | 0.6519 | 0.9986 |
| PL_P02872 | Legume lectin (L-type) | 1BZW | A | CL_PL_Q9LK72 | 232 | 13 | 0.6512 | 0.4914 | 0.6754 | 0.9934 |
| PL_P02873 | Legume lectin (L-type) | 1DHK | B | CL_PL_Q9LK72 | 195 | 18 | 0.3936 | 0.5216 | 0.6326 | 0.986 |
| PL_P02876 | Hevein / chitin-binding | 2WGC | A | CL_PL_P02876 | 170 | 3 | 0.5349 | 0.5136 | 0.5928 | 1.0 |
| PL_P02877 | Hevein / chitin-binding | 1T0W | A | CL_PL_P02877 | 32 | 8 | 0.5729 | 0.487 | 0.5755 | 0.9869 |
| PL_P04122 | Legume lectin (L-type) | 1LGB | A | CL_PL_Q9LK72 | 181 | 13 | 0.4171 | 0.5138 | 0.6081 | 0.9993 |
| PL_P05045 | Legume lectin (L-type) | 1LU1 | A | CL_PL_Q9LK72 | 253 | 16 | 0.466 | 0.4828 | 0.6661 | 0.9956 |
| PL_P05046 | Legume lectin (L-type) | 1G9F | A | CL_PL_Q9LK72 | 241 | 21 | 0.6998 | 0.5068 | 0.4798 | 0.9949 |
| PL_P05087 | Legume lectin (L-type) | 1FAT | A | CL_PL_Q9LK72 | 232 | 11 | 0.3624 | 0.5449 | 0.5535 | 0.991 |
| PL_P05088 | Legume lectin (L-type) | 3WCR | B | CL_PL_Q9LK72 | 235 | 9 | 0.5644 | 0.5487 | 0.5243 | 0.9964 |
| PL_P08902 | Legume lectin (L-type) | 1DGL | B | CL_PL_A0A023GPI8 | 237 | 17 | 0.5233 | 0.5108 | 0.5742 | 0.9998 |
| PL_P0DKL3 | Legume lectin (L-type) | 1DBN | A | CL_PL_Q9LK72 | 239 | 29 | 0.5015 | 0.5166 | 0.5599 | 0.9942 |
| PL_P10968 | Hevein / chitin-binding | 1WGC | B | CL_PL_P02876 | 170 | 3 | 0.3353 | 0.5136 | 0.5898 | 1.0 |
| PL_P10969 | Hevein / chitin-binding | 1K7T | A | CL_PL_P02876 | 170 | 10 | 0.7288 | 0.5145 | 0.585 | 1.0 |
| PL_P11218 | Hevein / chitin-binding | 1EN2 | A | CL_PL_P11218 | 85 | 7 | 0.7381 | 0.5515 | 0.6584 | 0.9995 |
| PL_P12306 | Legume lectin (L-type) | 1LOB | B | CL_PL_P07441 | 47 | 4 | 0.814 | 0.5105 | 0.7297 | 0.9382 |
| PL_P12307 | Legume lectin (L-type) | 1LGB | B | CL_PL_P07441 | 47 | 3 | 0.7879 | 0.528 | 0.6591 | 0.9392 |
| PL_P14894 | Legume lectin (L-type) | 2D7F | F | CL_PL_Q9LK72 | 121 | 7 | 0.3759 | 0.4796 | 0.5382 | 0.9965 |
| PL_P16404 | Legume lectin (L-type) | 1AX0 | A | CL_PL_Q9LK72 | 239 | 20 | 0.6322 | 0.4975 | 0.5886 | 0.9928 |
| PL_P18670 | Jacalin-related | 1KUJ | A | CL_PL_D9UBI3 | 133 | 10 | 0.3524 | 0.5417 | 0.5199 | 1.0 |
| PL_P18674 | Jacalin-related | 1JOT | A | CL_PL_D9UBI3 | 133 | 10 | 0.3606 | 0.5469 | 0.5171 | 1.0 |
| PL_P19329 | Legume lectin (L-type) | 1AVB | B | CL_PL_Q9LK72 | 226 | 23 | 0.4954 | 0.5178 | 0.5948 | 0.9898 |
| PL_P19588 | Legume lectin (L-type) | 1G7Y | B | CL_PL_Q9LK72 | 246 | 4 | 0.8357 | 0.5016 | 0.6524 | 0.9957 |
| PL_P19667 | GNA-like (monocot) | 2D04 | B | CL_PL_P83886 | 111 | 3 | 0.5401 | 0.4949 | 0.6049 | 0.9972 |
| PL_P22972 | Legume lectin (L-type) | 1FX5 | A | CL_PL_Q9LK72 | 240 | 15 | 0.3124 | 0.5134 | 0.5301 | 0.9945 |
| PL_P22973 | Legume lectin (L-type) | 1QNW | D | CL_PL_Q9LK72 | 236 | 5 | 0.6494 | 0.4805 | 0.6519 | 0.9988 |
| PL_P24146 | Legume lectin (L-type) | 1GSL | A | CL_PL_Q9LK72 | 242 | 26 | 0.2844 | 0.4909 | 0.6094 | 0.9981 |
| PL_P30617 | GNA-like (monocot) | 1JPC | A | CL_PL_P83886 | 108 | 27 | 0.4275 | 0.5308 | 0.4513 | 0.9987 |
| PL_P42088 | Legume lectin (L-type) | 2FMD | A | CL_PL_Q9LK72 | 232 | 12 | 0.5439 | 0.4691 | 0.6066 | 0.9991 |
| PL_P55915 | Legume lectin (L-type) | 1QDC | A | CL_PL_A0A023GPI8 | 237 | 13 | 0.5192 | 0.5041 | 0.6035 | 0.9999 |
| PL_P81371 | Legume lectin (L-type) | 4U2A | A | CL_PL_Q9LK72 | 229 | 14 | 0.308 | 0.5103 | 0.6372 | 0.9993 |
| PL_P81460 | Legume lectin (L-type) | 2CY6 | A | CL_PL_A0A023GPI8 | 237 | 14 | 0.5038 | 0.5066 | 0.6278 | 0.9998 |
| PL_P81461 | Legume lectin (L-type) | 3QLQ | C | CL_PL_A0A023GPI8 | 236 | 12 | 0.5569 | 0.5122 | 0.5813 | 0.9998 |
| PL_P83410 | Legume lectin (L-type) | 1GZ9 | A | CL_PL_Q9LK72 | 239 | 15 | 0.5028 | 0.4851 | 0.6293 | 0.9983 |
| PL_P83721 | Legume lectin (L-type) | 1MVQ | A | CL_PL_A0A023GPI8 | 234 | 12 | 0.5612 | 0.5026 | 0.6002 | 0.9997 |
| PL_P83790 | Hevein / chitin-binding | 1ULM | A | CL_PL_P83790 | 82 | 9 | 0.6591 | 0.4842 | 0.6568 | 1.0 |
| PL_P86993 | Legume lectin (L-type) | 5T52 | A | CL_PL_Q9LK72 | 229 | 13 | 0.6392 | 0.4984 | 0.6697 | 0.9969 |
| PL_P93114 | Jacalin-related | 5AV7 | B | CL_PL_D9UBI3 | 148 | 15 | 0.6576 | 0.5517 | 0.5669 | 0.9994 |
| PL_P93193 | Jacalin-related | 3R51 | A | CL_PL_D9UBI3 | 151 | 10 | 0.3234 | 0.5081 | 0.6642 | 0.9983 |
| PL_Q0JMY8 | Jacalin-related | 5XFH | B | CL_PL_D9UBI3 | 144 | 13 | 0.4469 | 0.4876 | 0.4988 | 1.0 |
| PL_Q38789 | GNA-like (monocot) | 1BWU | A | CL_PL_A5HMM7 | 106 | 33 | 0.4413 | 0.4978 | 0.4996 | 0.9998 |
| PL_Q39487 | GNA-like (monocot) | 5T20 | B | CL_PL_A5HMM7 | 109 | 18 | 0.3407 | 0.5145 | 0.5226 | 0.9998 |
| PL_Q40423 | GNA-like (monocot) | 1NPL | A | CL_PL_P83886 | 85 | 26 | 0.6043 | 0.5045 | 0.5681 | 0.9989 |
| PL_Q40750 | Legume lectin (L-type) | 6TT9 | BBB | CL_PL_Q9LK72 | 230 | 14 | 0.3054 | 0.4934 | 0.5526 | 0.9923 |
| PL_Q41159 | Legume lectin (L-type) | 1FNZ | A | CL_PL_Q9LK72 | 234 | 14 | 0.6214 | 0.4847 | 0.5959 | 0.9894 |
| PL_Q42460 | Legume lectin (L-type) | 1IOA | A | CL_PL_Q9LK72 | 228 | 8 | 0.1295 | 0.4998 | 0.3994 | 0.9896 |
| PL_Q53J09 | Jacalin-related | 6FLY | A | CL_PL_D9UBI3 | 144 | 19 | 0.4914 | 0.4777 | 0.4964 | 1.0 |
| PL_Q6F495 | GNA-like (monocot) | 2D04 | G | CL_PL_P83886 | 110 | 5 | 0.5143 | 0.4841 | 0.7552 | 0.9995 |
| PL_Q6YD91 | Legume lectin (L-type) | 1UZY | B | CL_PL_Q9LK72 | 239 | 22 | 0.474 | 0.5001 | 0.5778 | 0.9982 |
| PL_Q7M1T4 | Jacalin-related | 1J4U | A | CL_PL_D9UBI3 | 148 | 13 | 0.4393 | 0.5062 | 0.5698 | 1.0 |
| PL_Q7Y041 | GNA-like (monocot) | 8A9M | A | CL_PL_P83886 | 106 | 4 | 0.3284 | 0.479 | 0.5539 | 0.9993 |
| PL_Q8GSD2 | Legume lectin (L-type) | 1N3P | A | CL_PL_Q9LK72 | 241 | 14 | 0.432 | 0.487 | 0.6484 | 0.997 |
| PL_Q8L568 | GNA-like (monocot) | 3A0D | A | CL_PL_P83886 | 110 | 5 | 0.3429 | 0.4932 | 0.4019 | 0.9998 |
| PL_Q8L5H4 | Jacalin-related | 1X1V | A | CL_PL_D9UBI3 | 138 | 25 | 0.632 | 0.4612 | 0.5465 | 0.9999 |
| PL_Q8LGR3 | Jacalin-related | 1XXR | B | CL_PL_D9UBI3 | 154 | 11 | 0.4193 | 0.5031 | 0.5232 | 1.0 |
| PL_Q8W1R6 | Legume lectin (L-type) | 1GNZ | A | CL_PL_Q9LK72 | 229 | 8 | 0.7087 | 0.5079 | 0.4132 | 0.9974 |
| PL_Q9FVF8 | Legume lectin (L-type) | 1DZQ | A | CL_PL_Q9LK72 | 235 | 15 | 0.457 | 0.4761 | 0.5395 | 0.999 |
| PL_Q9S7B3 | Hevein / chitin-binding | 1EHH | A | CL_PL_Q9S7B3 | 88 | 13 | 0.8179 | 0.5143 | 0.5497 | 1.0 |
| PL_Q9SM56 | Legume lectin (L-type) | 1F9K | B | CL_PL_Q9LK72 | 234 | 8 | 0.4436 | 0.4786 | 0.5459 | 0.9971 |
| PL_Q9ZQY5 | Jacalin-related | 1C3M | A | CL_PL_D9UBI3 | 145 | 10 | 0.3459 | 0.5336 | 0.5256 | 0.9999 |
| PL_Q9ZTA9 | Legume lectin (L-type) | 1QMO | E | CL_PL_Q9LK72 | 117 | 7 | 0.5675 | 0.4836 | 0.6299 | 0.9983 |
| PL_R9RL27 | GNA-like (monocot) | 5D9Z | B | CL_PL_A5HMM7 | 112 | 14 | 0.5394 | 0.5171 | 0.4359 | 0.9999 |

**Table S13.** UniProt topology of the 109 kinase-containing benchmark sequences.

| **UniProt accession** | **Family** | **Record** | **Kinase end** | **Kinase start** | **Length** | **Transmembrane helices** | **Review status** | **Signal peptide** | **Status** | **Transmembrane regions** | **Topology** |
| --- | --- | --- | --- | --- | --- | --- | --- | --- | --- | --- | --- |
| A0A075F7E9 | GNA-like (monocot) | PL_A0A075F7E9 | 793 | 524 | 813 | 1 | UniProtKB reviewed (Swiss-Prot) | 1-19 | ok | 467-487 | Extracellular:20-466;Cytoplasmic:488-813 |
| A0A0P0VIP0 | Legume lectin (L-type) | PL_A0A0P0VIP0 | 654 | 389 | 695 | 1 | UniProtKB reviewed (Swiss-Prot) | 1-23 | ok | 332-352 | Extracellular:24-331;Cytoplasmic:353-695 |
| A2XQD3 | GNA-like (monocot) | PL_A2XQD3 | 791 | 522 | 811 | 1 | UniProtKB reviewed (Swiss-Prot) | 1-23 | ok | 465-485 | Extracellular:24-464;Cytoplasmic:486-811 |
| A8R7E6 | other | PL_A8R7E6 | 590 | 322 | 617 | 1 | UniProtKB reviewed (Swiss-Prot) | 1-23 | ok | 233-253 | Extracellular:24-232;Cytoplasmic:254-617 |
| C0LGE0 | other | PL_C0LGE0 | 950 | 678 | 1014 | 1 | UniProtKB reviewed (Swiss-Prot) | 1-23 | ok | 620-640 | Extracellular:24-619;Cytoplasmic:641-1014 |
| C0LGG7 | other | PL_C0LGG7 | 895 | 624 | 953 | 1 | UniProtKB reviewed (Swiss-Prot) | 1-22 | ok | 567-587 | Extracellular:23-566;Cytoplasmic:588-953 |
| C0LGG8 | other | PL_C0LGG8 | 940 | 669 | 1038 | 1 | UniProtKB reviewed (Swiss-Prot) | 1-28 | ok | 610-630 | Extracellular:29-609;Cytoplasmic:631-1038 |
| C0LGG9 | other | PL_C0LGG9 | 938 | 667 | 1035 | 1 | UniProtKB reviewed (Swiss-Prot) | 1-26 | ok | 608-628 | Extracellular:27-607;Cytoplasmic:629-1035 |
| C0LGH2 | other | PL_C0LGH2 | 962 | 694 | 1032 | 1 | UniProtKB reviewed (Swiss-Prot) | 1-29 | ok | 637-657 | Extracellular:30-636;Cytoplasmic:658-1032 |
| C0LGH3 | other | PL_C0LGH3 | 961 | 693 | 1033 | 1 | UniProtKB reviewed (Swiss-Prot) | 1-28 | ok | 637-657 | Extracellular:29-636;Cytoplasmic:658-1033 |
| C0LGN2 | other | PL_C0LGN2 | 943 | 672 | 1020 | 1 | UniProtKB reviewed (Swiss-Prot) | 1-26 | ok | 615-635 | Extracellular:27-614;Cytoplasmic:636-1020 |
| D3KTZ8 | other | PL_D3KTZ8 | 557 | 326 | 591 | 1 | UniProtKB unreviewed (TrEMBL) | 1-27 | ok | 248-275 |  |
| D3KU00 | other | PL_D3KU00 | 638 | 344 | 667 | 1 | UniProtKB unreviewed (TrEMBL) | 1-32 | ok | 274-299 |  |
| G7K7K0 | other | PL_G7K7K0 | 631 | 362 | 660 | 1 | UniProtKB unreviewed (TrEMBL) | 1-23 | ok | 268-292 |  |
| O04533 | Legume lectin (L-type) | PL_O04533 | 604 | 334 | 656 | 1 | UniProtKB reviewed (Swiss-Prot) | 1-23 | ok | 277-297 | Extracellular:24-276;Cytoplasmic:298-656 |
| O04534 | Legume lectin (L-type) | PL_O04534 | 614 | 344 | 666 | 1 | UniProtKB reviewed (Swiss-Prot) | 1-18 | ok | 290-310 | Extracellular:19-289;Cytoplasmic:311-666 |
| O22833 | Legume lectin (L-type) | PL_O22833 | 605 | 335 | 658 | 1 | UniProtKB reviewed (Swiss-Prot) | 1-25 | ok | 281-301 | Extracellular:26-280;Cytoplasmic:302-658 |
| O22834 | Legume lectin (L-type) | PL_O22834 | 606 | 336 | 664 | 1 | UniProtKB reviewed (Swiss-Prot) | 1-26 | ok | 279-299 | Extracellular:27-278;Cytoplasmic:300-664 |
| O49445 | Legume lectin (L-type) | PL_O49445 | 619 | 349 | 681 | 1 | UniProtKB reviewed (Swiss-Prot) | 1-23 | ok | 291-311 | Extracellular:24-290;Cytoplasmic:312-681 |
| O64477 | GNA-like (monocot) | PL_O64477 | 766 | 494 | 828 | 1 | UniProtKB reviewed (Swiss-Prot) | 1-22 | ok | 440-460 | Extracellular:23-439;Cytoplasmic:461-828 |
| O64770 | GNA-like (monocot) | PL_O64770 | 761 | 490 | 804 | 1 | UniProtKB reviewed (Swiss-Prot) | 1-24 | ok | 426-446 | Extracellular:25-425;Cytoplasmic:447-804 |
| O64771 | GNA-like (monocot) | PL_O64771 | 767 | 496 | 809 | 1 | UniProtKB reviewed (Swiss-Prot) | 1-24 | ok | 426-446 | Extracellular:25-425;Cytoplasmic:447-809 |
| O64774 | GNA-like (monocot) | PL_O64774 | 707 | 454 | 749 | 1 | UniProtKB reviewed (Swiss-Prot) | 1-25 | ok | 393-413 | Extracellular:26-392;Cytoplasmic:414-749 |
| O64776 | GNA-like (monocot) | PL_O64776 | 749 | 478 | 792 | 1 | UniProtKB reviewed (Swiss-Prot) | 1-17 | ok | 420-440 | Extracellular:18-419;Cytoplasmic:441-792 |
| O64777 | GNA-like (monocot) | PL_O64777 | 763 | 489 | 806 | 1 | UniProtKB reviewed (Swiss-Prot) | 1-24 | ok | 426-446 | Extracellular:25-425;Cytoplasmic:447-806 |
| O64778 | GNA-like (monocot) | PL_O64778 | 765 | 494 | 807 | 1 | UniProtKB reviewed (Swiss-Prot) | 1-24 | ok | 427-447 | Extracellular:25-426;Cytoplasmic:448-807 |
| O64780 | GNA-like (monocot) | PL_O64780 | 771 | 500 | 814 | 1 | UniProtKB reviewed (Swiss-Prot) | 1-34 | ok | 437-457 | Extracellular:35-436;Cytoplasmic:458-814 |
| O64781 | GNA-like (monocot) | PL_O64781 | 789 | 520 | 831 | 1 | UniProtKB reviewed (Swiss-Prot) | 1-42 | ok | 449-469 | Extracellular:43-448;Cytoplasmic:470-831 |
| O64782 | GNA-like (monocot) | PL_O64782 | 758 | 488 | 805 | 1 | UniProtKB reviewed (Swiss-Prot) | 1-21 | ok | 429-449 | Extracellular:22-428;Cytoplasmic:450-805 |
| O64783 | GNA-like (monocot) | PL_O64783 | 772 | 501 | 814 | 1 | UniProtKB reviewed (Swiss-Prot) | 1-25 | ok | 434-454 | Extracellular:26-433;Cytoplasmic:455-814 |
| O64784 | GNA-like (monocot) | PL_O64784 | 771 | 498 | 821 | 1 | UniProtKB reviewed (Swiss-Prot) | 1-20 | ok | 428-448 | Extracellular:21-427;Cytoplasmic:449-821 |
| O64793 | GNA-like (monocot) | PL_O64793 | 770 | 496 | 818 | 1 | UniProtKB reviewed (Swiss-Prot) | 1-22 | ok | 388-408 | Extracellular:23-387;Cytoplasmic:409-818 |
| O65238 | GNA-like (monocot) | PL_O65238 | 803 | 516 | 872 | 1 | UniProtKB reviewed (Swiss-Prot) | 1-26 | ok | 444-464 | Extracellular:27-443;Cytoplasmic:465-872 |
| O80939 | Legume lectin (L-type) | PL_O80939 | 618 | 347 | 675 | 1 | UniProtKB reviewed (Swiss-Prot) | 1-22 | ok | 292-312 | Extracellular:23-291;Cytoplasmic:313-675 |
| O81291 | Legume lectin (L-type) | PL_O81291 | 621 | 350 | 669 | 1 | UniProtKB reviewed (Swiss-Prot) | 1-23 | ok | 295-315 | Extracellular:24-294;Cytoplasmic:316-669 |
| O81292 | Legume lectin (L-type) | PL_O81292 | 626 | 355 | 674 | 1 | UniProtKB reviewed (Swiss-Prot) | 1-22 | ok | 297-317 | Extracellular:23-296;Cytoplasmic:318-674 |
| O81832 | GNA-like (monocot) | PL_O81832 | 737 | 465 | 783 | 0 | UniProtKB reviewed (Swiss-Prot) | 1-23 | ok |  |  |
| O81833 | GNA-like (monocot) | PL_O81833 | 772 | 500 | 815 | 1 | UniProtKB reviewed (Swiss-Prot) | 1-22 | ok | 439-459 | Extracellular:23-438;Cytoplasmic:460-815 |
| O81905 | GNA-like (monocot) | PL_O81905 | 800 | 526 | 850 | 1 | UniProtKB reviewed (Swiss-Prot) | 1-26 | ok | 442-462 | Extracellular:27-441;Cytoplasmic:463-850 |
| O81906 | GNA-like (monocot) | PL_O81906 | 799 | 529 | 849 | 1 | UniProtKB reviewed (Swiss-Prot) | 1-25 | ok | 439-459 | Extracellular:26-438;Cytoplasmic:460-849 |
| P0DH86 | GNA-like (monocot) | PL_P0DH86 | 802 | 524 | 853 | 1 | UniProtKB reviewed (Swiss-Prot) | 1-31 | ok | 442-462 | Extracellular:32-441;Cytoplasmic:463-853 |
| P17801 | GNA-like (monocot) | PL_P17801 | 813 | 534 | 817 | 1 | UniProtKB reviewed (Swiss-Prot) | 1-28 | ok | 473-498 | Extracellular:29-472;Cytoplasmic:499-817 |
| P93756 | GNA-like (monocot) | PL_P93756 | 675 | 509 | 764 | 1 | UniProtKB reviewed (Swiss-Prot) | 1-24 | ok | 443-463 | Extracellular:25-442;Cytoplasmic:464-764 |
| Q09092 | GNA-like (monocot) | PL_Q09092 | 806 | 528 | 857 | 1 | UniProtKB reviewed (Swiss-Prot) | 1-32 | ok | 447-466 | Extracellular:33-446;Cytoplasmic:467-857 |
| Q0JEU6 | GNA-like (monocot) | PL_Q0JEU6 | 791 | 522 | 811 | 1 | UniProtKB reviewed (Swiss-Prot) | 1-23 | ok | 465-485 | Extracellular:24-464;Cytoplasmic:486-811 |
| Q25AG2 | GNA-like (monocot) | PL_Q25AG2 | 784 | 515 | 804 | 1 | UniProtKB reviewed (Swiss-Prot) | 1-23 | ok | 459-479 | Extracellular:24-458;Cytoplasmic:480-804 |
| Q25AG3 | GNA-like (monocot) | PL_Q25AG3 | 791 | 522 | 811 | 1 | UniProtKB reviewed (Swiss-Prot) | 1-23 | ok | 465-485 | Extracellular:24-464;Cytoplasmic:486-811 |
| Q39086 | GNA-like (monocot) | PL_Q39086 | 794 | 519 | 843 | 1 | UniProtKB reviewed (Swiss-Prot) | 1-31 | ok | 436-456 | Extracellular:32-435;Cytoplasmic:457-843 |
| Q39202 | GNA-like (monocot) | PL_Q39202 | 799 | 531 | 832 | 1 | UniProtKB reviewed (Swiss-Prot) | 1-24 | ok | 462-482 | Extracellular:25-461;Cytoplasmic:483-832 |
| Q39203 | GNA-like (monocot) | PL_Q39203 | 738 | 462 | 797 | 1 | UniProtKB reviewed (Swiss-Prot) | 1-23 | ok | 402-422 | Extracellular:24-401;Cytoplasmic:423-797 |
| Q3E884 | Legume lectin (L-type) | PL_Q3E884 | 578 | 343 | 616 | 1 | UniProtKB reviewed (Swiss-Prot) | 1-22 | ok | 289-309 | Extracellular:23-288;Cytoplasmic:310-616 |
| Q66GN2 | Legume lectin (L-type) | PL_Q66GN2 | 632 | 363 | 691 | 1 | UniProtKB reviewed (Swiss-Prot) | 1-19 | ok | 307-327 | Extracellular:20-306;Cytoplasmic:328-691 |
| Q6H7D2 | Legume lectin (L-type) | PL_Q6H7D2 | 627 | 357 | 674 | 1 | UniProtKB reviewed (Swiss-Prot) | 1-27 | ok | 302-322 | Extracellular:28-301;Cytoplasmic:323-674 |
| Q7FAZ2 | GNA-like (monocot) | PL_Q7FAZ2 | 791 | 522 | 811 | 1 | UniProtKB reviewed (Swiss-Prot) | 1-23 | ok | 465-485 | Extracellular:24-464;Cytoplasmic:486-811 |
| Q7FAZ3 | GNA-like (monocot) | PL_Q7FAZ3 | 793 | 524 | 813 | 1 | UniProtKB reviewed (Swiss-Prot) | 1-19 | ok | 467-487 | Extracellular:20-466;Cytoplasmic:488-813 |
| Q7FK82 | Legume lectin (L-type) | PL_Q7FK82 | 603 | 351 | 669 | 1 | UniProtKB reviewed (Swiss-Prot) | 1-24 | ok | 296-316 | Extracellular:25-295;Cytoplasmic:317-669 |
| Q7XUN6 | Legume lectin (L-type) | PL_Q7XUN6 | 620 | 352 | 673 | 1 | UniProtKB reviewed (Swiss-Prot) | 1-27 | ok | 297-317 | Extracellular:28-296;Cytoplasmic:318-673 |
| Q8RWZ5 | GNA-like (monocot) | PL_Q8RWZ5 | 764 | 494 | 821 | 1 | UniProtKB reviewed (Swiss-Prot) | 1-21 | ok | 430-450 | Extracellular:22-429;Cytoplasmic:451-821 |
| Q96285 | Legume lectin (L-type) | PL_Q96285 | 609 | 338 | 661 | 1 | UniProtKB reviewed (Swiss-Prot) | 1-25 | ok | 283-303 | Extracellular:26-282;Cytoplasmic:304-661 |
| Q9ASQ6 | other | PL_Q9ASQ6 | 942 | 673 | 1019 | 1 | UniProtKB reviewed (Swiss-Prot) | 1-19 | ok | 616-636 | Extracellular:20-615;Cytoplasmic:637-1019 |
| Q9C823 | other | PL_Q9C823 | 542 | 269 | 552 | 1 | UniProtKB reviewed (Swiss-Prot) | 1-27 | ok | 202-222 | Extracellular:28-201;Cytoplasmic:223-552 |
| Q9FG33 | Legume lectin (L-type) | PL_Q9FG33 | 606 | 330 | 652 | 1 | UniProtKB reviewed (Swiss-Prot) | 1-20 | ok | 267-287 | Extracellular:21-266;Cytoplasmic:288-652 |
| Q9FHG4 | Legume lectin (L-type) | PL_Q9FHG4 | 639 | 365 | 681 | 1 | UniProtKB reviewed (Swiss-Prot) | 1-21 | ok | 306-326 | Extracellular:22-305;Cytoplasmic:327-681 |
| Q9FHX3 | Legume lectin (L-type) | PL_Q9FHX3 | 644 | 366 | 691 | 1 | UniProtKB reviewed (Swiss-Prot) | 1-25 | ok | 312-332 | Extracellular:26-311;Cytoplasmic:333-691 |
| Q9FIF0 | Legume lectin (L-type) | PL_Q9FIF0 | 644 | 375 | 694 | 1 | UniProtKB reviewed (Swiss-Prot) | 1-24 | ok | 319-339 | Extracellular:25-318;Cytoplasmic:340-694 |
| Q9FIF1 | Legume lectin (L-type) | PL_Q9FIF1 | 624 | 355 | 674 | 1 | UniProtKB reviewed (Swiss-Prot) | 1-24 | ok | 302-322 | Extracellular:25-301;Cytoplasmic:323-674 |
| Q9FJI4 | Legume lectin (L-type) | PL_Q9FJI4 | 616 | 348 | 675 | 1 | UniProtKB reviewed (Swiss-Prot) | 1-22 | ok | 293-313 | Extracellular:23-292;Cytoplasmic:314-675 |
| Q9FLV4 | GNA-like (monocot) | PL_Q9FLV4 | 801 | 530 | 872 | 1 | UniProtKB reviewed (Swiss-Prot) | 1-25 | ok | 473-493 | Extracellular:26-472;Cytoplasmic:494-872 |
| Q9FXF2 | other | PL_Q9FXF2 | 952 | 681 | 1021 | 1 | UniProtKB reviewed (Swiss-Prot) | 1-39 | ok | 626-646 | Extracellular:41-625;Cytoplasmic:647-1021 |
| Q9LEA3 | Legume lectin (L-type) | PL_Q9LEA3 | 521 | 335 | 523 | 1 | UniProtKB reviewed (Swiss-Prot) | 1-27 | ok | 280-300 | Extracellular:28-279;Cytoplasmic:301-523 |
| Q9LFH9 | Legume lectin (L-type) | PL_Q9LFH9 | 651 | 376 | 715 | 1 | UniProtKB reviewed (Swiss-Prot) | 1-21 | ok | 318-338 | Extracellular:22-317;Cytoplasmic:339-715 |
| Q9LPZ3 | GNA-like (monocot) | PL_Q9LPZ3 | 793 | 523 | 845 | 1 | UniProtKB reviewed (Swiss-Prot) | 1-21 | ok | 442-462 | Extracellular:22-441;Cytoplasmic:463-845 |
| Q9LPZ9 | GNA-like (monocot) | PL_Q9LPZ9 | 783 | 512 | 830 | 1 | UniProtKB reviewed (Swiss-Prot) | 1-21 | ok | 435-455 | Extracellular:22-434;Cytoplasmic:456-830 |
| Q9LSL5 | Legume lectin (L-type) | PL_Q9LSL5 | 630 | 350 | 675 | 1 | UniProtKB reviewed (Swiss-Prot) | 1-35 | ok | 282-302 | Extracellular:36-281;Cytoplasmic:303-675 |
| Q9LSR8 | Legume lectin (L-type) | PL_Q9LSR8 | 612 | 344 | 766 | 1 | UniProtKB reviewed (Swiss-Prot) | 1-21 | ok | 290-310 | Extracellular:22-289;Cytoplasmic:311-766 |
| Q9LSR9 | Legume lectin (L-type) | PL_Q9LSR9 | 605 | 339 | 657 | 1 | UniProtKB reviewed (Swiss-Prot) | 1-23 | ok | 283-303 | Extracellular:24-282;Cytoplasmic:304-657 |
| Q9LSS0 | Legume lectin (L-type) | PL_Q9LSS0 | 611 | 341 | 668 | 1 | UniProtKB reviewed (Swiss-Prot) | 1-21 | ok | 286-306 | Extracellular:22-285;Cytoplasmic:307-668 |
| Q9LW83 | GNA-like (monocot) | PL_Q9LW83 | 801 | 527 | 850 | 1 | UniProtKB reviewed (Swiss-Prot) | 1-22 | ok | 424-444 | Extracellular:23-423;Cytoplasmic:445-850 |
| Q9LXA5 | Legume lectin (L-type) | PL_Q9LXA5 | 607 | 335 | 651 | 1 | UniProtKB reviewed (Swiss-Prot) | 1-19 | ok | 270-290 | Extracellular:20-269;Cytoplasmic:291-651 |
| Q9LYX1 | Legume lectin (L-type) | PL_Q9LYX1 | 647 | 374 | 711 | 1 | UniProtKB reviewed (Swiss-Prot) | 1-30 | ok | 316-336 | Extracellular:31-315;Cytoplasmic:337-711 |
| Q9M020 | Legume lectin (L-type) | PL_Q9M020 | 631 | 361 | 688 | 1 | UniProtKB reviewed (Swiss-Prot) | 1-14 | ok | 307-327 | Extracellular:15-306;Cytoplasmic:328-688 |
| Q9M021 | Legume lectin (L-type) | PL_Q9M021 | 635 | 367 | 682 | 1 | UniProtKB reviewed (Swiss-Prot) | 1-26 | ok | 311-331 | Extracellular:27-310;Cytoplasmic:332-682 |
| Q9M1G3 | Legume lectin (L-type) | PL_Q9M1G3 | 610 | 342 | 669 | 1 | UniProtKB reviewed (Swiss-Prot) | 1-22 | ok | 286-306 | Extracellular:23-285;Cytoplasmic:307-669 |
| Q9M1G4 | Legume lectin (L-type) | PL_Q9M1G4 | 612 | 344 | 674 | 1 | UniProtKB reviewed (Swiss-Prot) | 1-22 | ok | 287-307 | Extracellular:23-286;Cytoplasmic:308-674 |
| Q9M1Z9 | Legume lectin (L-type) | PL_Q9M1Z9 | 574 | 303 | 626 | 1 | UniProtKB reviewed (Swiss-Prot) | 1-21 | ok | 246-266 | Extracellular:22-245;Cytoplasmic:267-626 |
| Q9M2S4 | Legume lectin (L-type) | PL_Q9M2S4 | 617 | 346 | 684 | 1 | UniProtKB reviewed (Swiss-Prot) | 1-21 | ok | 293-313 | Extracellular:22-292;Cytoplasmic:314-684 |
| Q9M345 | Legume lectin (L-type) | PL_Q9M345 | 619 | 347 | 677 | 1 | UniProtKB reviewed (Swiss-Prot) | 1-22 | ok | 292-312 | Extracellular:23-291;Cytoplasmic:313-677 |
| Q9M3D7 | Legume lectin (L-type) | PL_Q9M3D7 | 618 | 350 | 667 | 1 | UniProtKB reviewed (Swiss-Prot) | 1-21 | ok | 295-315 | Extracellular:22-294;Cytoplasmic:316-667 |
| Q9M3D8 | Legume lectin (L-type) | PL_Q9M3D8 | 610 | 342 | 664 | 1 | UniProtKB reviewed (Swiss-Prot) | 1-21 | ok | 287-307 | Extracellular:22-286;Cytoplasmic:308-664 |
| Q9M3E5 | Legume lectin (L-type) | PL_Q9M3E5 | 616 | 348 | 682 | 1 | UniProtKB reviewed (Swiss-Prot) | 1-19 | ok | 293-313 | Extracellular:20-292;Cytoplasmic:314-682 |
| Q9M9E0 | Legume lectin (L-type) | PL_Q9M9E0 | 630 | 361 | 656 | 1 | UniProtKB reviewed (Swiss-Prot) | 1-29 | ok | 305-325 | Extracellular:30-304;Cytoplasmic:326-656 |
| Q9S972 | GNA-like (monocot) | PL_Q9S972 | 798 | 523 | 847 | 1 | UniProtKB reviewed (Swiss-Prot) | 1-31 | ok | 440-460 | Extracellular:32-439;Cytoplasmic:461-847 |
| Q9S9U1 | Legume lectin (L-type) | PL_Q9S9U1 | 620 | 347 | 686 | 1 | UniProtKB reviewed (Swiss-Prot) | 1-20 | ok | 287-307 | Extracellular:21-286;Cytoplasmic:308-686 |
| Q9SR87 | Legume lectin (L-type) | PL_Q9SR87 | 636 | 368 | 693 | 1 | UniProtKB reviewed (Swiss-Prot) | 1-22 | ok | 312-332 | Extracellular:23-311;Cytoplasmic:333-693 |
| Q9SXB3 | GNA-like (monocot) | PL_Q9SXB3 | 778 | 505 | 820 | 1 | UniProtKB reviewed (Swiss-Prot) | 1-28 | ok | 435-455 | Extracellular:29-434;Cytoplasmic:456-820 |
| Q9SXB4 | GNA-like (monocot) | PL_Q9SXB4 | 773 | 509 | 820 | 1 | UniProtKB reviewed (Swiss-Prot) | 1-26 | ok | 437-457 | Extracellular:27-436;Cytoplasmic:458-820 |
| Q9SXB5 | GNA-like (monocot) | PL_Q9SXB5 | 773 | 509 | 820 | 1 | UniProtKB reviewed (Swiss-Prot) | 1-26 | ok | 437-457 | Extracellular:27-436;Cytoplasmic:458-820 |
| Q9SXB8 | GNA-like (monocot) | PL_Q9SXB8 | 795 | 524 | 842 | 1 | UniProtKB reviewed (Swiss-Prot) | 1-29 | ok | 445-465 | Extracellular:30-444;Cytoplasmic:466-842 |
| Q9SY89 | GNA-like (monocot) | PL_Q9SY89 | 793 | 525 | 842 | 1 | UniProtKB reviewed (Swiss-Prot) | 1-22 | ok | 444-464 | Extracellular:23-443;Cytoplasmic:465-842 |
| Q9SY95 | GNA-like (monocot) | PL_Q9SY95 | 760 | 489 | 802 | 1 | UniProtKB reviewed (Swiss-Prot) | 1-19 | ok | 422-442 | Extracellular:20-421;Cytoplasmic:443-802 |
| Q9SYA0 | GNA-like (monocot) | PL_Q9SYA0 | 762 | 491 | 804 | 1 | UniProtKB reviewed (Swiss-Prot) | 1-24 | ok | 428-448 | Extracellular:25-427;Cytoplasmic:449-804 |
| Q9SZD5 | Legume lectin (L-type) | PL_Q9SZD5 | 616 | 344 | 669 | 1 | UniProtKB reviewed (Swiss-Prot) | 1-21 | ok | 287-307 | Extracellular:22-286;Cytoplasmic:308-669 |
| Q9T058 | GNA-like (monocot) | PL_Q9T058 | 808 | 537 | 849 | 1 | UniProtKB reviewed (Swiss-Prot) | 1-26 | ok | 467-487 | Extracellular:27-466;Cytoplasmic:488-849 |
| Q9XID3 | GNA-like (monocot) | PL_Q9XID3 | 756 | 485 | 829 | 1 | UniProtKB reviewed (Swiss-Prot) | 1-25 | ok | 422-442 | Extracellular:26-421;Cytoplasmic:443-829 |
| Q9ZR08 | GNA-like (monocot) | PL_Q9ZR08 | 803 | 532 | 852 | 1 | UniProtKB reviewed (Swiss-Prot) | 1-19 | ok | 445-465 | Extracellular:20-444;Cytoplasmic:466-852 |
| Q9ZR79 | Legume lectin (L-type) | PL_Q9ZR79 | 608 | 333 | 659 | 1 | UniProtKB reviewed (Swiss-Prot) | 1-25 | ok | 276-296 | Extracellular:26-275;Cytoplasmic:297-659 |
| Q9ZT07 | GNA-like (monocot) | PL_Q9ZT07 | 785 | 515 | 833 | 1 | UniProtKB reviewed (Swiss-Prot) | 1-18 | ok | 441-461 | Extracellular:19-440;Cytoplasmic:462-833 |
| Q9ZW09 | Legume lectin (L-type) | PL_Q9ZW09 | 611 | 353 | 627 | 1 | UniProtKB reviewed (Swiss-Prot) | 1-23 | ok | 304-324 | Extracellular:24-303;Cytoplasmic:325-627 |
| Q9ZW11 | Legume lectin (L-type) | PL_Q9ZW11 | 610 | 352 | 623 | 1 | UniProtKB reviewed (Swiss-Prot) | 1-23 | ok | 304-324 | Extracellular:24-303;Cytoplasmic:325-623 |

**Table S14.** Container images used for the analyses.

| **Image** | **Role** | **Programs** | **Registry digest (linux/amd64)** | **Version DOI** |
| --- | --- | --- | --- | --- |
| firesimulations/md-analysis:2.11.0-r1 | Python analysis, structure and statistics | MDAnalysis 2.11.0 | sha256:81ec0c179939b010656c0be9e353237aa8d3213ac8f0c21f735865749256345d | 10.5281/zenodo.24628522 |
| firesimulations/interaction-profiler:3.0.1-r1 | PLIP 3.0.1 and molecular renderings | PLIP 3.0.1 | sha256:4c68945086dfbbcb1a9f7442988e802a70450c58debe42d6b05042c395d5ffa7 | 10.5281/zenodo.24628531 |
| firesimulations/esm:2-cuda12.8-r1 | ESM-2 embeddings (GPU) | ESM-2 weights esm2_t33_650M_UR50D, esm2_t12_35M_UR50D; Transformers 5.23.0 | sha256:cc5a8ec771a3fd01d78d73fe1e2f660276d51b96cc958d8de11186d13d4fea5d | 10.5281/zenodo.24628467 |
| firesimulations/phylo:1.0-hmmer-r1 | MMseqs2, MAFFT, IQ-TREE 2, HMMER 3.4 | MMseqs2 15-6f452; MAFFT 7.505; IQ-TREE 2.0.7; HMMER 3.4 | sha256:bc0cf8ab40c12dfb6f5250decb14770432f1023a815e0e1a31276afe9aee5581 | 10.5281/zenodo.24628087 |

**Table S15.** Cluster counts per family under the greedy MMseqs2 and single-linkage definitions, and the adequacy floor under each.

| **Family** | **Sequences** | **Greedy MMseqs2 clusters** | **Single-linkage clusters** | **Floor met (greedy)** | **Floor met (single linkage)** |
| --- | --- | --- | --- | --- | --- |
| GNA-like (monocot) | 87 | 10 | 7 | Yes | Yes |
| Hevein / chitin-binding | 28 | 13 | 13 | Yes | Yes |
| Jacalin-related | 73 | 18 | 14 | Yes | Yes |
| Legume lectin (L-type) | 168 | 7 | 4 | Yes | No |

**Table S16.** Sensitivity of the full-length comparison to equal weighting of each unique protein or each cluster; intervals use the resampling of the primary analysis, so the unweighted rows reproduce the intervals in the text.

| **Weighting** | **Comparator** | **Difference (ESM-2 650M minus comparator)** | **95% CI lower** | **95% CI upper** | **Against zero** | **Against ±0.02 margin** |
| --- | --- | --- | --- | --- | --- | --- |
| Unweighted (as reported) | Composition features | 0.1117 | 0.0156 | 0.2472 | ESM-2 650M higher | Non-inferior |
| Unweighted (as reported) | Foldseek 3Di | -0.0114 | -0.0494 | 0.242 | Inconclusive | Not established |
| Unweighted (as reported) | HMMER3 (train-only) | -0.0013 | -0.0102 | 0.0042 | Inconclusive | Equivalent |
| Unweighted (as reported) | MMseqs2 1-NN | -0.0002 | -0.009 | 0.0067 | Inconclusive | Equivalent |
| Unweighted (as reported) | Iterative MMseqs2 | -0.087 | -0.188 | 0.0019 | Inconclusive | Not established |
| Unweighted (as reported) | Pfam reference ceiling | -0.105 | -0.2629 | 0.0081 | Inconclusive | Not established |
| Unweighted (as reported) | ProtT5-XL | -0.0013 | -0.0102 | 0.0042 | Inconclusive | Equivalent |
| Unweighted (as reported) | Ankh-base | 0.0917 | 0.0267 | 0.231 | ESM-2 650M higher | Non-inferior |
| Unweighted (as reported) | ESM-2 35M | 0.0141 | -0.0051 | 0.2532 | Inconclusive | Non-inferior |
| Unweighted (as reported) | ESM-2 3B | 0.0019 | 0.0 | 0.0051 | Inconclusive | Equivalent |
| Unweighted (as reported) | jackhmmer (train-only) | -0.0013 | -0.0102 | 0.0042 | Inconclusive | Equivalent |
| Each protein equal | Composition features | 0.1081 | 0.0103 | 0.2421 | ESM-2 650M higher | Non-inferior |
| Each protein equal | Foldseek 3Di | 0.0028 | -0.045 | 0.2445 | Inconclusive | Not established |
| Each protein equal | HMMER3 (train-only) | -0.0007 | -0.0075 | 0.0036 | Inconclusive | Equivalent |
| Each protein equal | MMseqs2 1-NN | 0.0004 | -0.0066 | 0.0061 | Inconclusive | Equivalent |
| Each protein equal | Iterative MMseqs2 | -0.0541 | -0.1633 | 0.0016 | Inconclusive | Not established |
| Each protein equal | Pfam reference ceiling | -0.0633 | -0.2187 | 0.0071 | Inconclusive | Not established |
| Each protein equal | ProtT5-XL | -0.0007 | -0.0075 | 0.0036 | Inconclusive | Equivalent |
| Each protein equal | Ankh-base | 0.0993 | 0.0315 | 0.2308 | ESM-2 650M higher | Non-inferior |
| Each protein equal | ESM-2 35M | 0.0324 | -0.0021 | 0.2644 | Inconclusive | Non-inferior |
| Each protein equal | ESM-2 3B | 0.0013 | 0.0 | 0.0047 | Inconclusive | Equivalent |
| Each protein equal | jackhmmer (train-only) | -0.0007 | -0.0075 | 0.0036 | Inconclusive | Equivalent |
| Each cluster equal | Composition features | 0.0762 | 0.0179 | 0.1572 | ESM-2 650M higher | Non-inferior |
| Each cluster equal | Foldseek 3Di | 0.0354 | -0.0387 | 0.2475 | Inconclusive | Not established |
| Each cluster equal | HMMER3 (train-only) | -0.0002 | -0.0028 | 0.0029 | Inconclusive | Equivalent |
| Each cluster equal | MMseqs2 1-NN | 0.0035 | -0.002 | 0.0123 | Inconclusive | Equivalent |
| Each cluster equal | Iterative MMseqs2 | -0.0273 | -0.1147 | 0.0086 | Inconclusive | Not established |
| Each cluster equal | Pfam reference ceiling | -0.0252 | -0.1242 | 0.0299 | Inconclusive | Not established |
| Each cluster equal | ProtT5-XL | -0.0002 | -0.0028 | 0.0029 | Inconclusive | Equivalent |
| Each cluster equal | Ankh-base | 0.1255 | 0.0525 | 0.2259 | ESM-2 650M higher | Non-inferior |
| Each cluster equal | ESM-2 35M | 0.0921 | 0.0004 | 0.2682 | ESM-2 650M higher | Non-inferior |
| Each cluster equal | ESM-2 3B | 0.0008 | 0.0 | 0.0042 | Inconclusive | Equivalent |
| Each cluster equal | jackhmmer (train-only) | -0.0002 | -0.0028 | 0.0029 | Inconclusive | Equivalent |

**Table S17.** Full-length and lectin-region accuracy on the 336 external accessions present in both inputs, paired.

| **Training set** | **Method** | **Receptor-kinase type** | **Shared clusters** | **Crop clusters** | **Accuracy, full length (shared)** | **Accuracy, lectin region (shared)** | **Accuracy, lectin region (all)** | **Difference (lectin region minus full length)** | **95% CI lower** | **95% CI upper** | **Lectin region right, full length wrong** | **Full length right, lectin region wrong** | **Exact McNemar P** | **Accuracy, kinase deleted (shared)** | **Accuracy, kinase deleted (all)** | **Difference (kinase deleted minus full length)** | **95% CI lower (kinase deleted)** | **95% CI upper (kinase deleted)** |
| --- | --- | --- | --- | --- | --- | --- | --- | --- | --- | --- | --- | --- | --- | --- | --- | --- | --- | --- |
| Both types | ESM-2 650M | All | 336 | 390 | 0.9851 | 0.9792 | 0.9821 | -0.006 | -0.0238 | 0.0089 | 3 | 5 | 0.7265625 | 0.9762 | 0.9769 | -0.0089 | -0.0238 | 0.006 |
| Both types | ESM-2 650M | L-type | 197 | 213 | 0.9898 | 0.9949 | 0.9953 | 0.0051 | -0.0102 | 0.0254 | 2 | 1 | 1.0 | 0.9645 | 0.9624 | -0.0254 | -0.0508 | -0.0051 |
| Both types | ESM-2 650M | G-type | 139 | 177 | 0.9784 | 0.9568 | 0.9661 | -0.0216 | -0.0576 | 0.0072 | 1 | 4 | 0.375 | 0.9928 | 0.9944 | 0.0144 | 0.0 | 0.036 |
| Both types | MMseqs2 1-NN | All | 336 | 390 | 1.0 | 1.0 | 1.0 | 0.0 | 0.0 | 0.0 | 0 | 0 | 1.0 | 1.0 | 1.0 | 0.0 | 0.0 | 0.0 |
| Both types | MMseqs2 1-NN | L-type | 197 | 213 | 1.0 | 1.0 | 1.0 | 0.0 | 0.0 | 0.0 | 0 | 0 | 1.0 | 1.0 | 1.0 | 0.0 | 0.0 | 0.0 |
| Both types | MMseqs2 1-NN | G-type | 139 | 177 | 1.0 | 1.0 | 1.0 | 0.0 | 0.0 | 0.0 | 0 | 0 | 1.0 | 1.0 | 1.0 | 0.0 | 0.0 | 0.0 |
| Both types | HMMER3 | All | 336 | 390 | 0.997 | 1.0 | 1.0 | 0.003 | 0.0 | 0.0089 | 1 | 0 | 1.0 | 0.9911 | 0.9923 | -0.006 | -0.0179 | 0.006 |
| Both types | HMMER3 | L-type | 197 | 213 | 0.9949 | 1.0 | 1.0 | 0.0051 | 0.0 | 0.0152 | 1 | 0 | 1.0 | 0.9848 | 0.9859 | -0.0102 | -0.0305 | 0.0102 |
| Both types | HMMER3 | G-type | 139 | 177 | 1.0 | 1.0 | 1.0 | 0.0 | 0.0 | 0.0 | 0 | 0 | 1.0 | 1.0 | 1.0 | 0.0 | 0.0 | 0.0 |
| L-type only | ESM-2 650M | All | 336 | 390 | 0.878 | 0.9821 | 0.9846 | 0.1042 | 0.0714 | 0.1399 | 36 | 1 | 5.529727786779404e-10 | 0.9821 | 0.9846 | 0.1042 | 0.0685 | 0.137 |
| L-type only | ESM-2 650M | L-type | 197 | 213 | 1.0 | 1.0 | 1.0 | 0.0 | 0.0 | 0.0 | 0 | 0 | 1.0 | 0.9848 | 0.9859 | -0.0152 | -0.0355 | 0.0 |
| L-type only | ESM-2 650M | G-type | 139 | 177 | 0.705 | 0.9568 | 0.9661 | 0.2518 | 0.1799 | 0.3309 | 36 | 1 | 5.529727786779404e-10 | 0.9784 | 0.9831 | 0.2734 | 0.2014 | 0.3525 |
| L-type only | MMseqs2 1-NN | All | 336 | 390 | 0.7321 | 1.0 | 1.0 | 0.2679 | 0.2202 | 0.3155 | 90 | 0 | 1.6155871338926322e-27 | 0.9911 | 0.9923 | 0.2589 | 0.2113 | 0.3036 |
| L-type only | MMseqs2 1-NN | L-type | 197 | 213 | 1.0 | 1.0 | 1.0 | 0.0 | 0.0 | 0.0 | 0 | 0 | 1.0 | 1.0 | 1.0 | 0.0 | 0.0 | 0.0 |
| L-type only | MMseqs2 1-NN | G-type | 139 | 177 | 0.3525 | 1.0 | 1.0 | 0.6475 | 0.5612 | 0.7194 | 90 | 0 | 1.6155871338926322e-27 | 0.9784 | 0.9831 | 0.6259 | 0.5396 | 0.705 |
| L-type only | HMMER3 | All | 336 | 390 | 0.5952 | 0.9583 | 0.9641 | 0.3631 | 0.3125 | 0.4167 | 122 | 0 | 3.76158192263132e-37 | 0.9405 | 0.9462 | 0.3452 | 0.2946 | 0.3958 |
| L-type only | HMMER3 | L-type | 197 | 213 | 1.0 | 1.0 | 1.0 | 0.0 | 0.0 | 0.0 | 0 | 0 | 1.0 | 1.0 | 1.0 | 0.0 | 0.0 | 0.0 |
| L-type only | HMMER3 | G-type | 139 | 177 | 0.0216 | 0.8993 | 0.9209 | 0.8777 | 0.8201 | 0.9281 | 122 | 0 | 3.76158192263132e-37 | 0.8561 | 0.8814 | 0.8345 | 0.7698 | 0.8923 |
| G-type only | ESM-2 650M | All | 336 | 390 | 0.5327 | 0.9792 | 0.9821 | 0.4464 | 0.3929 | 0.503 | 156 | 6 | 8.129417816936699e-39 | 0.9196 | 0.9179 | 0.3869 | 0.3363 | 0.4375 |
| G-type only | ESM-2 650M | L-type | 197 | 213 | 0.203 | 0.9949 | 0.9953 | 0.7919 | 0.736 | 0.8477 | 156 | 0 | 2.1895288505075267e-47 | 0.8629 | 0.8498 | 0.6599 | 0.5939 | 0.731 |
| G-type only | ESM-2 650M | G-type | 139 | 177 | 1.0 | 0.9568 | 0.9661 | -0.0432 | -0.0791 | -0.0144 | 0 | 6 | 0.03125 | 1.0 | 1.0 | 0.0 | 0.0 | 0.0 |
| G-type only | MMseqs2 1-NN | All | 336 | 390 | 0.5149 | 0.994 | 0.9949 | 0.4792 | 0.4256 | 0.5327 | 161 | 0 | 6.842277657836021e-49 | 0.9702 | 0.9744 | 0.4554 | 0.4018 | 0.5089 |
| G-type only | MMseqs2 1-NN | L-type | 197 | 213 | 0.1726 | 0.9898 | 0.9906 | 0.8173 | 0.7614 | 0.868 | 161 | 0 | 6.842277657836021e-49 | 0.9492 | 0.9531 | 0.7766 | 0.7157 | 0.8325 |
| G-type only | MMseqs2 1-NN | G-type | 139 | 177 | 1.0 | 1.0 | 1.0 | 0.0 | 0.0 | 0.0 | 0 | 0 | 1.0 | 1.0 | 1.0 | 0.0 | 0.0 | 0.0 |
| G-type only | HMMER3 | All | 336 | 390 | 0.5119 | 1.0 | 1.0 | 0.4881 | 0.4315 | 0.5387 | 164 | 0 | 8.552847072295026e-50 | 0.9821 | 0.9846 | 0.4702 | 0.4167 | 0.5209 |
| G-type only | HMMER3 | L-type | 197 | 213 | 0.1675 | 1.0 | 1.0 | 0.8325 | 0.7766 | 0.8832 | 164 | 0 | 8.552847072295026e-50 | 0.9695 | 0.9718 | 0.802 | 0.7462 | 0.8579 |
| G-type only | HMMER3 | G-type | 139 | 177 | 1.0 | 1.0 | 1.0 | 0.0 | 0.0 | 0.0 | 0 | 0 | 1.0 | 1.0 | 1.0 | 0.0 | 0.0 | 0.0 |
| No receptor kinases | ESM-2 650M | All | 336 | 390 | 0.8244 | 0.9762 | 0.9795 | 0.1518 | 0.1131 | 0.1935 | 55 | 4 | 1.6979681549678105e-12 | 0.9494 | 0.9487 | 0.125 | 0.0923 | 0.1607 |
| No receptor kinases | ESM-2 650M | L-type | 197 | 213 | 0.7411 | 0.9898 | 0.9906 | 0.2487 | 0.1878 | 0.3096 | 49 | 0 | 3.552713678800501e-15 | 0.934 | 0.9249 | 0.1929 | 0.1421 | 0.2487 |
| No receptor kinases | ESM-2 650M | G-type | 139 | 177 | 0.9424 | 0.9568 | 0.9661 | 0.0144 | -0.0288 | 0.0576 | 6 | 4 | 0.75390625 | 0.9712 | 0.9774 | 0.0288 | 0.0072 | 0.0576 |
| No receptor kinases | MMseqs2 1-NN | All | 336 | 390 | 0.9821 | 0.994 | 0.9949 | 0.0119 | 0.003 | 0.0238 | 4 | 0 | 0.125 | 0.9851 | 0.9872 | 0.003 | 0.0 | 0.0089 |
| No receptor kinases | MMseqs2 1-NN | L-type | 197 | 213 | 0.9695 | 0.9898 | 0.9906 | 0.0203 | 0.0051 | 0.0406 | 4 | 0 | 0.125 | 0.9746 | 0.9765 | 0.0051 | 0.0 | 0.0152 |
| No receptor kinases | MMseqs2 1-NN | G-type | 139 | 177 | 1.0 | 1.0 | 1.0 | 0.0 | 0.0 | 0.0 | 0 | 0 | 1.0 | 1.0 | 1.0 | 0.0 | 0.0 | 0.0 |
| No receptor kinases | HMMER3 | All | 336 | 390 | 0.9464 | 0.9583 | 0.9641 | 0.0119 | -0.003 | 0.0268 | 6 | 2 | 0.2890625 | 0.9494 | 0.9564 | 0.003 | 0.0 | 0.0089 |
| No receptor kinases | HMMER3 | L-type | 197 | 213 | 0.9949 | 1.0 | 1.0 | 0.0051 | 0.0 | 0.0152 | 1 | 0 | 1.0 | 1.0 | 1.0 | 0.0051 | 0.0 | 0.0152 |
| No receptor kinases | HMMER3 | G-type | 139 | 177 | 0.8777 | 0.8993 | 0.9209 | 0.0216 | -0.0144 | 0.0576 | 5 | 2 | 0.453125 | 0.8777 | 0.904 | 0.0 | 0.0 | 0.0 |

**Table S18.** Full-length comparison scored on the three families that meet the adequacy floor under both cluster definitions (legume L-type left out of the scoring; models not retrained).

| **Comparator** | **Macro-F1 (ESM-2 650M)** | **Macro-F1 (comparator)** | **Difference (ESM-2 650M minus comparator)** | **95% CI lower** | **95% CI upper** | **Against zero** | **Against ±0.02 margin** | **Clusters** | **Held-out predictions** |
| --- | --- | --- | --- | --- | --- | --- | --- | --- | --- |
| Composition features | 0.9956 | 0.9763 | 0.0194 | -0.0082 | 0.0891 | Inconclusive | Non-inferior | 31 | 340 |
| Foldseek 3Di | 0.9956 | 1.0 | -0.0044 | -0.0152 | 0.0 | Inconclusive | Equivalent | 31 | 340 |
| HMMER3 (train-only) | 0.9956 | 1.0 | -0.0044 | -0.0152 | 0.0 | Inconclusive | Equivalent | 31 | 340 |
| MMseqs2 1-NN | 0.9956 | 0.999 | -0.0034 | -0.0137 | 0.0062 | Inconclusive | Equivalent | 31 | 340 |
| Iterative MMseqs2 | 0.9956 | 0.999 | -0.0034 | -0.0137 | 0.0062 | Inconclusive | Equivalent | 31 | 340 |
| Pfam reference ceiling | 0.9956 | 0.9971 | -0.0015 | -0.0126 | 0.0263 | Inconclusive | Non-inferior | 31 | 340 |
| ProtT5-XL | 0.9956 | 1.0 | -0.0044 | -0.0152 | 0.0 | Inconclusive | Equivalent | 31 | 340 |
| Ankh-base | 0.9956 | 0.9113 | 0.0843 | 0.0237 | 0.2141 | ESM-2 650M higher | Non-inferior | 31 | 340 |
| ESM-2 35M | 0.9956 | 0.9956 | 0.0001 | -0.0117 | 0.028 | Inconclusive | Non-inferior | 31 | 340 |
| ESM-2 3B | 0.9956 | 0.9956 | 0.0 | 0.0 | 0.0 | Inconclusive | Equivalent | 31 | 340 |
| jackhmmer (train-only) | 0.9956 | 1.0 | -0.0044 | -0.0152 | 0.0 | Inconclusive | Equivalent | 31 | 340 |
